# MANGO: Mapping Multi-cell-type Multi-scale Spatial Relationships in Spatially Resolved Omics

**DOI:** 10.64898/2026.12.03.771101

**Authors:** Zihan Yang, Lulu Shang

## Abstract

Spatially resolved omics technologies enable molecular profiling while preserving the spatial organization of cells within tissues, facilitating the characterization of multicellular tissue architecture. Existing computational methods primarily evaluate pairwise spatial relationships between cell types, yet many biological tissue structures depend on the coordinated spatial organization of multiple cell types. Here we present MANGO (MAppiNG multi-cell-type multi-scale spatial relationships in spatially resolved Omics), a computational framework for detecting higher-order spatial co-localization across multiple spatial scales. In simulations, MANGO produces low false positives under pairwise-only spatial structure and achieves higher power than pairwise approaches for detecting higher-order spatial aggregation. Applied to MIBI-TOF data from triple-negative breast cancer patients, MANGO identifies lymphocyte aggregates composed of B cells, CD4+ T cells, and CD8+ T cells that are not recovered by pairwise testing, detects immune aggregates for which only one of the constituent pairwise interactions is individually significant, and distinguishes subgroups of cancer-associated fibroblasts based on their distinct spatial aggregation patterns. In a three-dimensional Deep-STARmap mouse brain dataset, MANGO recapitulates known neuroanatomical organization and detects neuron-glia co-localization patterns consistent with spatially organized neural microenvironments. In STARmap PLUS data from an Alzheimer’s disease mouse model, MANGO identifies coordinated glial aggregation around amyloid-β plaques and links these spatial microenvironments to differential expression of disease-associated genes. MANGO is available as an open-source R package at https://github.com/ZihanYang030/mango.

## Introduction

Spatially resolved omics technologies have transformed tissue profiling by measuring molecular and cellular phenotypes in their native spatial context^1^. These data make it possible to study not only the abundance and molecular states of individual cell types, but also how distinct cell types are arranged into multicellular neighborhoods, niches, and tissue structures^2,3^. As spatial technologies continue to scale in throughput and resolution, datasets now routinely contain thousands to millions of cells across large tissue sections, creating new opportunities to investigate how multicellular spatial organization contributes to tissue function and disease.

A variety of computational methods have been developed to characterize cell-type spatial relationships in these data. Many evaluate pairwise relationships between cell types, whether one cell type is statistically enriched or depleted within the local neighborhood of another^4–6^. Squidpy implements neighborhood enrichment and co-occurrence analysis across spatial distances^7,8^; cross-type versions of Ripley’s K evaluate pairwise spatial enrichment across varying radii^9,10^; and CRAWDAD extends pairwise enrichment testing across multiple spatial length scales^11^, enabling the detection of relationships that vary with spatial extent. These pairwise approaches provide essential building blocks for understanding tissue architecture and have yielded valuable insights across diverse biological systems, from the layered organization of the mouse cerebellum to the compartmental structure of the human spleen^11^.

However, many biological tissue structures depend on the coordinated spatial organization of three or more cell types, rather than on pairwise associations alone. Tertiary lymphoid structures in the tumor microenvironment, for example, depend on the spatial co-localization of B cells, T cells, and dendritic cells, a multi-cell-type organization that cannot be fully characterized by pairwise associations alone^12,13^. Similarly, in the central nervous system, neurons, astrocytes, and microglia cooperate in synapse refinement and neuroinflammatory responses through spatially coordinated interactions^14–16^. Although pairwise interactions contribute to these systems, their functional organization often depends on the joint proximity of multiple participating cell types within the same local neighborhoods, a pattern we refer to as higher-order spatial co-localization.

While individual studies have examined multi-cell-type neighborhoods through visual inspection or ad hoc procedures, the field currently lacks a general statistical framework for directly testing higher-order spatial co-localization^17–19^. Inferring these relationships from pairwise results alone is insufficient for two reasons. First, a multi-cell-type neighborhood may be present even when a subset of its constituent pairwise associations are significantly enriched, because the full cell-type set may jointly define a functional tissue unit while individual pairwise relationships remain weak or underpowered. Second, significant pairwise enrichments do not guarantee that all participating cell types co-occur in the same local neighborhoods; rather, different cell-type pairs may co-localize in spatially distinct regions of the tissue. These limitations are compounded by spatial scale, as a cell-type combination may appear aggregated at one neighborhood radius but not another.

To address this gap, we present MANGO, a computational framework that extends spatial co-localization analysis from pairwise to higher-order relationships. MANGO directly tests whether a predefined set of three or more cell types jointly co-occurs within local neighborhoods more frequently than expected under a permutation null that preserves the correlation structure among query types. MANGO evaluates these relationships across multiple spatial scales through multi-scale permutation testing and provides cell-level interaction scores to characterize within-cell-type heterogeneity in multicellular interaction patterns.

We evaluate MANGO through simulations and applications to three spatially resolved omics datasets spanning cancer and neural tissues. In simulations, MANGO produces low false positive rates under pairwise-only spatial structure and achieves higher power than pairwise inference for true multi-cell-type aggregation. In a MIBI-TOF dataset from triple-negative breast cancer^20^, MANGO identifies lymphocyte aggregates and immune microenvironments overlooked by pairwise testing. In a three-dimensional Deep-STARmap mouse brain dataset^21^, MANGO recapitulates known neuroanatomical organization. In STARmap PLUS data from an Alzheimer’s disease model^22^, MANGO links plaque-associated glial microenvironments to disease-associated gene expression. Together, these analyses demonstrate that direct higher-order spatial analysis complements pairwise approaches.

## Results

### Overview of MANGO

MANGO is a computational framework for identifying higher-order spatial co-localization among three or more cell types in spatially resolved omics data (Figure 1). Given cell coordinates and cell-type annotations, MANGO defines the local microenvironment of each reference cell using a k-nearest-neighbor neighborhood with Gaussian distance-decay weighting, with the option of using an adaptive bandwidth to account for local variation in cell density. Within each neighborhood, MANGO computes a multivariate local colocation quotient (mLCLQ) that quantifies whether a predefined set of query cell types co-occurs more frequently than expected based on their global abundances. Because the mLCLQ takes a product form across query types, it collapses to zero whenever any single query type is absent from the neighborhood, providing a natural penalty for incomplete co-localization that additive or averaging-based summaries do not offer.

**Figure 1:**
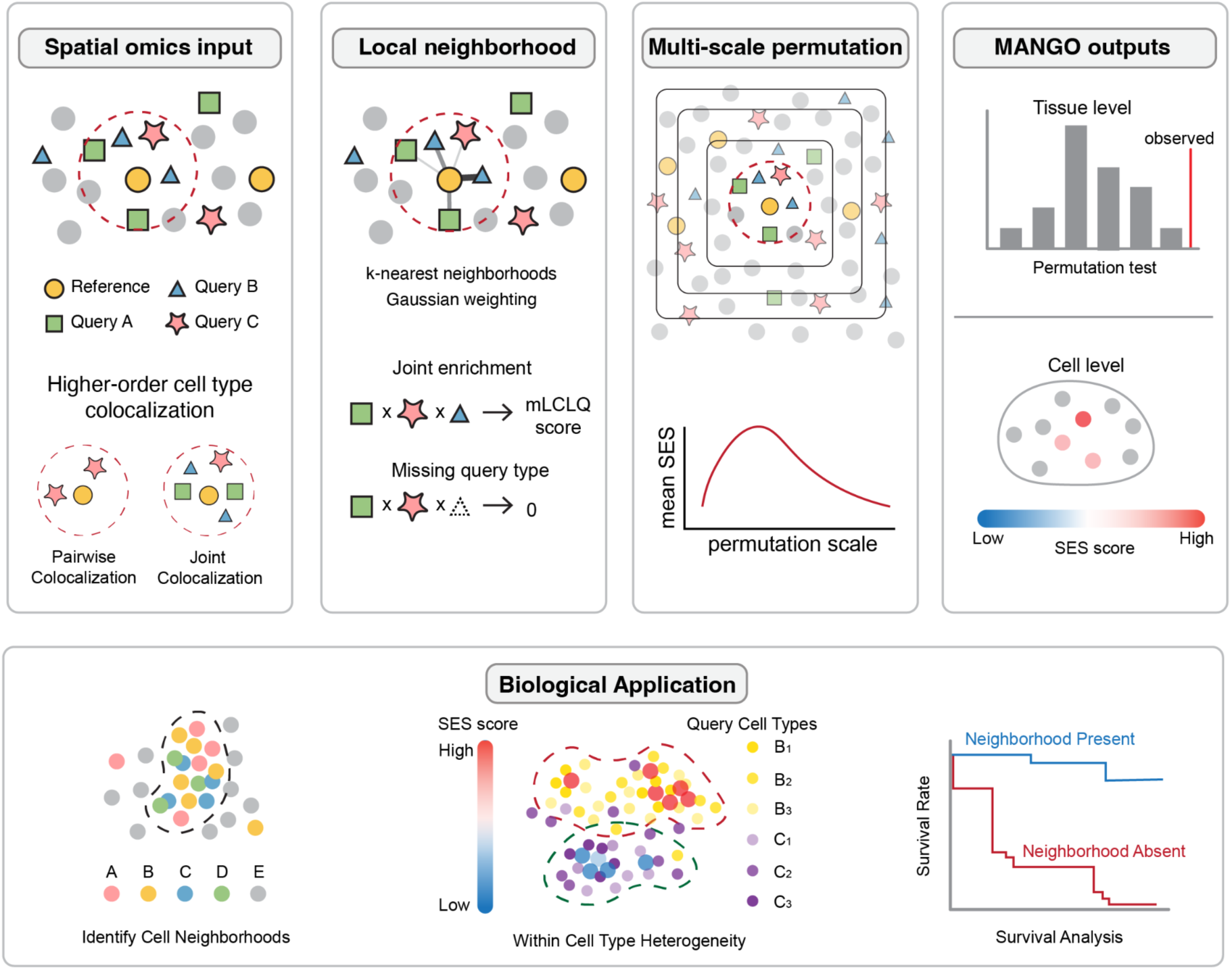
Overview of MANGO. Given cell coordinates and cell-type annotations, MANGO defines k-nearest-neighbor neighborhoods around each reference cell with Gaussian distance-decay weighting. Cell-type labels are permuted within square tiles defined at multiple spatial scales to generate empirical null distributions. A tissue-level permutation p-value tests for higher-order co-localization, and a cell-level standardized enrichment score (SES) characterizes local enrichment strength. Downstream applications include identifying MANGO-positive neighborhoods, partitioning cells for differential expression analysis, characterizing within-cell-type spatial heterogeneity, and stratifying patients for survival analysis.

MANGO reports two quantities (Methods). A tissue-level permutation p-value, obtained by shuffling cell-type labels across the whole tissue, provides the formal test of higher-order co-localization. A cell-level standardized enrichment score (SES), obtained by shuffling labels within regions of increasing size around each reference cell, describes where co-localization occurs and how it depends on spatial extent. We use the p-value for all significance statements and the SES for visualization and downstream analyses. MANGO evaluates these relationships through a joint permutation test that preserves the correlation structure among query types. This joint permutation can detect higher-order co-localization even when individual pairwise enrichments are non-significant and avoids false inference when significant pairwise enrichments occur in spatially disjoint regions.

### Simulation

#### Simulation design

To evaluate whether MANGO can distinguish true higher-order spatial co-localization from pairwise-only spatial structure, we performed simulations with known ground truth (Figure 2). Each replicate contained 5,000 cells across a 2,000 × 2,000 μm tissue section with three query cell types (A, B, and C) and one background type (D). We designed two classes of simulations: null simulations that contain pairwise aggregation but no triple co-localization, and alternative simulations that include true higher-order co-localization at controlled spatial scales (Supplementary Table S1). Background composition was varied across seven levels (D-cell proportion 85–100%; Supplementary Fig. S1). In total, we evaluated 70 null and 203 alternative settings, each with 100 replicates (Methods). Tissue-level significance was determined by the permutation p-value with Bonferroni correction across three tested interactions (A-B-C, A-B, A-C) at α = 0.05.

**Figure 2.**
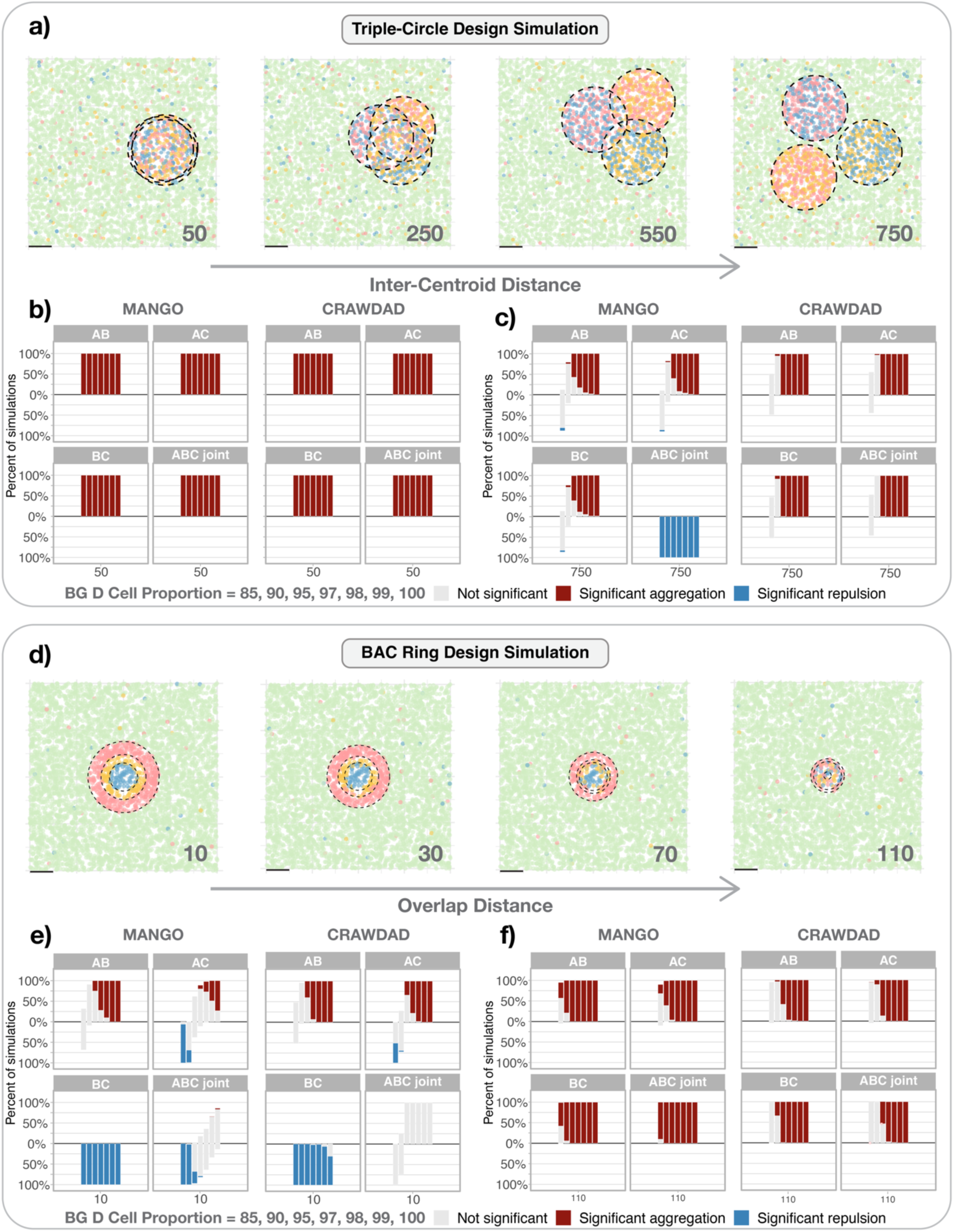
MANGO distinguishes higher-order co-localization from pairwise-only spatial structure in simulations. (a) Spatial visualization of the triple-circle simulation design across four inter-centroid distances (50, 250, 550, 750 μm). Each circle contains a 50:50 mixture of two cell types (A–B, B–C, or A–C). At small distances, circles overlap, and all three cell types co-occur locally; at large distances, circles separate, and only pairwise aggregation remains. (b) Tissue-level significance results at an inter-centroid distance of 50 μm, where triple-cell-type co-localization is present. Each sub-panel shows the proportion of 100 simulation replicates classified as significant aggregation (red), significant repulsion (blue), or not significant (gray) for three constituent pairwise interactions (A–B, A–C, B–C) and the joint triple interaction (ABC joint). Seven bars per sub-panel correspond to background D-cell proportions of 85–100%. Both MANGO and CRAWDAD (conjunction) detect the pairwise and joint triple interaction at this distance. (c) Tissue-level significance results at an inter-centroid distance of 750 μm, where circles are fully separated, and no triple co-localization exists. CRAWDAD infers triple aggregation from individually significant pairwise interactions even though the pairs occupy spatially disjoint regions, producing elevated false positive rates. MANGO correctly returns no significant triple interaction, detecting spatial repulsion instead. (d) Spatial visualization of the concentric ring (BAC) simulation design across four overlap distances (10, 30, 70, 110 μm). A central B-cell core is surrounded by concentric A and C rings. At small overlaps, the rings do not intermix, and no triple co-localization exists; at large overlaps, all three cell types share local neighborhoods. (e) Tissue-level significance results at an overlap distance of 10 μm, where no triple co-localization is present. MANGO produces no false detections. CRAWDAD detects some constituent pairwise interactions but does not infer triple aggregation at this distance. (f) Tissue-level significance results at an overlap distance of 110 μm, where triple co-localization is present. MANGO detects significant triple aggregation across background proportions. CRAWDAD detects constituent pairwise interactions, but its conjunction-based inference of triple aggregation is less consistent across background levels.

We compared MANGO against two pairwise-based inference strategies derived from CRAWDAD: conjunction, which infers triple-cell-type aggregation only when all three constituent pairwise interactions are individually significant; and merged query (CRAWDAD_Q), which combines the two query types into a single group and tests the pairwise enrichment against the reference. The same two strategies were applied to Ripley’s K Cross (Methods). None of these methods was designed to test higher-order co-localization; the comparison evaluates the inference strategies rather than their performance on pairwise tasks. All five methods were benchmarked in the null simulations (Supplementary Figs. S2-S3).

### MANGO distinguishes pairwise-only structure from higher-order co-localization

We first evaluated whether MANGO falsely detects higher-order spatial aggregation when only pairwise structure is present. In the null simulations, nonoverlapping circular domains ensured that every pairwise combination (A–B, A–C, B–C) was represented separately in the tissue, but no local neighborhood contained all three query cell types simultaneously (Fig. 2a). We confirmed this property empirically in every null replicate (Supplementary Fig. S4). Across all 70 null settings and 100 replicates per setting, MANGO produced no false detections (Supplementary Fig. S2-S3). At a background proportion of 95%, CRAWDAD (conjunction) produced false positive rates of 0%–60%, CRAWDAD_Q up to 83%, and both Ripley’s K variants reached 100% (Supplementary Fig. S2-S3). These elevated rates are expected because all three pairwise aggregations are genuinely present; any conjunction-based rule will detect a triple regardless of whether the pairs co-occur locally. MANGO’s result was consistent across background proportions (Supplementary Fig. S2).

### MANGO detects higher-order co-localization when constituent pairwise signals are incomplete

Because CRAWDAD (conjunction) was the only pairwise strategy with an acceptable false positive rate, we focused the power comparison on MANGO versus CRAWDAD across four spatial designs (Fig. 2; Supplementary Table S1), geometric specifications illustrated in Supplementary Fig. S5. Across Designs 1–3 (overlapping circles), MANGO achieved power of 1.0 regardless of the number of existing constituent pairwise aggregations, whereas CRAWDAD’s power ranged from 0.588 (one pair present, Design 1) to 1.0 (all three pairs present at small inter-centroid distances, Design 3) (Supplementary Figs. S6-S30). At large inter-centroid distances (550–750 μm), where the domains are separated and only pairwise structure remained, MANGO produced low false positive rates while CRAWDAD’s false positive rate reached 0.905 (Supplementary Fig. S6). In the concentric ring design (Design 4; Fig. 2d–f), MANGO achieved higher power than CRAWDAD at overlapping distances of 70–110 μm (1.0 versus 0.276; Supplementary Figs. S31-S39). In summary, the power gain of MANGO over pairwise inference was greatest when constituent pairwise signals were absent or weak; CRAWDAD matched MANGO’s power only in settings where its false positive rate was also substantially elevated.

To verify that the descriptive SES aligns with the formal test, we compared the two classification criteria across all simulation replicates. For the concentric ring design (Design 4), they agreed in 100% of alternative replicates and 98.33% of null replicates; for the three-circle design (Design 3), they agreed in 98.25% of alternative replicates and 100% of null replicates. This agreement is observed at the largest permutation scales, where shuffling within a permutation square whose side length approaches the tissue’s side length approximates the global shuffle. It therefore supports the use of the SES to identify co-localization in real data, with statistical significance determined by the tissue-level permutation test. SES-based detection rates are reported (Supplementary Figs. S40-S43) to confirm concordance and to validate the SES as a descriptive score for real data analyses to quantify cell-level localization.

We also examined how SES varies with permutation scale using the concentric-ring design across six scales ranging from 50 to 1,750 μm (Supplementary Figs. S40-S44). While the mean SES remained near zero at scales lower than 500 μm, it increased from 1,000 μm onward, where the permutation region exceeded the spatial extent of the ring structure (800 μm in diameter). Larger permutation regions disrupt spatial organization over broader spatial scales, leading to a general increase in mean SES with permutation scale, as observed across all simulation settings (Supplementary Figs. S40-S44). Therefore, rather than focusing on the peak SES value, we examine the scale at which SES first becomes positive in relation to the size of the underlying spatial structure. The pairwise z-score trends from CRAWDAD for the three constituent pairs (A–B, A–C, B–C) peaked at different overlap distances and therefore did not provide a unified characterization of the scale at which all three cell types jointly co-localized (Supplementary Fig. S45).

### Sensitivity to simulation and analysis parameters

At background proportions of 95% or higher, MANGO maintained high power and near-zero false positive rates; at 85%–90%, power decreased for both MANGO and CRAWDAD as spatial contrast weakened, though MANGO consistently outperformed pairwise inference (Supplementary Figs. S6-S39). Results were also stable for neighborhood sizes of k = 15, 35, and 55 (Supplementary Figs. S7-S24), for Gaussian, Matérn, and exponential distance-decay kernels (Supplementary Fig. S46-S47), and for reference cells near the tissue edge compared with those in the interior (Supplementary Fig. S48). Increasing the number of permutations from 999 to 9,999 produced near-identical SES values (Spearman *ρ* > 0.999 for both the circle and ring designs; Supplementary Fig. S49). Guidance on selecting k and the permutation scales is provided in the Methods.

### MANGO identifies higher-order lymphocyte aggregates in triple-negative breast cancer

To evaluate MANGO on real tissue data, we applied it to a MIBI-TOF spatial proteomics dataset from triple-negative breast cancer (TNBC), containing 277 tissue regions from 142 treatment-naive patients^20^. This dataset provides a biologically grounded test case, as the tumor microenvironment contains well-characterized multicellular immune structures that depend on the coordinated organization of multiple lymphocyte populations.

We first focused on lymphocyte aggregates composed of B, CD4+ T, and CD8+ T cells^23^ (Supplementary Fig. S50). Because TLS-like aggregates typically contain dense B-cell zones, we used B cells as the reference cell type and evaluated joint co-occurrence of CD4+ T cells and CD8+ T cells within B-cell neighborhoods. In tissue region TMA30S1_R2C7, MANGO detected significant higher-order co-localization among B cells, CD4+ T cells, and CD8+ T cells (tissue-level permutation p = 0.002, Bonferroni-corrected threshold p = 0.0167; Fig. 3a-b). MANGO-positive neighborhoods aligned with lymphocyte-rich regions in the spatial tissue map (Fig. 3a), consistent with the known organization of TLS, in which B, CD4+ T, and CD8+ T cells form germinal center-like architectures that promote local anti-tumor immune responses^24^. Pairwise testing did not recover the full structure: MANGO detected a significant pairwise interaction between B and CD8+ T cells, but the interactions between B and CD4+ T cells and between CD4+ T and CD8+ T cells were not significant (Fig. 3b). CRAWDAD identified only the CD4+ T–CD8+ T cell pair (Fig. 3c). These results illustrate incomplete pairwise support that a higher-order spatial structure is present, but not every constituent pair reaches significance on its own.

**Figure 3.**
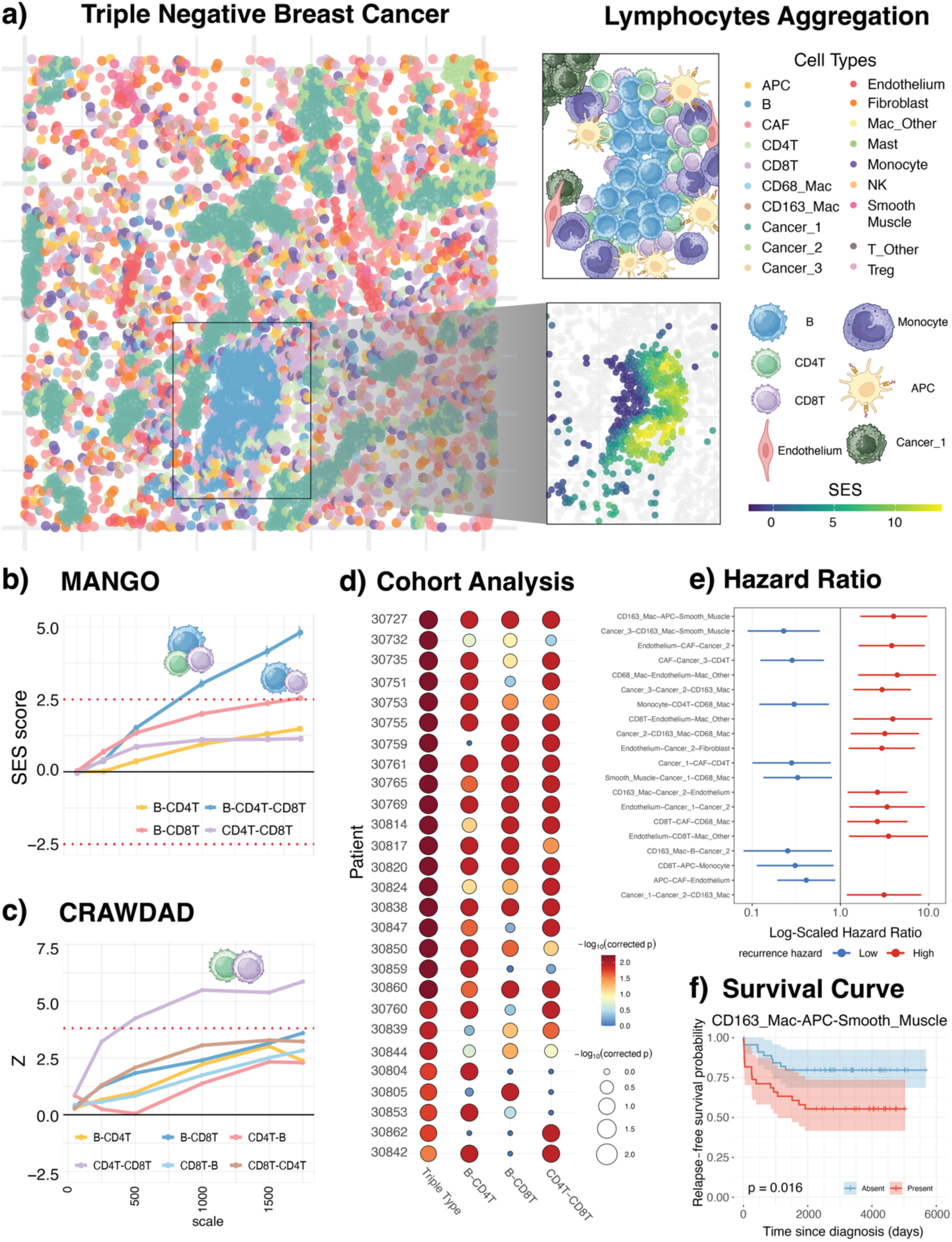
MANGO identifies higher-order lymphocyte aggregates in triple-negative breast cancer. (a) Spatial distribution of annotated cell types in tissue region TMA30S1_R2C7 from the MIBI-TOF TNBC cohort (left). Cell-level SES scores for B:CD4+ T:CD8+ T co-localization are overlaid on the spatial map (right), with higher values (yellow) indicating stronger local enrichment. (b) MANGO SES trendlines across permutation scales for the triple interaction (B:CD4+ T:CD8+ T) and three constituent pairwise interactions, with B cells as the reference cell type in reference-excluding mode (k = 15). MANGO detects significant higher-order co-localization (mean SES = 4.81 at 1,750 μm; tissue-level p = 0.001), while two of three constituent pairwise interactions (B:CD4+ T and CD4+ T:CD8+ T) are non-significant. The dashed line indicates the Bonferroni-corrected significance threshold. (c) CRAWDAD z-score trends for the same tissue region. CRAWDAD identifies the CD4+ T–CD8+ T pairwise interaction but does not recover the full triple-cell-type relationship. (d) Cohort-level analysis across 142 patients. Each row represents one patient; columns represent the triple interaction (B–CD4+ T–CD8+ T) and its three constituent pairwise interactions. Circle color and size both encode the negative log-transformed, Bonferroni-corrected tissue-level p-value, with darker, larger circles indicating more significant interactions. Patients are ordered by the triple-cell-type aggregation p-value. Of 27 evaluable patients with significant triple co-localization, 17 (63%) showed no significant pairwise interaction in at least one constituent. (e) Survival analysis of MANGO-detected higher-order interactions. Log-scaled hazard ratios for 20 biologically motivated triple-cell-type combinations are shown, with patients stratified by presence or absence of significant higher-order interaction. Red: interactions associated with higher recurrence hazard. Blue: interactions associated with lower recurrence hazard. Solid circles: significant after Benjamini-Hochberg correction. Relapse-free survival was used as the endpoint, defined as the time from diagnosis to first metastatic recurrence; Cox models were adjusted for the number of FOVs and the total reference cell count. (f) Kaplan-Meier Survival Curve for Relapse-free Survival. Patients are stratified by the presence of significant CD163_Mac-APC-Smooth_Muscle interactions: a patient is classified as interaction-positive if at least one tissue region has a significant MANGO tissue-level permutation p-value, while other patients are classified as interaction-negative, corresponding to “present” (red) and “absent” (blue), respectively. Shading represents the 95% confidence interval.

Across the full cohort, 67 of 277 tissue regions contained sufficient cells (at least 25 per type) for testing. MANGO detected significant triple-cell-type aggregation in 28 of these regions (41.8%), representing 27 of 63 evaluable patients (42.9%, Fig. 3d). In 17 of the 28 positive tissue regions (60.7%), at least one constituent pairwise interaction was non-significant, indicating that pairwise inference would not recover the higher-order interaction in most positive regions.

Having shown that MANGO detects higher-order aggregation with incomplete pairwise support, we next identified a case in which none of the constituent pairwise interactions was individually significant. MANGO detected higher-order immune aggregates involving antigen-presenting cells (APCs), B cells, and CD4+ T cells^25^ (Fig. 4a–b). This combination is biologically plausible, as CD4+ T cells support germinal center reactions, B cells act as antigen-presenting cells after antigen uptake, and professional APCs further amplify T-cell-mediated immune responses^26^. In tissue region TMA29S1_R4C9, MANGO detected significant co-localization among these three cell types (tissue-level p = 0.002; Fig. 4b). None of the three constituent pairwise interactions were significant according to CRAWDAD (Fig. 4b), while MANGO detected significant pairwise aggregation only between B cells and CD4+ T cells, demonstrating that significant higher-order co-localization can occur even when few constituent pairwise interactions reach significance. Across the full cohort, of the 15 tissue regions with significant B cell:APC:CD4+ T cell co-localization, 5 (33.3%) had at least one non-significant pairwise interaction; conversely, 3 tissue regions had all pairwise interactions significant but lacked significant higher-order co-localization, consistent with spatially disjoint pairs. These results indicate that higher-order and pairwise spatial relationships provide complementary information.

**Figure 4.**
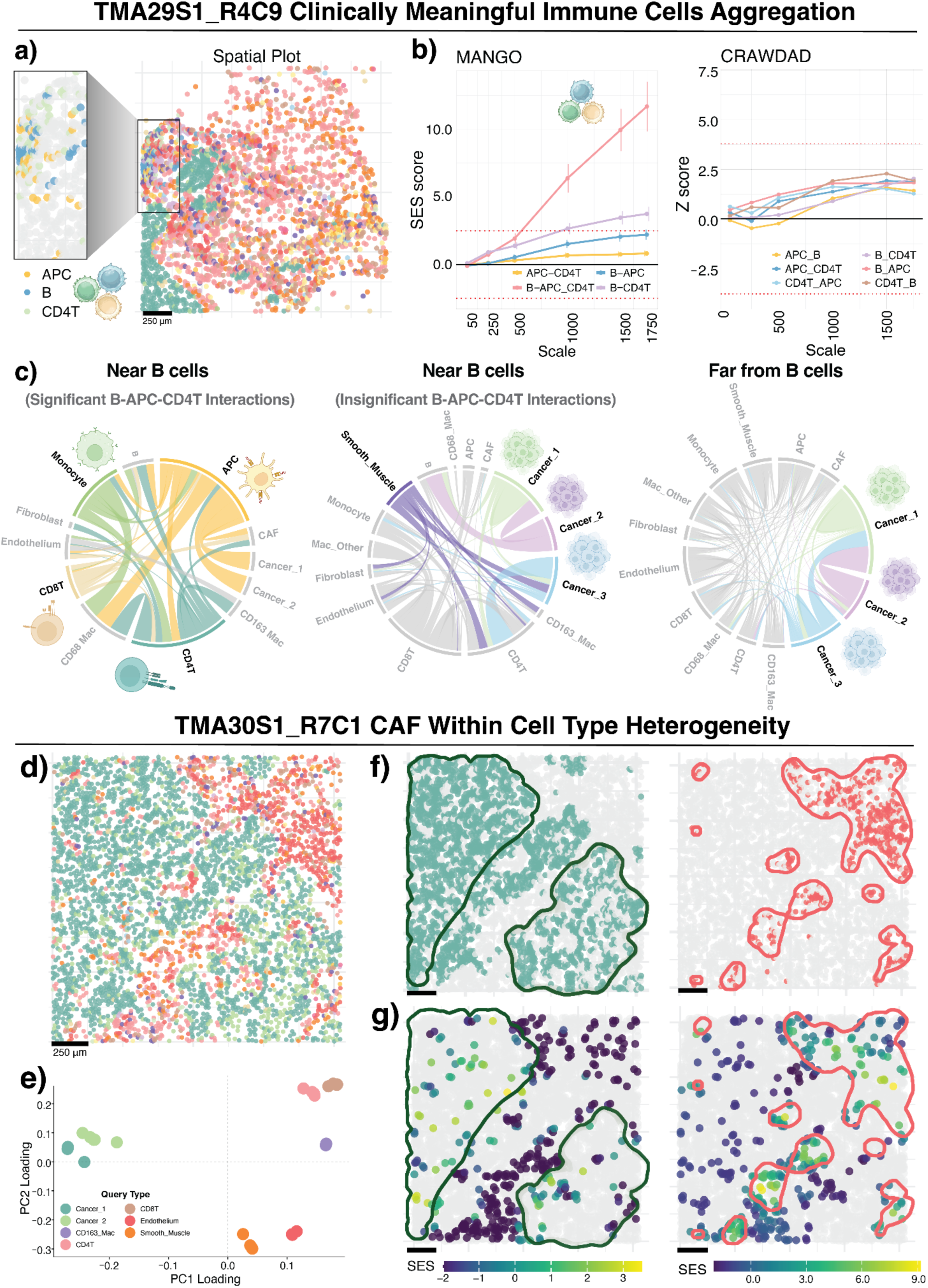
MANGO detects higher-order co-localization with no significant constituent pairwise interactions and within-cell-type spatial heterogeneity. (a) Spatial distribution of cell types in TNBC tissue region TMA29S1_R4C9 (MIBI-TOF). APCs, B cells, and CD4+ T cells are highlighted. (b) MANGO SES trendline (left) and CRAWDAD z-score trendline (right) for the APC–B–CD4+ T cell combination. MANGO detects significant higher-order co-localization (mean SES = 11.69 at permutation scale 1,750 μm with k = 30; tissue-level p = 0.001) while none of the three constituent pairwise interactions reach significance by either MANGO or CRAWDAD. (c) Chord diagrams comparing pairwise interaction patterns inside MANGO-positive B-cell neighborhoods (SES > 1.96; left), MANGO-negative B-cell neighborhoods (middle), and outside all B-cell neighborhoods (right). Connection color denotes the reference cell type; connection width reflects the proportion of reference cells exhibiting that interaction. MANGO-positive neighborhoods show increased immune-cell interactions relative to MANGO-negative neighborhoods (chi-squared test p = 0.0067). (d) Spatial distribution of cell types in TNBC tissue region TMA30S1_R7C1. (e) Principal component analysis of CAF cell-level interaction profiles. Each point represents one CAF cell; axes are the first two principal components of the cell-by-cell-type SES matrix. Interaction scores toward cancer cell populations (Cancer 1, Cancer 2, Cancer 3) cluster together and separate from scores toward immune and stromal cell types along PC1. (f) Spatial distributions of Cancer 1 cells (left) and endothelial cells (right) in TMA30S1_R7C1. (g) Spatial distributions of cell-level SES scores for the CAF–Cancer 1 interaction (left) and the CAF–Endothelial interaction (right). Regions of high Cancer 1 enrichment correspond to regions of low endothelial enrichment, illustrating within-cell-type spatial heterogeneity among CAFs.

To further characterize the local immune context of MANGO-positive neighborhoods, we compared pairwise interaction patterns inside MANGO-positive and MANGO-negative B-cell neighborhoods using chord diagrams (Fig. 4c). MANGO-positive neighborhoods showed increased interactions involving monocytes, APCs, macrophages, T cells, and B cells, whereas MANGO-negative B-cell neighborhoods showed a higher proportion of interactions involving smooth muscle cells and cancer cells (Fig. 4c). The proportion of immune-cell interactions was higher in MANGO-positive neighborhoods than in MANGO-negative neighborhoods (32.5% vs. 16.4%; chi-squared test p = 0.0067). These patterns indicate that the higher-order lymphocyte aggregates detected by MANGO correspond to organized immune-rich microenvironments rather than random spatial co-occurrences.

To explore whether MANGO-detected higher-order interactions associate with clinical outcomes, we tested 20 biologically motivated triple-cell-type combinations (Supplementary Table S2) for association with recurrence-free survival (Methods). Several combinations implicated biological processes relevant to disease progression: Endothelium:CAF:Cancer_2 (log-rank p = 0.0013), Cancer_3:Cancer_2:CD163_Mac (p = 0.013), and CD163_Mac:APC:Smooth_Muscle (p = 0.016) were each associated with lower recurrence-free survival probability^27,28^ (Fig. 3e, 3f; Supplementary Fig. S51). These associations should be validated in larger cohorts but suggest that MANGO-detected spatial structures capture clinically relevant multicellular organization.

In summary, MANGO identifies multicellular immune structures in the TNBC tumor microenvironment that pairwise analysis does not recover, corresponding to organized, immune-rich spatial neighborhoods with potential clinical relevance.

### MANGO cell-level scores reveal interaction-defined fibroblast subpopulations

Beyond detecting tissue-level higher-order aggregation, MANGO produces cell-level interaction scores that enable a complementary analysis: the decomposition of spatial heterogeneity within a single annotated cell type. We applied this capability to cancer-associated fibroblasts (CAFs) in the same TNBC dataset, as CAFs are known to comprise multiple subtypes with distinct spatial and functional properties^29–31^. For each fibroblast, we computed MANGO cell-level SES values relative to each other cell type. In tissue region TMA30S1_R7C1, MANGO identified distinct spatial interaction patterns among individual CAFs (Fig. 4d–g). Some CAFs preferentially co-localized with Cancer 1 cells, while others co-localized with endothelial cells, and regions of cancer-cell enrichment overlapped with regions of endothelial-cell enrichment in a complementary pattern (Fig. 4f-g). Principal component analysis of the interaction profiles showed that scores toward the three cancer cell populations clustered together, whereas scores toward immune and stromal cell types occupied a distinct region, with the separation driven primarily by the first principal component (Fig. 4e)

To evaluate whether these interaction-defined CAF subgroups correspond to known fibroblast subtypes, we compared protein expression profiles between CAFs with significant positive interaction scores for Cancer 1 cells and those with significant positive interaction scores for endothelial cells. Cancer-proximal CAFs showed higher expression of GLUT1 (Wilcoxon rank-sum test adjusted p = 0.006), a glucose transporter that promotes glycolysis and tumor cell proliferation, consistent with glycolytic CAF phenotypes^32–34^ (Supplementary Figure S52). This interaction heterogeneity is consistent with prior observations that breast cancer-associated fibroblasts include subtypes that localize near cancer cells and others that associate with vascular compartments and illustrates how MANGO’s cell-level scores can decompose within-cell-type spatial variation that is not captured by methods operating only at the tissue level.

### MANGO recapitulates neuroanatomical organization in three-dimensional mouse brain data

To test whether MANGO generalizes beyond two-dimensional spatial proteomics, we applied it to a three-dimensional mouse brain dataset generated by Deep-STARmap^21^ (Figure 5a). This dataset introduces a new data modality (3D spatial transcriptomics), a substantially larger tissue volume (198,675 cells), and a well-characterized neuroanatomical organization that provides biological ground truth for validating detected spatial patterns.

**Figure 5.**
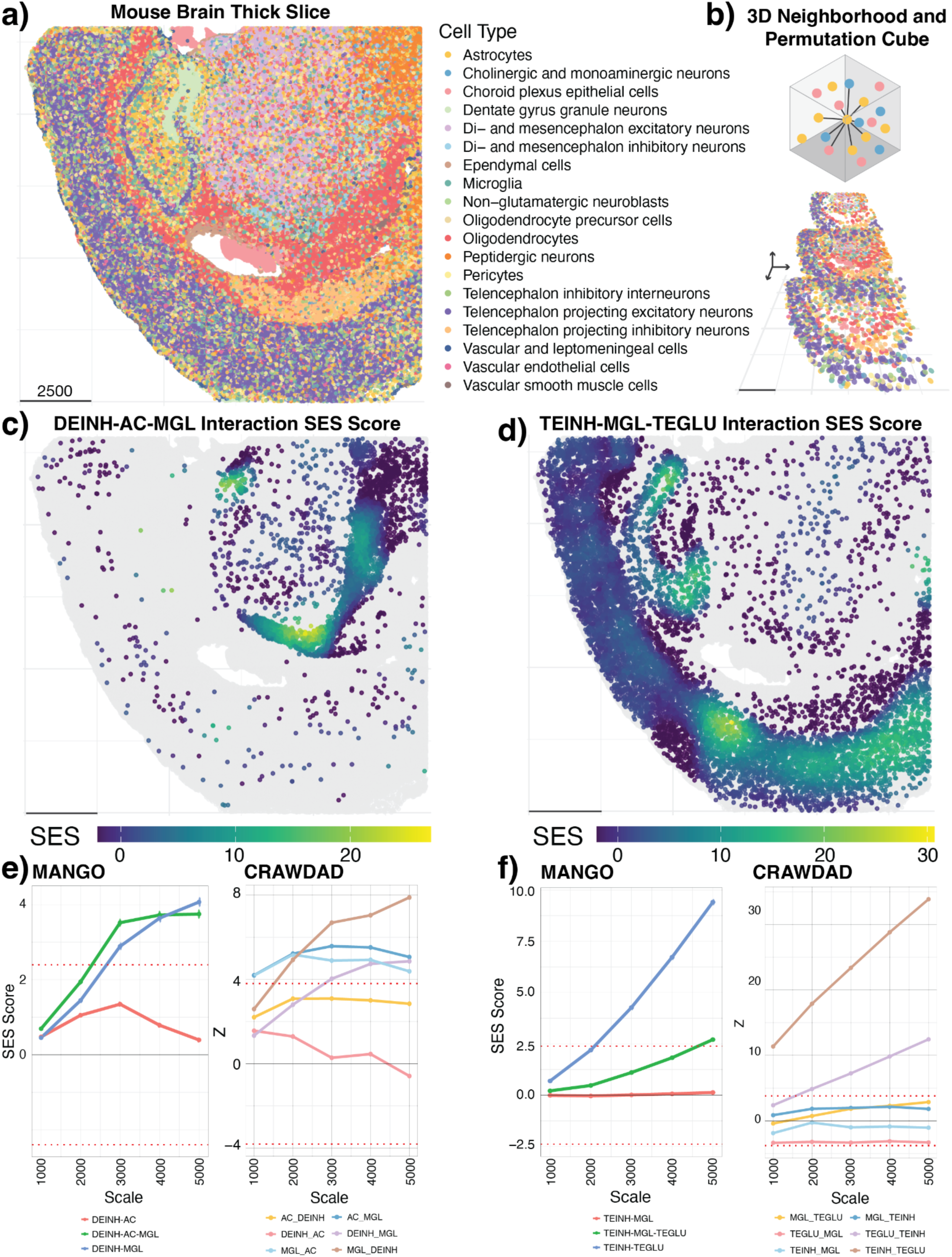
MANGO recapitulates neuroanatomical organization in three-dimensional mouse brain data. (a) Spatial distribution of cell types in a thick mouse brain section profiled by Deep-STARmap (198,675 cells). Points are colored by cell-type annotation. (b) Schematic of MANGO’s three-dimensional neighborhood construction. Permutation cubes and k-nearest-neighbor neighborhoods are defined using all three spatial coordinates around each reference cell. (c) Cell-level SES scores for the triple interaction among di- and mesencephalon inhibitory neurons (DEINH), astrocytes (AC), and microglia (MGL), with all z-layers projected onto the x–y plane. MANGO-positive cells are concentrated in midbrain and diencephalic regions. (d) Cell-level SES scores for the triple interaction among telencephalon inhibitory interneurons (TEINH), telencephalon projecting excitatory neurons (TEGLU), and microglia (MGL), with all z-layers projected onto the x–y plane. MANGO-positive cells are concentrated in cortical and hippocampal regions. (e) MANGO SES trend (left) and CRAWDAD z-score trend (right) across permutation scales for the DEINH–AC–MGL interaction. MANGO detects significant triple co-localization (mean SES = 3.74 at scale 5,000; tissue-level p = 0.002), while the constituent pairwise interaction between DEINH and AC is not significant by either MANGO (SES = 0.39) or CRAWDAD. (f) MANGO SES trend (left) and CRAWDAD z-score trend (right) across permutation scales for the TEINH–TEGLU–MGL interaction. MANGO detects significant triple co-localization (mean SES = 2.70 at permutation scale 5,000 μm with k = 3,000; tissue-level p = 0.002), while the constituent pairwise interaction between TEINH and MGL is not significant. CRAWDAD detects the TEINH–TEGLU pair but not the remaining constituent interactions at any permutation scale.

We first examined self-aggregation patterns. Choroid plexus epithelial cells and dentate gyrus granule neurons consistently showed high standardized enrichment scores, corresponding to the ventricular system and the granule cell layer of the dentate gyrus, respectively (Supplementary Fig. S53-S54). These results confirm that MANGO captures spatially organized anatomical structure in three-dimensional tissue data.

We next applied MANGO to identify higher-order spatial aggregation among neuronal and glial cell types. MANGO detected co-localization among astrocytes, di- and mesencephalon inhibitory neurons, and microglia (tissue-level p = 0.002; Fig. 5c, 5e). MANGO-positive neighborhoods were spatially concentrated in the midbrain and diencephalic regions (Fig. 5c), consistent with reported functional interactions among these cell types: astrocytes release the cytokine IL-33, which recruits microglia to facilitate synapse pruning^35^, and the presence of inhibitory neurons has been associated with astrocyte morphogenesis^36^. The constituent pairwise interaction between di- and mesencephalon inhibitory neurons and astrocytes was not significant by either MANGO (SES = 0.38) or CRAWDAD (Fig. 5e), indicating that the higher-order relationship is not recoverable by pairwise testing.

MANGO also identified co-localization among telencephalon inhibitory interneurons, telencephalon projecting excitatory neurons, and microglia (tissue-level p = 0.002; Fig. 5d, 5f). MANGO-positive neighborhoods were concentrated in cortical and hippocampal regions (Fig. 5d), where microglia regulate neurogenesis and synaptic pruning^14,37,38^. The pairwise interaction between telencephalon inhibitory interneurons and microglia was not significant. CRAWDAD detected the pairwise aggregation between telencephalon inhibitory interneurons and telencephalon projecting excitatory neurons but not the remaining constituent pairwise interactions at any permutation scale (Fig. 5f). These findings demonstrate that MANGO generalizes to three-dimensional spatial transcriptomics and can identify spatially localized neuron–glia neighborhoods that are not apparent from pairwise analysis.

### MANGO links plaque-associated glial neighborhoods to disease gene expression in Alzheimer’s disease

Finally, we applied MANGO to a STARmap PLUS dataset^22^ from the hippocampus and surrounding cortex of a 13-month-old TauPS2APP Alzheimer’s disease mouse model, which contains 2,766 genes measured across approximately 10,000 cells together with the positions of 136 amyloid-β plaques (Fig. 6a). Using plaques as reference positions, MANGO detected significant higher-order co-localization among plaques, astrocytes, microglia, and oligodendrocytes (tissue-level p = 0.002; Fig. 6b). This plaque-associated glial neighborhood is consistent with known Alzheimer’s disease pathology: microglia are recruited to amyloid-β aggregates and mediate phagocytic and neuroinflammatory responses, astrocytes accumulate around plaques and contribute to inflammatory signaling, and oligodendrocytes have been implicated in amyloid-β production and plaque-associated processes^39,40^. While MANGO detected significant pairwise aggregation between plaques and microglia (tissue-level p = 0.002), the aggregation between plaques and astrocytes was not significant (tissue-level p = 0.834). CRAWDAD, at a neighborhood distance of 50 μm, similarly did not identify the full set of constituent pairwise interactions (Fig. 6c). By directly testing the four-component spatial relationship, MANGO identified a coordinated plaque-associated glial microenvironment that pairwise testing failed to recover.

**Figure 6.**
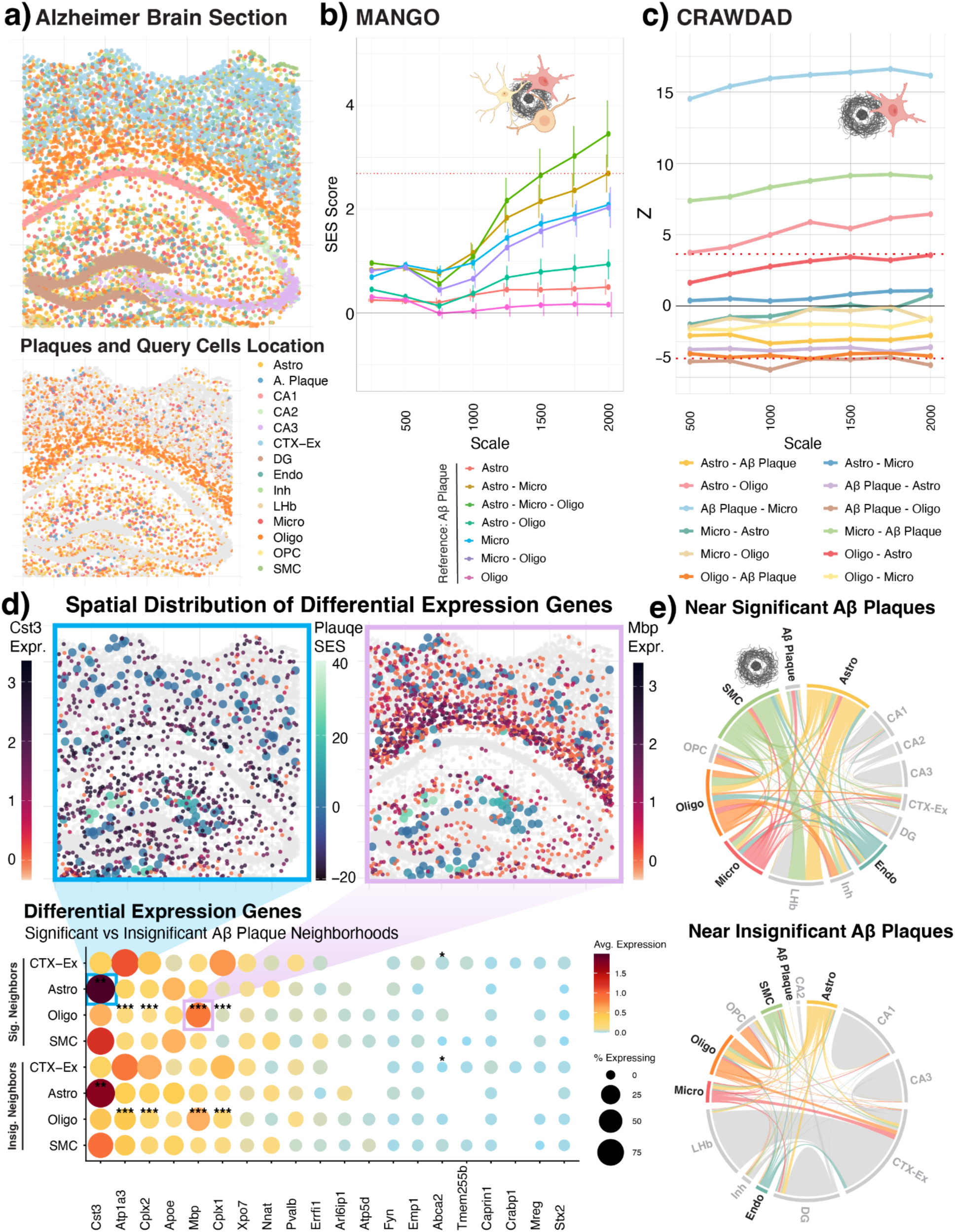
MANGO links plaque-associated glial neighborhoods to disease gene expression in Alzheimer’s disease. (a) Spatial distribution of cell types and amyloid-β (Aβ) plaques in the hippocampus and surrounding cortex of a 13-month-old TauPS2APP Alzheimer’s disease mouse model, profiled by STARmap PLUS (136 Aβ plaques). (b) MANGO SES trend across permutation scales for the quadruple aggregation among Aβ plaques (reference), astrocytes, microglia, and oligodendrocytes. MANGO detects significant higher-order co-localization (mean SES = 3.46 at scale 2,000 μm, k = 100; tissue-level p = 0.001). Among constituent pairwise interactions, plaque–microglia aggregation is significant (tissue-level p = 0.001), while plaque–astrocyte aggregation is not (tissue-level p = 0.417), indicating that the full quadruple relationship is not recoverable from pairwise testing alone. (c) CRAWDAD z-score results at a neighborhood distance of 50 μm. CRAWDAD detects the plaque–microglia pairwise interaction but does not recover the full set of constituent pairwise interactions needed to infer quadruple co-localization. (d) Differential expression between MANGO-positive and MANGO-negative plaque neighborhoods. Top: spatial expression of Cst3 in astrocytes (left) and Mbp in oligodendrocytes (right), both significantly upregulated in MANGO-positive compared with MANGO-negative plaque neighborhoods (Wilcoxon rank-sum test, p < 0.01 and p < 0.001, respectively). Bottom: additional differentially expressed genes across cell types within plaque neighborhoods. (e) Chord diagrams comparing pairwise interaction patterns inside MANGO-positive (top) and MANGO-negative (bottom) plaque neighborhoods. Connection color denotes the reference cell type; connection width reflects the proportion of reference cells exhibiting that pairwise interaction. MANGO-positive neighborhoods show increased co-localization between plaques and endothelial cells and between plaques and smooth muscle cells.

To test whether MANGO’s interaction classification carries information beyond simple proximity to plaques, we first compared gene expression between MANGO-positive and MANGO-negative plaque neighborhoods, cells at similar distances from plaques but classified differently by MANGO’s higher-order test. *Cst3* was significantly upregulated in astrocytes within MANGO-positive neighborhoods compared with MANGO-negative neighborhoods (p < 0.01; Fig. 6d). *Cst3* encodes Cystatin C, a cysteine protease inhibitor widely associated with Alzheimer’s disease progression that co-localizes with amyloid-β plaques and may influence plaque oligomerization and fibril formation^41^. *Mbp* was significantly upregulated in oligodendrocytes within MANGO-positive compared with MANGO-negative plaque neighborhoods (p < 0.001; Fig. 6d), consistent with previous findings that amyloid-β peptides induce local translation of *Mbp* isoforms^42^. Although a previous study identified *Cst3* and *Mbp* as cell-type-specific spatially variable genes in this same dataset^43^, MANGO reveals the multicellular spatial context, specifically, coordinated glial aggregation around plaques, in which their differential expression occurs.

We next confirmed proximity-dependent expression changes by comparing cells within MANGO-positive plaque neighborhoods to cells outside plaque neighborhoods. *Cst7* was significantly upregulated in microglia within MANGO-positive neighborhoods (p < 0.001, Fig. 6d). During neuroinflammation, *Cst7* is upregulated in disease-associated microglia^44^. Its encoded protein, cystatin F, inhibits cysteine proteases that degrade protein debris in the central nervous system, and its upregulation may therefore downregulate the clearance of amyloid-β plaques^45^. *Gfap* was upregulated in astrocytes within MANGO-positive plaque neighborhoods (p < 0.001, Fig. 6d), consistent with previous findings that contact between astrocytes and amyloid-β plaques induces *Gfap* upregulation^46^.

We further compared pairwise interaction patterns inside plaque neighborhoods with and without significant higher-order aggregation using chord diagrams (Fig. 6e). Of the 136 amyloid-β plaques, 42 had significant co-localization with astrocytes, microglia, and oligodendrocytes^47,48^. MANGO-positive plaque neighborhoods showed increased co-localization between plaques and endothelial cells compared with MANGO-negative neighborhoods (21.7% vs. 3.9%; chi-squared test p = 4.24e-4), as well as between plaques and smooth muscle cells (14.3% vs. 0.0%; p = 9.8e-4). This pattern may reflect differences in plaque-associated microenvironments, including possible vascular amyloid pathology, although interpretation requires caution, as the analysis relies on spatial association rather than direct pathological annotation.

Together, these results demonstrate that MANGO connects higher-order spatial microenvironments to transcriptomic variation, linking the spatial organization of cell types around pathological features to disease-associated gene expression changes that neither spatial interaction analysis nor differential expression analysis alone would identify.

## Discussion

We presented MANGO, a computational framework for detecting higher-order spatial co-localization among three or more cell types in spatially resolved omics data. MANGO addresses a gap in the current analytical toolkit: the inability to directly test whether multiple cell types jointly co-localize within shared local neighborhoods. Through simulations and applications to spatial proteomics and transcriptomics data in both two and three dimensions, we demonstrated that MANGO provides calibrated false positive rate control under pairwise-only spatial structure, achieves higher detection power than pairwise inference, and identifies biologically meaningful multicellular structures not recoverable from pairwise analysis alone.

MANGO is complementary to existing pairwise spatial analysis methods. Pairwise methods such as CRAWDAD and Ripley’s K Cross remain essential for characterizing the building blocks of tissue architecture: which cell types are enriched or depleted in each other’s neighborhoods, and at what spatial scales. MANGO builds on these foundations by asking a different question: whether three or more cell types jointly co-localize in the same local neighborhoods, and uses a permutation framework that preserves the correlation structure among query types under the null hypothesis. In practice, we recommend first applying pairwise methods to characterize the spatial landscape, then using MANGO to test higher-order relationships of biological interest, including combinations where pairwise signals are individually modest. As our analyses demonstrate, the two approaches provide non-redundant information: in the TNBC cohort, more than half of tissue regions with significant higher-order aggregation lacked at least one significant constituent pairwise interaction, and conversely, some tissue regions with all pairwise interactions significant did not exhibit significant higher-order co-localization.

There are several considerations for the application of MANGO. First, MANGO’s results depend on the quality of input cell-type annotations. Misannotated cells could alter the composition of local neighborhoods and affect the detection of higher-order co-localization. We recommend evaluating cell-type annotations for robustness prior to MANGO analysis, or testing identified interactions under alternative annotation schemes. Second, while MANGO infers spatial co-localization from spatial proximity, molecular information, such as ligand-receptor expression profiles, should also be taken into account when studying cell-cell interactions in spatially resolved omics data.^49^ Third, the number of possible cell-type combinations grows combinatorially with the number of cell types, and testing all possible triplets becomes computationally expensive for datasets with many cell types. We recommend focusing on combinations motivated by biological hypotheses or pairwise screening results, with appropriate multiple testing correction for the number of combinations evaluated.

Beyond the applications demonstrated here, we anticipate several extensions of the MANGO framework. Integration with ligand-receptor interaction databases could enable testing of whether higher-order spatial neighborhoods are enriched for specific signaling pathways, connecting spatial structure to intercellular communication^50^. Extension to continuous cell-state covariates, rather than discrete cell-type labels, could capture graded spatial relationships that categorical annotations miss. As atlas-level efforts continue to generate spatially resolved datasets across conditions, time points, and individuals, MANGO’s tissue-level significance testing and cell-level interaction scores provide a quantitative basis for comparing higher-order spatial organization across samples, complementing existing tools for cross-sample comparison of pairwise relationships. We anticipate that such higher-order spatial analysis will contribute to a more complete characterization of the relationship between multicellular tissue architecture and tissue function and disease.

## Methods

### Notation and neighborhood construction

We consider a tissue section containing *N* cells with known *d*-dimensional spatial coordinates (*d* = 2 or 3) and cell-type annotations. We denote *A* as the reference cell type with *N_A_* cells, and *B*_1_, *B*_2_, …, *B_C_* as the *C* query cell types whose joint co-occurrence around cells of type *A* we wish to evaluate. For each reference cell *i*, where *i* ∈ {1,2, …, *N_A_*}, we define a local neighborhood N*_i_* consisting of its *k*-nearest neighbors in Euclidean space. Each neighbor *j* ∈ N*_i_* receives a distance-decay weight:

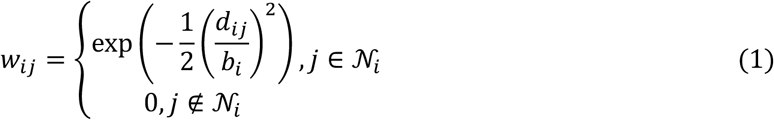

where *d_i_*_j_ is the Euclidean distance from cell *i* to cell *j*, and *b_i_* is the distance from cell *i* to its *k*-th nearest neighbor. The Gaussian kernel provides smooth, monotonically decreasing weights that taper continuously rather than dropping abruptly at a fixed distance cutoff. Neighborhoods could alternatively be defined using the adaptive bandwidth *b_i_*, which accounts for local variation in cell density: in densely packed regions, the effective neighborhood radius is smaller, while in sparse regions it is larger, so that each reference cell draws information from a comparable number of neighbors regardless of local density. Weights are computed once from the original spatial coordinates and held fixed during permutation testing, so that the null distribution reflects shuffled cell-type labels under the same spatial geometry.

Regarding the inclusion of reference cells, MANGO provides two neighborhood construction modes. In the reference-including mode, cells of the reference type may appear as neighbors of other reference cells. This mode is appropriate when cell types are spatially intermixed, and the analysis aims to detect both self-aggregation and co-localization. In the reference-excluding mode, reference cells are excluded from the neighbor set, so that the *k*-nearest neighbors are drawn only from non-reference cells. This mode is appropriate when the reference type forms dense self-aggregating clusters (e.g., B-cell zones in lymphoid tissue) and the analysis focuses on the composition of the surrounding microenvironment rather than self-aggregation. We recommend the excluding mode when the reference cell type shows strong self-aggregation, defined operationally as cases in which more than 50% of a reference cell’s k-nearest neighbors belong to the reference type under the including mode.

When reference objects are not cells (e.g., amyloid-β plaques), we treat their spatial centroids as reference positions and construct *k*-nearest-neighbor neighborhoods from the surrounding cells; because only cells carry cell-type labels that contribute to the mLCLQ, the reference-including/excluding distinction does not apply, and the neighbor search is performed over cells only.

### Multivariate local colocation quotient

To capture whether all query types are jointly present in a reference cell’s neighborhood, we define a statistic that takes a product form across query types, so that the absence of any single query type collapses the score to zero. At each reference cell *i* of cell type *A*, we compute the multivariate local colocation quotient (mLCLQ) to quantify the joint enrichment of in total *C* query cell types (*B*_1_, *B*_2_, …, *B_C_*) in the local neighborhood relative to their global abundance:

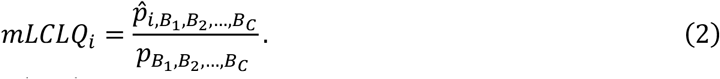

The numerator is the observed local joint abundance:

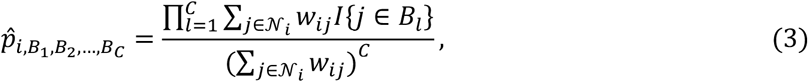

where *I*{*j* ∈ *B_l_*} is the indicator that neighbor *j* belongs to query cell type *B_l_*. The denominator is the global baseline probability:

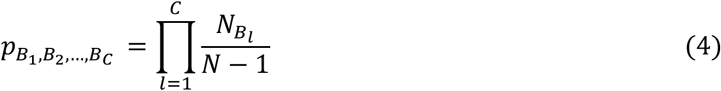

which represents the expected probability of observing one cell of each query type at a randomly selected tissue location, assuming independent spatial mixing. This global baseline serves as a reference level for computing the enrichment ratio; it does not imply that cell types are, in fact, independently distributed. Statistical inference about whether the observed mLCLQ values are significantly elevated is provided by the permutation test (described below), which generates a null distribution by shuffling cell-type labels under the observed spatial geometry, and thereby accounts for any global correlations among cell-type abundances.

When *C* = 1, the mLCLQ reduces to the standard pairwise local colocation quotient. When *C* ≥ 2, the product form in the numerator ensures that the statistic is sensitive to the joint presence of all query types: if any single query type is absent from the neighborhood, the corresponding factor equals zero, and the entire mLCLQ collapses to zero. This property provides a natural penalty for incomplete co-localization that additive or averaging-based summaries do not offer. A cell-type combination is not tested if any constituent cell type has fewer than 25 cells in the analyzed tissue section. If any *N_Bl_* = 0, the global baseline is zero, and the mLCLQ is undefined.

The tissue-level multivariate colocation quotient is the arithmetic mean of the cell-level values:

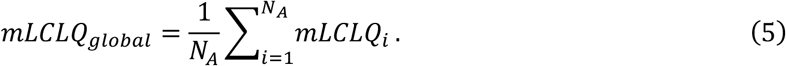

The mLCLQ at reference cell *i* can be decomposed as the product of pairwise local colocation quotients: 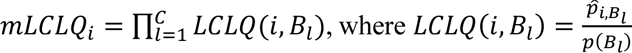 is the standard pairwise local colocation quotient for query type *B_l_*. When pairwise methods test each pair independently, they generate separate null distributions for each pair. MANGO generates a single null distribution for the joint statistic by simultaneously shuffling all non-reference cell-type labels, preserving the correlation structure among query types under the null. This joint permutation can detect higher-order co-localization even when individual pairwise enrichments are non-significant, because the product of several modestly elevated pairwise ratios can produce a joint statistic that falls in the tail of the joint null distribution. Conversely, it avoids false inference when significant pairwise enrichments occur in spatially disjoint regions, because the mLCLQ at any given reference cell reflects only that cell’s local neighborhood; if any query type is locally absent, the product is zero regardless of enrichment elsewhere.

### Tissue-level permutation test

Formal significance of each cell-type combination is assessed by a tissue-level permutation test of the null hypothesis that cell-type labels are exchangeable across the tissue section, conditional on the spatial positions of all cells. While keeping cell coordinates and scoring neighborhoods fixed, cell-type labels are permuted across the entire tissue section, and mLCLQ scores are calculated after each permutation. The tissue-level test statistic is defined as the mean of log-transformed mLCLQ values across all reference cells:

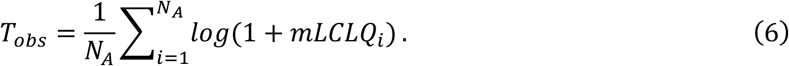

Because cell-level mLCLQ values are heavily right-skewed, the log transformation reduces the influence of outliers on the tissue-level statistic, ensuring that a small number of extreme reference cells do not dominate the aggregate. This design choice reflects the different purposes of the tissue-level and cell-level summaries: the tissue-level test aggregates evidence across many reference cells and therefore benefits from dampening extreme values, whereas the cell-level standardized enrichment score (Eq. 10, defined below) characterizes local enrichment strength at individual reference cells and therefore operates on the untransformed scale to preserve sensitivity to strong local signals.

Analogous to the neighborhood construction modes described above, two permutation strategies are available, governing which cell-type labels are shuffled rather than which cells are included as neighbors: keeping the labels for reference cells unchanged while shuffling cell-type labels for non-reference cells, or permuting all cell labels across the tissue section. For tissue sections with strong self-aggregating cellular clusters, the first strategy, keeping reference cell labels unchanged, is recommended to identify non-self-interactions.

Because all reference cells are evaluated under the same shuffled configuration in each permutation replicate, the spatial dependence among cell-level mLCLQ values is preserved in both the observed and null distributions. We compare *T_obs_* to the empirical null distribution 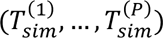 obtained from the global-shuffle procedure. The tissue-level permutation *p*-values are:

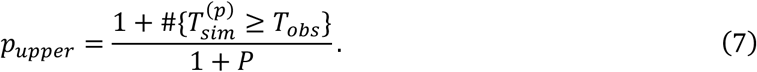

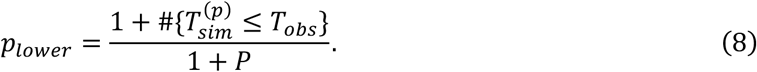

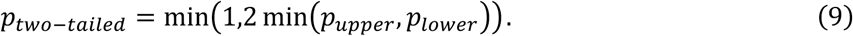

We use a two-tailed test to remain agnostic about the direction of the spatial relationship, enabling detection of both co-localization (upper tail) and spatial avoidance (lower tail). The present analyses focus on co-localization, but the two-tailed framework preserves generality for applications where spatial avoidance is of interest. The resulting tissue-level *p*-value is exact under the null because the test statistic is a single scalar, and its null distribution is generated using the same permutation scheme that produces any spatial dependence among cell-level values.

In cases where multiple interactions are tested, we apply Bonferroni correction across the cell-type combinations tested, declaring tissue-level significance for each interaction *i* if *p_tissue_*(*i*) < *α*/*M* (default *α* = 0.05). Following established multi-scale spatial analysis methods that correct across cell-type combinations but not across spatial scales (e.g., CRAWDAD); the tissue-level permutation p-value is computed from a single global shuffle without scale selection and is therefore unaffected by the number of scales at which the SES is evaluated. The minimum achievable *p*-value is 1/(*P*+1). Users should verify that this is less than or equal to the Bonferroni-corrected threshold *α*/*M*; if not, increase *P* if necessary. Users seeking formal correction across both combinations and scales may apply the max-statistic permutation approach available in the MANGO package, which accounts for the positive correlation structure among adjacent scales. When classifying tissue regions as positive or negative for cross-patient comparisons, we use this tissue-level permutation p-value.

### Scale-specific permutation and cell-level standardized enrichment score

The tissue-level test establishes whether a cell-type combination co-localizes, but not where in the tissue or over what spatial extent. To describe this, MANGO computes a cell-level standardized enrichment score (SES) that compares each reference cell’s observed mLCLQ with a scale-specific reference distribution^51^. At each spatial scale s, this reference distribution is generated by permuting the cell-type labels of non-reference cells within a region of size s around the reference cell, conditional on the spatial positions of all cells and on the identity of reference cells.

This scale-specific permutation preserves tissue architecture at scales larger than *s* while disrupting cell-type associations at scales equal to or smaller than *s*. At small permutation scales, only fine-scale spatial relationships are disrupted, so the SES is sensitive to local co-localization. At large permutation scales, broader spatial patterns are disrupted, so the SES reflects co-localization relative to a more permissive reference. As s approaches the size of the tissue, the within-region shuffle approaches the global shuffle used in the tissue-level test.

To generate an empirical null distribution at scale s, we hold all spatial coordinates fixed and perform a shuffle of cell-type labels per permutation replicate. For each reference cell *i* at each scale *s*, MANGO constructs a square tile of side length s (in 2D), or a cube of edge length s (in 3D) centered on cell i and permutes the cell-type labels of all non-reference cells within that tile. Each reference cell therefore receives its own locally permuted null configuration, following the conditional permutation paradigm established for local indicators of spatial association^52–55^. After each shuffle, the mLCLQ is recomputed at every original reference cell coordinate. We chose square (or cubic) permutation regions for computational efficiency. This procedure is repeated *P* times (default *P* = 999) with different random seeds at each scale, and is performed across a series of spatial scales *s*_1_ < *s*_2_ < ⋯ < *s_M_*.

For each reference cell *i* at each scale *s*, we compute the standardized enrichment score (SES)^51^:

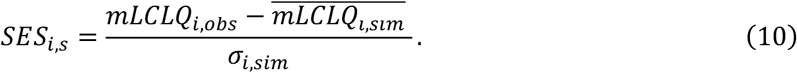

where the mean and standard deviation are computed across the *P* permuted values at scale *s*. The SES serves as a descriptive spatial score that characterizes the strength of local enrichment for visualization and downstream analyses (e.g., identifying MANGO-positive neighborhoods and partitioning cells for differential expression). For each cell-type combination, we report the full SES trend across all tested scales as the primary visualization, with the mean SES across reference cells on the y-axis and the permutation scale on the x-axis, accompanied by standard error bars.

The tissue-level permutation test and the cell-level SES address distinct inferential goals; the former provides a formal significance statement for the tissue as a whole, while the latter localizes co-localization to specific reference cells. Because the two quantities are derived from different permutation procedures (global versus scale-specific), their agreement is empirical rather than guaranteed. We verified concordance across all simulation settings (Supplementary Figs. S40–S43) and recommend using the tissue-level p-value for significance statements and the SES for descriptive localization.

For downstream cell-level classification in real-data analyses, we used an SES threshold adjusted for multiple testing with a Bonferroni correction as a descriptive cutoff to partition reference cells into MANGO-positive and MANGO-negative groups, with a nominal threshold of 1.96 adjusted for multiple testing using the Bonferroni correction. This threshold serves as a descriptive partition for visualization and downstream analysis rather than a formal per-cell hypothesis test; tissue-level significance is established by the permutation p-value (Eqs. 7–9). To evaluate the empirical false-positive rate of this cutoff, we examined the fraction of reference cells exceeding SES > 1.96 across all null simulation replicates. Under null conditions (pairwise-only aggregation with no higher-order co-localization), a median of 0.38% of reference cells exceeded the threshold at a background D-cell proportion of 95% (interquartile range: 0.00%–2.99%; Supplementary Fig. S55). We also report the proportion of reference cells that exceed this threshold as a descriptive measure of how widespread co-localization is across the tissue.

### Parameter sensitivity and robustness

MANGO requires three user-defined parameters: the neighborhood size k, the set of permutation scales {*s*_1_, *s*_2_, …, *s_M_*}, and the number of permutations *P*. We summarize parameter guidance below; full sensitivity analyses are provided in Supplementary Figures S7-S39. Edge effects for reference cells near the tissue boundary are evaluated in Supplementary Fig. S48, which confirms that the false-positive rate is not inflated.

#### Neighborhood size

We used 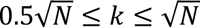 as an initial reference, then selected k based on the spatial extent of the structure and the abundance of query cell types. This range yielded stable detection across simulation settings, with empirical power ranging from 0.933 to 0.965 and false positive rate below 0.05 (Supplementary Figures. S7-S39). For the three real datasets, this heuristic yielded k = 15, 30 (MIBI-TOF, N ≈ 3,000–5,000), k = 3,000 (Deep-STARmap, N = 198,675), and k = 100 (STARmap PLUS, N = 9,770). The Deep-STARmap dataset, with its three-dimensional geometry and substantially larger cell count, required a neighborhood size outside this heuristic range; we selected k = 3,000 based on the spatial extent of the neuroanatomical structures of interest and verified stability across k = 2,000–4,000 (Supplementary Figs. S53–S54). For three-dimensional datasets or tissues with highly variable cell density, we recommend selecting k based on the spatial extent of the structures of interest and validating with neighborhood visualizations, as the default heuristic may not apply. We recommend visualizing representative neighborhoods to confirm biological reasonableness; the MANGO package provides a plotting function for this purpose.

#### Permutation scales

Scales should span from the expected size of the smallest relevant multicellular structure to the full tissue diameter, avoiding scales smaller than the typical inter-cell distance. We recommend 5–8 scales across this range. Across all simulation settings, the choice of scale range had a larger effect on sensitivity than the choice of k (Supplementary Figs. S40-S44).

#### Number of permutations

*P* = 999 permutations were used across the simulation and real datasets. Increasing *P* from 999 to 9999 did not substantively change results (Spearman *ρ* > 0.999 for both the circle and ring designs; Supplementary Fig. S49). Users should verify that the minimum achievable p-value, 1/(*P* + 1), does not exceed the Bonferroni-corrected threshold *α*/*M*.

#### Selection of cell-type combinations

The number of possible triplets among *c* cell types grows as *O*(*c*^3^). For datasets with many cell types, we recommend first performing pairwise screening with existing methods, then applying MANGO to selected combinations of biological interest. This strategy may miss higher-order co-localizations with no significant constituent pairs, a scenario MANGO is designed to detect, so combinations motivated by prior knowledge may be tested regardless of pairwise results. The total number of combinations tested should be corrected for in multiple testing.

#### Kernel shape

We evaluated Gaussian, Matérn, and exponential distance-decay kernels and found that the Gaussian kernel produced the most stable SES estimates across cell densities (Supplementary Fig. S46-S47); all three are available in the package.

### Simulation design

#### Cell position generation

All simulations were performed on a 2,000 × 2,000 μm spatial domain, with each replicate containing 5,000 cells. Cell positions were generated by sampling x- and y-coordinates independently from a uniform distribution on [0, 2000], producing a spatially homogeneous point pattern before cell-type labels were assigned. This spatial homogeneity ensures that simulated aggregation was generated entirely by assigning cell-type labels to spatial domains, rather than by increasing cell density within aggregation regions. Each tissue contained three query cell types (A, B, and C) and one background cell type (D). The background parameter BG was varied across seven values (0.85, 0.90, 0.95, 0.97, 0.98, 0.99, and 1.00) and specified the probability that a cell located outside of aggregation domains was assigned to type D; the remaining probability (1 − BG) was divided equally among A, B, and C (Supplementary Fig. S1).

### Null simulations

Null simulations contained pairwise spatial aggregation for every pair among {*A*, *B*, *C*} but no higher-order triple-cell-type co-localization. Nonoverlapping circular regions were placed on the tissue, with each region containing exactly two of the three query cell types. Because the circles did not overlap, any local neighborhood could contain at most two of the three query cell types. We implemented two null designs.

#### Null Design 1 (three large circles)

Three circular domains of radius 350 μm were generated, one per pairwise combination (A–B, A–C, B–C). The domains were positioned without overlap, and their minimum edge-to-edge separation was varied across five values: 0, 20, 50, 100, and 200 μm. Combined with seven background proportions, this yielded 5 × 7 = 35 settings.

#### Null Design 2 (18 small circles)

Eighteen nonoverlapping circular regions were placed on the tissue (six per pairwise combination), with circle radii varied across five values: 50, 75, 100, 125, and 150 μm. Combined with seven background proportions, this yielded 5 × 7 = 35 settings.

In total, the two null designs produced 70 settings, with 100 replicates per setting. We confirmed in every null replicate that no cell had all three query cell types among its k-nearest neighbors at the neighborhood sizes used for testing (Supplementary Fig. S4). Because A, B, and C could also occur at low frequency outside the domains whenever BG < 1.00, the null ground truth was defined by the absence of statistically significant triple-cell-type aggregation rather than by the complete absence of all three query cell types from every local neighborhood.

### Alternative simulations

Alternative simulations were designed to place A, B, and C within shared local neighborhoods through spatial overlap among circular or concentric-ring domains. Four architectures were implemented (Supplementary Table S1), generating a continuum from strong triple co-localization to its complete absence.

#### Design 1 (overlapping circles, A-B pairwise circle overlaps with the C circle)

Two circular regions of equal radius (r = 350 μm) were placed on the tissue section with varying inter-centroid distance. The first circle contains a 50:50 mixture of A and B cells, while the second contains only C cells. Inter-centroid distances were varied across seven values: 50, 150, 250, 350, 550, 650, and 750 μm. At small distances, circles overlapped, and all three types co-occurred in the overlap zone; at large distances, circles separated and only pairwise aggregation remained. Intermediate inter-centroid distance (450 μm) was omitted because approximately half of the domains overlapped, creating ambiguous ground truth. Settings: 7 distances × 7 background proportions = 49.

#### Design 2 (overlapping circles, A-B pairwise circle overlaps with B-C pairwise circle)

The same geometry as Design 1, but both circles contained a 50:50 mixture of two cell types. The first circle contained types A and B, and the second contained types B and C. Settings: 7 distances × 7 background proportions = 49.

#### Design 3 (overlapping circles, all pairwise compositions)

Three circular domains of equal radius (r = 350 μm), each containing a 50:50 mixture of two cell types (A–B, B–C, and A–C, respectively), such that triple-cell-type aggregation was present only in the overlap zones. Settings: 7 distances × 7 background proportions = 49.

#### Design 4 (concentric rings)

A central B-cell core of radius 150 μm was surrounded by a ring of A cells (thickness 100 μm) and a ring of C cells (thickness 150 μm). The degree of higher-order aggregation was controlled by the overlap between adjacent ring layers, varied across eight values: 10, 20, 30, 70, 80, 90, 100, and 110 μm. Intermediate overlap distances (40–60 μm) were omitted to avoid ambiguous ground truth. Settings: 8 overlap values × 7 background proportions = 56.

In total, the four alternative designs yielded 203 settings, with 100 replicates per setting.

### Evaluation metrics

For each simulation replicate, we applied MANGO and the compared methods and classified the result as a detection (positive) or a non-detection (negative). All power and false positive rates reported in the main text are computed from the tissue-level permutation p-value (Eqs. 7–9). SES-based detection rates, computed as the proportion of replicates in which the mean SES exceeded the Bonferroni-corrected threshold of 2.39 (α = 0.05/3, two-sided), are reported in Supplementary Figs. S40–S43 as a secondary benchmark to validate concordance between the two criteria.

#### Null simulations

A replicate was classified as a positive detection if the tissue-level permutation p-value was significant after Bonferroni correction across the three tested interactions at α = 0.05. This strict criterion was applied because no triple-cell-type aggregation was expected at any spatial scale in the null simulations.

#### Alternative simulations (Designs 1-3)

Permutation scales of 1,750 and 2,000 μm were considered as scales at which triple-cell-type aggregation exists. A replicate was classified as positive if significant aggregation was detected at both scales. Only inter-centroid distances that created unambiguous triple co-localization (50, 150, 250, 350 μm) were used to benchmark power; only inter-centroid distances that created clear domain separations (550, 650, 750 μm) were used to benchmark false positive rate.

#### Alternative simulations (Design 4)

Because the ring domains are more compact, the replicate was classified as positive if significant aggregation was detected at any of the permutation scales of 1,000, 1,500, or 1,750 μm. A neighborhood size of k = 15 was used for the ring design to restrict neighborhoods within the relatively narrow ring layers.

Power was defined as the proportion of alternative replicates with a positive detection. The false positive rate was defined as the number of false positives divided by the total number of tests within each setting. Power comparisons are reported at a fixed false-positive rate threshold of 5%.

### Compared methods

#### CRAWDAD

We used the CRAWDAD R package (version 1.0.1)^11^. Permutation scales were matched to those used in MANGO. Neighborhood distances were set to 50 μm for simulation, MIBI-TOF, and STARmap PLUS datasets, and to 50, 250, and 500 μm for the Deep-STARmap dataset. Five permutations per scale were used with square tiles. Z-score significance thresholds were Bonferroni-corrected based on the number of cell-type pairs. We implemented two inference strategies for higher-order aggregation. The conjunction strategy (CRAWDAD) inferred triple-cell-type aggregation if and only if all three constituent pairwise interactions (A–B, A–C, B–C) were individually significant at the Bonferroni-corrected Z-score threshold; within each pair, detection of aggregation in either direction constituted a significant pairwise interaction. The merged-query strategy (CRAWDAD_Q) relabeled all B and C cells as a single type, “Q”, and tested a single pairwise enrichment against the reference^56^. This approach evaluates whether the combined query types are enriched around the reference, but does not distinguish whether both query types are jointly present or only one drives the enrichment.

#### Ripley’s K Cross

We used the spatstat R package (version 3.3.3)^57^ to compute Ripley’s K Cross function with isotropic edge correction, subtracting the theoretical K for a homogeneous Poisson process. For the merged-query variant (RIPLEY_Q), query types were combined before computing Ripley’s K Cross^56^. The maximum radius was matched to MANGO’s maximum permutation scale.

### Real data analyses

#### Analyzed datasets

##### Triple-negative breast cancer data by MIBI-TOF

A pre-processed MIBI-TOF dataset was obtained from the Stanford TNBC cohort, comprising treatment-naive primary tumor samples collected at Stanford Hospital and profiled using multiplexed ion-beam imaging by time-of-flight (MIBI-TOF). The dataset contains 277 tissue regions of interest from 142 patients, each consisting of a 1.5 mm tissue microarray core. Archival formalin-fixed paraffin-embedded tumor specimens (ER and PR positivity <1%, HER2 unamplified) were reviewed by pathologists and assembled into tissue microarrays. Quantitative MIBI-TOF images were acquired at cellular resolution, then standardized and preprocessed, including image compensation, normalization, and quality control, as described in the original publication. Cells were segmented using the Mesmer deep learning framework and annotated using the Pixie phenotyping pipeline^58,59^. The resulting dataset contains 20 cell types, including B cells, CD4+ T cells, CD8+ T cells, macrophages, monocytes, dendritic cells/antigen-presenting cells, NK cells, neutrophils, fibroblasts, endothelial cells, and epithelial/cancer subtypes (Cancer 1, Cancer 2, Cancer 3). No additional filtering was applied beyond the original study.

For the B cell:CD4+ T cell:CD8+ T cell analysis, neighborhoods were constructed with k = 15 and 30 in the reference-excluding mode, because B cells showed strong self-aggregation in lymphocyte-rich regions. For the B cell:APC:CD4+ T cell analysis, k was increased to 30 to accommodate the sparser distribution of APCs; the reference-excluding mode was used. For the CAF analysis, k = 30 was used in the reference-including mode because fibroblasts were spatially intermixed with other cell types. Permutation testing was performed at scales of 50, 250, 500, 1,000, 1,500, and 1,750 μm, with 999 permutations per scale. Tissue-level significance was assessed using the tissue-level permutation test with a Bonferroni correction across the cell-type combinations tested at α = 0.05. For single-tissue analysis, observed and permuted mLCLQ scores were transformed using log(1 + *mLCLQ*) to obtain the tissue-level statistics. For CRAWDAD, a neighborhood distance of 50 μm was used.

##### Mouse brain data by Deep-STARmap (3D)

A three-dimensional spatial transcriptomics dataset of a thick mouse brain slice was obtained from the Deep-STARmap study. Deep-STARmap generates spatially resolved transcriptomic profiles through iterative rounds of in situ sequencing and high-resolution confocal imaging across volumetric tissue sections, enabling detection of hundreds to thousands of RNA targets while preserving three-dimensional spatial context. The dataset contains 198,675 cells with spatial coordinates spanning x: 210–13,912, y: 7–12,990, z: 1–208, corresponding to physical dimensions of 4.5 mm × 4.5 mm × 150 μm. The obtained data are 3D-segmented, and cell types were classified using FuseMap with a previously published brain spatial atlas as a reference. No additional cell or gene filtering was applied.

For MANGO, analysis was performed in three-dimensional mode, constructing k-nearest-neighbor neighborhoods and permutation cubes using all three spatial coordinates. Neighborhoods were constructed with k = 3,000 in the reference-excluding mode. Permutation testing was performed at scales of 1,000, 2,000, 3,000, 4,000, and 5,000 μm, with 99 permutations per scale. The larger scales observed in the MIBI-TOF analysis reflect larger tissue dimensions and higher cell density. Tissue-level significance was assessed using a Bonferroni correction across the combinations tested at α = 0.05. Because the z-range (207 units) is substantially smaller than the x and y ranges (∼13,000 units), cubic permutation regions encompass a larger fraction of the z-extent at any given scale. We verified that this anisotropy did not affect false positive rate control by applying MANGO to globally permuted data. For CRAWDAD, neighborhood distances of 50 μm were used on the two-dimensional projection (x, y coordinates), as CRAWDAD does not natively support three-dimensional analysis.

##### Mouse hippocampus data by STARmap PLUS

A spatial multi-omics dataset was obtained from a transgenic Alzheimer’s disease mouse model (TauPS2APP)^60^ and matched wild-type controls at 8 and 13 months of age, using STARmap PLUS. In the present study, we analyzed the 13-month disease sample (data ID: spatial_13months-disease-replicate_2). The dataset contains measurements of 2,766 genes across approximately 10,000 cells in the mouse hippocampus and surrounding cortex. Tissue sections were cryosectioned, chemically processed, and subjected to sequential in situ sequencing (SEDAL) combined with immunostaining and high-resolution confocal imaging. Spatial coordinates were derived using a standardized image-processing pipeline that included image registration, spot detection, and barcode decoding, as described in the original publication. Cell segmentation was performed using StarDist, and phosphorylated-tau (p-tau) protein images were processed using a Fiji macro. Cell-type annotations were obtained using Scanpy followed by PCA-based subclustering^61^. Amyloid-β plaque positions (136 plaques) were extracted from immunostaining data and registered to the same coordinate system as cell-level coordinates, enabling joint analysis of cellular distributions relative to plaque positions.

For MANGO, plaque centroids were used as reference positions in the reference-excluding mode. Neighborhoods were constructed with k = 100 for both the higher-order analysis and downstream neighborhood characterization. The higher-order interaction tested was the quadruple combination of Aβ plaques (reference) with microglia, astrocytes, and oligodendrocytes (query). Permutation testing was performed at scales of 250, 500, 750, 1,000, 1,250, 1,500, 1,750, and 2,000 μm, with 99 permutations per scale. Tissue-level significance was assessed using a Bonferroni correction across the combinations tested at α = 0.05. For CRAWDAD, a neighborhood distance of 50 μm was used.

### Downstream analyses

#### Cohort-Level Analysis

We compared MANGO-detected B-CD4+T-CD8+T cell co-localization with its three constituent pairwise colocations, B-CD4+T, B-CD8+T, and CD4+T_CD8+T. This analysis quantified the tissue regions in which significant higher-order co-localization was detected while one or more constituent pairwise relationships were missing. Each cell-type combination was evaluated using 999 independent, non-sequential whole-FOV label permutations. All cell types, including reference cells, were included in the permutations. For each FOV, the proportion of immune cells was calculated. Immune cell types include APC, B, CD163_Mac, CD4T, CD68_Mac, CD8T, Mac_Other, Mast, Monocyte, Neutrophil, NK, T_Other, and Treg.

#### Survival analysis

To assess the clinical relevance of MANGO-detected higher-order co-localization, we performed survival analysis on a set of biologically motivated triple-cell-type combinations in the TNBC cohort, selected based on known roles in the tumor microenvironment (Supplementary Table S2) independently of MANGO detection results, rather than testing all possible triplets. Benjamini–Hochberg correction was applied across the 20 tested combinations. Patients were stratified by whether any of their tissue regions exhibited significant higher-order co-localization for a given combination (tissue-level permutation). Raw mLCLQ values were used to calculate tissue-level p-values. For the survival analysis, the reference-including mode was applied uniformly across all patients and combinations, with all cell-type labels, including reference cells, permuted. This mode was chosen to ensure comparability across patients, because the degree of reference-cell self-aggregation varies across tissue regions, and applying different modes per region would confound between-patient comparisons. For patients with two tissue regions, p-values were aggregated by taking the minimum across regions; alternative aggregation methods (Cauchy^62^, Simes^63^) yielded concordant results (Supplementary Figs. S56-S57). Recurrence-free survival was used as the endpoint because most patients (99/142) lacked a documented death date. Associations between triple-cell-type interactions and recurrence-free survival were estimated using Cox proportional hazards models, adjusting for the number of tissue regions and total reference cell count.

#### Chord diagram analysis

To compare pairwise interaction patterns inside and outside MANGO-detected neighborhoods, we partitioned non-reference cells into three groups: (i) cells within neighborhoods of reference cells with SES > 1.96 at the recovered scale (MANGO-positive), (ii) cells within neighborhoods with SES ≤ 1.96 (MANGO-negative), and (iii) cells outside all reference-cell neighborhoods. Within each group, pairwise spatial enrichment was computed for all cell-type pairs using a one-sided exact binomial test: for each cell, we tested whether the proportion of each other cell type in its k-nearest-neighbor neighborhood exceeded the global proportion. Significance was assessed at *α* = 0.05 after Bonferroni correction across cell-type pairs. In the chord diagrams, connections indicate significant pairwise aggregations, connection color denotes the reference cell type, and connection width reflects the proportion of reference cells exhibiting that interaction. Differences in interaction proportions between MANGO-positive and MANGO-negative groups were assessed using chi-squared tests. This analysis was applied to both the TNBC and Alzheimer’s datasets.

#### CAF interaction heterogeneity analysis

To characterize within-cell-type spatial heterogeneity in the TNBC dataset, MANGO cell-level SES values were computed for each fibroblast relative to each other cell type, yielding a cell-by-cell-type interaction profile matrix. Principal component analysis was performed on this matrix to identify axes of variation in fibroblast interaction patterns. Protein expression differences between fibroblast subgroups, those with significant positive SES for Cancer 1 cells versus those with significant positive SES for endothelial cells, were assessed using the two-sided Wilcoxon rank-sum test with Bonferroni correction across proteins.

### Differential expression analysis

To evaluate whether MANGO-defined plaque neighborhoods in the Alzheimer’s dataset are transcriptionally distinct, we compared gene expression in two ways: first, between cells in MANGO-positive plaque neighborhoods (SES > 1.96 at the recovered scale) and cells in MANGO-negative plaque neighborhoods (SES ≤ 1.96), and then between cells in MANGO-positive neighborhoods and cells outside all plaque neighborhoods. Analysis was restricted to cells within plaque-centered neighborhoods defined by the k = 100 construction. Of the 136 Aβ plaques, 42 exhibited significant higher-order aggregation with the three query cell types. Of the 9,634 non-reference cells, 1,995 were in MANGO-positive plaque neighborhoods, 3,696 in MANGO-negative plaque neighborhoods, and 3,943 outside plaque neighborhoods. Differential expression testing was performed separately for each annotated cell type using the two-sided Wilcoxon rank-sum test in Seurat^64^ (version 5.3.0, FindMarkers function with default parameters: min.pct = 0.01, logfc.threshold = 0.1) on log-normalized expression values. P-values were Bonferroni-corrected across all tested genes within each cell type.

## Code reproducibility

All statistical calculations were performed in R (version 4.4.2). Analysis code is available at https://github.com/ZihanYang030/mango.

## Notes

https://github.com/ZihanYang030/mango

### Competing Interest Statement

The authors have declared no competing interest.

## References

1. Bressan, D., Battistoni, G. & Hannon, G. J. The dawn of spatial omics. Science 381, eabq4964.

2. Keren, L. et al. A Structured Tumor-Immune Microenvironment in Triple Negative Breast Cancer Revealed by Multiplexed Ion Beam Imaging. Cell 174, 1373–1387.e19 (2018).

3. Schürch, C. M. et al. Coordinated Cellular Neighborhoods Orchestrate Antitumoral Immunity at the Colorectal Cancer Invasive Front. Cell 182, 1341–1359.e19 (2020).

4. Bouchard, G. et al. A quantitative spatial cell-cell colocalizations framework enabling comparisons between in vitro assembloids and pathological specimens. Nat. Commun. 16, 1392 (2025).

5. Cai, J. et al. A statistical method for detecting spatiotemporal co-occurrence patterns. Int. J. Geogr. Inf. Sci. 33, 967–990 (2019).

6. Leslie, T. F. & Kronenfeld, B. J. The Colocation Quotient: A New Measure of Spatial Association Between Categorical Subsets of Points. Geogr. Anal. 43, 306–326 (2011).

7. Palla, G. et al. Squidpy: a scalable framework for spatial omics analysis. Nat. Methods 19, 171–178 (2022).

8. Schapiro, D. et al. histoCAT: analysis of cell phenotypes and interactions in multiplex image cytometry data. Nat. Methods 14, 873–876 (2017).

9. Ripley, B. D. Modelling Spatial Patterns. J. R. Stat. Soc. Ser. B Stat. Methodol. 39, 172–192 (1977).

10. Bull, J. A. et al. MuSpAn: a toolbox for multiscale spatial analysis. Nat. Commun. 17, 9737 (2026).

11. Dos Santos Peixoto, R., et al. Characterizing cell-type spatial relationships across length scales in spatially resolved omics data. Nat. Commun. 16, 350 (2025).

12. Cabrita, R. et al. Tertiary lymphoid structures improve immunotherapy and survival in melanoma. Nature 577, 561–565 (2020).

13. Zhao, L. et al. Tertiary lymphoid structures in diseases: immune mechanisms and therapeutic advances. Signal Transduct. Target. Ther. 9, 225 (2024).

14. Paolicelli, R. C. et al. Synaptic Pruning by Microglia Is Necessary for Normal Brain Development. Science 333, 1456–1458 (2011).

15. Zhang, W., Xiao, D., Mao, Q. & Xia, H. Role of neuroinflammation in neurodegeneration development. Signal Transduct. Target. Ther. 8, 267 (2023).

16. Lee, J.-H. et al. Astrocytes phagocytose adult hippocampal synapses for circuit homeostasis. Nature 590, 612–617 (2021).

17. Hu, Y. et al. Unsupervised and supervised discovery of tissue cellular neighborhoods from cell phenotypes. Nat. Methods 21, 267–278 (2024).

18. Varrone, M., Tavernari, D., Santamaria-Martínez, A., Walsh, L. A. & Ciriello, G. CellCharter reveals spatial cell niches associated with tissue remodeling and cell plasticity. Nat. Genet. 56, 74–84 (2024).

19. Yu, Y. et al. TrimNN: characterizing cellular community motifs for studying multicellular topological organization in complex tissues. Nat. Commun. 16, 7737 (2025).

20. Ranek, J. S. et al. The automated computational workflow QUICHE reveals structural definitions of antitumor responses in triple-negative breast cancer. *Nat*. Cancer 7, 451–468 (2026).

21. Sui, X. et al. Scalable spatial single-cell transcriptomics and translatomics in 3D thick tissue blocks. Nat. Methods 22, 2574–2584 (2025).

22. Zeng, H. et al. Integrative in situ mapping of single-cell transcriptional states and tissue histopathology in a mouse model of Alzheimer’s disease. Nat. Neurosci. 26, 430–446 (2023).

23. Wang, X. et al. Spatial transcriptomics reveals substantial heterogeneity in triple-negative breast cancer with potential clinical implications. Nat. Commun. 15, 10232 (2024).

24. Fan, X. et al. Characterizing tertiary lymphoid structures associated single-cell atlas in breast cancer patients. Cancer Cell Int. 25, 12 (2025).

25. Zhang, Y. et al. Single-cell analyses reveal key immune cell subsets associated with response to PD-L1 blockade in triple-negative breast cancer. Cancer Cell 39, 1578–1593.e8 (2021).

26. Hollern, D. P. et al. B Cells and T Follicular Helper Cells Mediate Response to Checkpoint Inhibitors in High Mutation Burden Mouse Models of Breast Cancer. Cell 179, 1191–1206.e21 (2019).

27. Eng, J. R., et al. Highly multiplexed imaging reveals prognostic immune and stromal spatial biomarkers in breast cancer. JCI Insight 10, (2025).

28. Gagliano, T. et al. PIK3Cδ expression by fibroblasts promotes triple-negative breast cancer progression. J. Clin. Invest. 130, 3188–3204 (2020).

29. Costa, A. et al. Fibroblast Heterogeneity and Immunosuppressive Environment in Human Breast Cancer. Cancer Cell 33, 463–479.e10 (2018).

30. Bartoschek, M. et al. Spatially and functionally distinct subclasses of breast cancer-associated fibroblasts revealed by single cell RNA sequencing. Nat. Commun. 9, 5150 (2018).

31. Liu, Y. et al. Conserved spatial subtypes and cellular neighborhoods of cancer-associated fibroblasts revealed by single-cell spatial multi-omics. Cancer Cell 43, 905–924.e6 (2025).

32. Sun, K. et al. Oxidized ATM-mediated glycolysis enhancement in breast cancer-associated fibroblasts contributes to tumor invasion through lactate as metabolic coupling. EBioMedicine 41, 370–383 (2019).

33. Becker, L. M. et al. Epigenetic Reprogramming of Cancer-Associated Fibroblasts Deregulates Glucose Metabolism and Facilitates Progression of Breast Cancer. Cell Rep. 31, 107701 (2020).

34. Pavlides, S. et al. The reverse Warburg effect: Aerobic glycolysis in cancer associated fibroblasts and the tumor stroma. Cell Cycle 8, 3984–4001 (2009).

35. Vainchtein, I. D. et al. Astrocyte-derived interleukin-33 promotes microglial synapse engulfment and neural circuit development. Science 359, 1269–1273 (2018).

36. Cheng, Y.-T. et al. Inhibitory input directs astrocyte morphogenesis through glial GABABR. Nature 617, 369–376 (2023).

37. Sierra, A. et al. Microglia Shape Adult Hippocampal Neurogenesis through Apoptosis-Coupled Phagocytosis. Cell Stem Cell 7, 483–495 (2010).

38. Stevens, B. et al. The Classical Complement Cascade Mediates CNS Synapse Elimination. Cell 131, 1164–1178 (2007).

39. Habib, N. et al. Disease-associated astrocytes in Alzheimer’s disease and aging. Nat. Neurosci. 23, 701–706 (2020).

40. Sasmita, A. O. et al. Oligodendrocytes produce amyloid-β and contribute to plaque formation alongside neurons in Alzheimer’s disease model mice. Nat. Neurosci. 27, 1668–1674 (2024).

41. Kaeser, S. A. et al. Cystatin C modulates cerebral β-amyloidosis. Nat. Genet. 39, 1437–1439 (2007).

42. Quintela-López, T. et al. Aβ oligomers promote oligodendrocyte differentiation and maturation via integrin β1 and Fyn kinase signaling. Cell Death Dis. 10, 445 (2019).

43. Shang, L., Wu, P. & Zhou, X. Statistical identification of cell type-specific spatially variable genes in spatial transcriptomics. Nat. Commun. 16, 1059 (2025).

44. Keren-Shaul, H. et al. A Unique Microglia Type Associated with Restricting Development of Alzheimer’s Disease. Cell 169, 1276–1290.e17 (2017).

45. Ofengeim, D., et al. RIPK1 mediates a disease-associated microglial response in Alzheimer’s disease. Proc. Natl. Acad. Sci. 114, E8788–E8797 (2017).

46. Chen, W.-T. et al. Spatial Transcriptomics and In Situ Sequencing to Study Alzheimer’s Disease. Cell 182, 976–991.e19 (2020).

47. Kenigsbuch, M. et al. A shared disease-associated oligodendrocyte signature among multiple CNS pathologies. Nat. Neurosci. 25, 876–886 (2022).

48. Mallach, A. et al. Microglia-astrocyte crosstalk in the amyloid plaque niche of an Alzheimer’s disease mouse model, as revealed by spatial transcriptomics. Cell Rep. 43, 114216 (2024).

49. Jin, S., Plikus, M. V. & Nie, Q. CellChat for systematic analysis of cell–cell communication from single-cell transcriptomics. Nat. Protoc. 20, 180–219 (2025).

50. Cang, Z. et al. Screening cell–cell communication in spatial transcriptomics via collective optimal transport. Nat. Methods 20, 218–228 (2023).

51. Gotelli, N. J. & McCabe, D. J. SPECIES CO-OCCURRENCE: A META-ANALYSIS OF J. M. DIAMOND’S ASSEMBLY RULES MODEL. Ecology 83, 2091–2096 (2002).

52. Anselin, L. Local Indicators of Spatial Association—LISA. Geogr. Anal. 27, 93–115 (1995).

53. Wang, F., Hu, Y., Wang, S. & Li, X. Local Indicator of Colocation Quotient with a Statistical Significance Test: Examining Spatial Association of Crime and Facilities. Prof. Geogr. 69, 22– 31 (2017).

54. Boots, B. Developing local measures of spatial association for categorical data. J. Geogr. Syst. 5, 139–160 (2003).

55. Cai, F., Chen, J., Chen, T., Zhang, B. & Fan, W. Mining significant local spatial association rules for multi-category point data. Heliyon 10, e25047 (2024).

56. Van Lieshout, M. N. M. & Baddeley, A. J. Indices of Dependence Between Types in Multivariate Point Patterns. Scand. J. Stat. 26, 511–532 (1999).

57. Baddeley, A., Rubak, E. & Turner, R. Spatial Point Patterns: Methodology and Applications with R. (CRC Press, Taylor & Francis Group, Boca Raton ; London ; New York, 2016).

58. Greenwald, N. F. et al. Whole-cell segmentation of tissue images with human-level performance using large-scale data annotation and deep learning. Nat. Biotechnol. 40, 555– 565 (2022).

59. Liu, C. C. et al. Robust phenotyping of highly multiplexed tissue imaging data using pixel-level clustering. Nat. Commun. 14, 4618 (2023).

60. Lee, S.-H. et al. Trem2 restrains the enhancement of tau accumulation and neurodegeneration by β-amyloid pathology. Neuron 109, 1283–1301.e6 (2021).

61. Wolf, F. A., Angerer, P. & Theis, F. J. SCANPY: large-scale single-cell gene expression data analysis. Genome Biol. 19, 15 (2018).

62. Liu, Y. & Xie, J. Cauchy Combination Test: A Powerful Test With Analytic *p* -Value Calculation Under Arbitrary Dependency Structures. J. Am. Stat. Assoc. 115, 393–402 (2020).

63. Simes, R. J. An improved Bonferroni procedure for multiple tests of significance. Biometrika 73, 751–754 (1986).

64. Hao, Y. et al. Dictionary learning for integrative, multimodal and scalable single-cell analysis. Nat. Biotechnol. 42, 293–304 (2024).

