## Supplementary I for "MANGO: Mapping Multi-cell-type Multi-scale Spatial Relationships in Spatially Resolved Omics"

[1]Department of Biostatistics, The University of Texas MD Anderson Cancer Center, Houston, TX 77030, USA
[2]Department of Bioengineering, Rice University, Houston, TX 77005, USA
[3]Translational and Basic Science Research in Early Lesions (TBEL) Program
[4]Institute for Data Science in Oncology, The University of Texas MD Anderson Cancer Center, Houston, TX, 77030, USA.
#: correspondence to Lulu Shang (lshang@mdanderson.org)

### Supplementary Figures and Tables

#### Supplementary Information I


***Simulation: Setup and Null Benchmarking***

Fig. S1. Null simulation scenario overview.
Fig. S2. Null simulation false positive rate across the full BG sweep for MANGO and CRAWDAD comparison.
Fig. S3. Null simulation false positive rate for MANGO and Ripley's K comparison.
Fig. S4. Empirical cell neighborhood composition verification of null scenarios.

***Simulation: Alternative Design Schematic***

Fig. S5. Schematic illustration of simulation designs.

***Simulation: Alternative Design 1-3, Power and False Positive Rate***

Fig. S6. Power and false positive rate across the full BG sweep in Designs 1–3 (circle designs).
Fig. S7. MANGO tissue-level permutation results in Design 1 (k = 15; log-transformed).
Fig. S8. MANGO tissue-level permutation results in Design 1 (k = 35; log-transformed).
Fig. S9. MANGO tissue-level permutation results in Design 1 (k = 55; log-transformed).
Fig. S10. MANGO tissue-level permutation results in Design 2 (k = 15; log-transformed).
Fig. S11. MANGO tissue-level permutation results in Design 2 (k = 35; log-transformed).
Fig. S12. MANGO tissue-level permutation results in Design 2 (k = 55; log-transformed).
Fig. S13. MANGO tissue-level permutation results in Design 3 (k = 15; log-transformed).
Fig. S14. MANGO tissue-level permutation results in Design 3 (k = 35; log-transformed).
Fig. S15. MANGO tissue-level permutation results in Design 3 (k = 55; log-transformed).
Fig. S16. MANGO tissue-level permutation results in Design 1 (k = 15; untransformed).
Fig. S17. MANGO tissue-level permutation results in Design 1 (k = 35; untransformed).
Fig. S18. MANGO tissue-level permutation results in Design 1 (k = 55; untransformed).
Fig. S19. MANGO tissue-level permutation results in Design 2 (k = 15; untransformed).
Fig. S20. MANGO tissue-level permutation results in Design 2 (k = 35; untransformed).
Fig. S21. MANGO tissue-level permutation results in Design 2 (k = 55; untransformed).
Fig. S22. MANGO tissue-level permutation results in Design 3 (k = 15; untransformed).
Fig. S23. MANGO tissue-level permutation results in Design 3 (k = 35; untransformed).
Fig. S24. MANGO tissue-level permutation results in Design 3 (k = 55; untransformed).
Fig. S25. CRAWDAD tissue-level permutation results in Design 1.
Fig. S26. CRAWDAD tissue-level permutation results in Design 2.
Fig. S27. CRAWDAD tissue-level permutation results in Design 3.
Fig. S28. CRAWDAD (modified) tissue-level permutation results in Design 1.
Fig. S29. CRAWDAD (modified) tissue-level permutation results in Design 2.
Fig. S30. CRAWDAD (modified) tissue-level permutation results in Design 3.

***Simulation: Alternative Design 4, Power and False Positive Rate***

Fig. S31. Power and false positive rate across the full BG sweep in Design 4 (concentric ring design).
Fig. S32. MANGO tissue-level permutation results in Design 4 (k = 15; log-transformed).
Fig. S33. MANGO tissue-level permutation results in Design 4 (k = 35; log-transformed).
Fig. S34. MANGO tissue-level permutation results in Design 4 (k = 55; log-transformed).
Fig. S35. MANGO tissue-level permutation results in Design 4 (k = 15; untransformed).
Fig. S36. MANGO tissue-level permutation results in Design 4 (k = 35; untransformed).
Fig. S37. MANGO tissue-level permutation results in Design 4 (k = 55; untransformed).
Fig. S38. CRAWDAD tissue-level permutation results in Design 4.
Fig. S39. CRAWDAD (modified) tissue-level permutation results in Design 4.

### Supplementary Information II


***Simulation: Scale-Specific Analysis in Design 4***
Fig. S40. False positive rate at smaller permutation scales (50, 250, 500 μm) in Design 4.
Fig. S41. False positive rate at larger permutation scales (1,000, 1,500, 1,750 μm) in Design 4.
Fig. S42. Power at smaller permutation scales (50, 250, 500 μm) in Design 4.
Fig. S43. Power at larger permutation scales (1,000, 1,500, 1,750 μm) in Design 4.
Fig. S44. Detection power across permutation scales in Design 4.

***Simulation: Pairwise Detection Compared against Triple-Cell-Type Detection across Scales***
Fig. S45. CRAWDAD pairwise detection compared with MANGO triple-cell-type detection in Design 4.

***Distance-Decay Weight Kernels***
Fig. S46. Sensitivity to distance-decay kernel choice in Design 3.
Fig. S47. Spatial visualizations of three distance-decay kernels.

***Sensitivity and Robustness***
Fig. S48. Cell-level type I error for edge versus interior reference cells.
Fig. S49. Robustness of MANGO detection to permutation count.

***Triple-Negative Breast Cancer (MIBI-TOF)***
Fig. S50. Four example tissue sections with TLS-like lymphocyte neighborhoods.
Fig. S51. Kaplan-Meier survival curves for MANGO-identified triple-cell-type aggregations.
Fig. S52. GLUT1 protein expression in tissue region TMA30S1_R7C1.

***Mouse Brain (Deep-STARmap)***
Fig. S53. Choroid plexus epithelial cell self-aggregation.
Fig. S54. Dentate gyrus granule neuron self-aggregation.

***Empirical Verification for Ground Truth***
Fig. S55. Empirical cell-level false positive rate under null conditions.

***Survival Analysis Sensitivity***
Fig. S56. Survival analysis with Cauchy combination for p-value aggregation.
Fig. S57. Survival analysis with Simes aggregation for p-value aggregation.

***Supplementary Tables***
Table S1. Summary of alternative simulation designs for evaluating higher-order co-localization detection.
Table S2. Triple-cell-type combinations tested for association with recurrence-free survival.

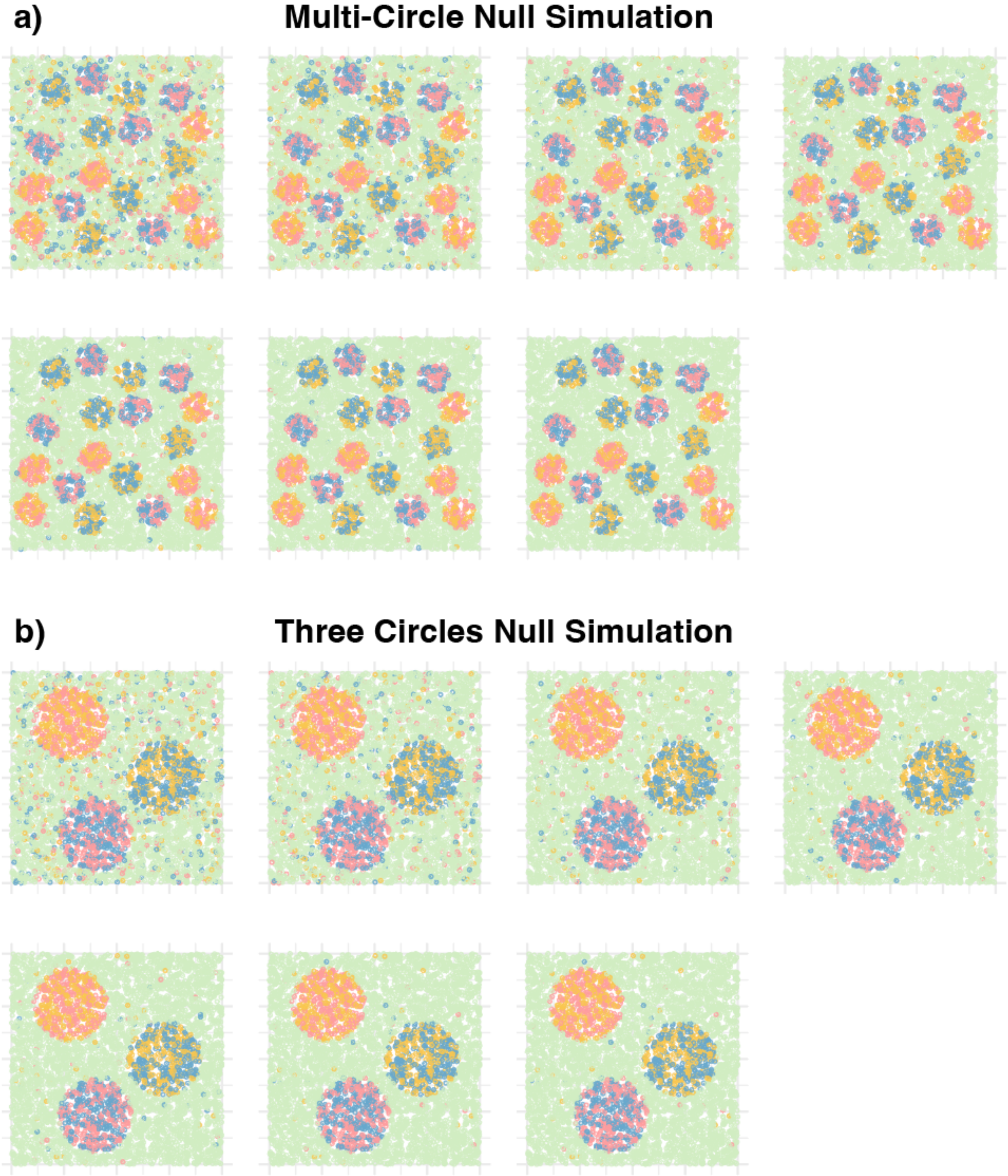



**Fig. S1. Null simulation scenario overview.** (a) Multi-circle null design: six nonoverlapping circles (radius = 150 μm) per pairwise combination (6 for AB, 6 for BC, 6 for AC) across seven background D-cell proportions (BG = 85–100%). (b) Three-circle null design: one circle (radius = 350 μm) per pairwise combination (1 for AB, 1 for BC, 1 for AC) across the same BG range. Each panel shows a representative tissue section from the 100 replicates. Cell types: A (yellow), B (blue), C (pink), D (green).

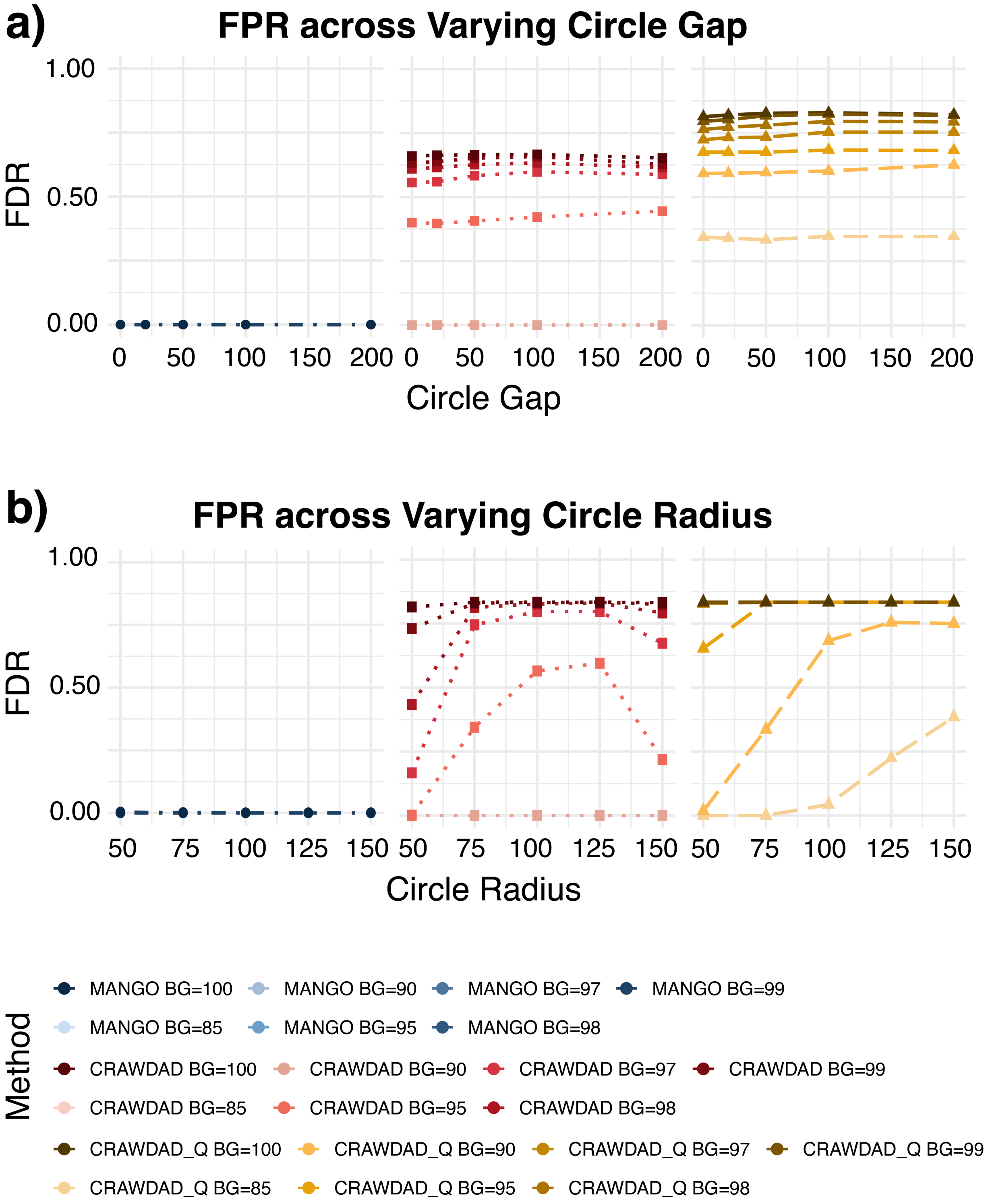

a)
FPR across Varying Circle Gap
FDR
1.00
0.50
0.00
0 50 100 150 200
0 50 100 150 200
0 50 100 150 200
Circle Gap
b)
FPR across Varying Circle Radius
FDR
1.00
0.50
0.00
50 75 100 125 150
50 75 100 125 150
50 75 100 125 150
Circle Radius
Method
MANGO BG=100
MANGO BG=90
MANGO BG=97
MANGO BG=99
MANGO BG=85
MANGO BG=95
MANGO BG=98
CRAWDAD BG=100
CRAWDAD BG=90
CRAWDAD BG=97
CRAWDAD BG=99
CRAWDAD BG=85
CRAWDAD BG=95
CRAWDAD BG=98
CRAWDAD_Q BG=100
CRAWDAD_Q BG=90
CRAWDAD_Q BG=97
CRAWDAD_Q BG=99
CRAWDAD_Q BG=85
CRAWDAD_Q BG=95
CRAWDAD_Q BG=98

**Fig. S2. Null simulation false positive rate across the full BG sweep for MANGO and CRAWDAD comparison.** (a) Three-circle null design: false positive rate versus circle gap. (b) Multi-circle null design: false positive rate versus circle radius. One panel per method (MANGO, CRAWDAD conjunction, CRAWDAD_Q merged query), each showing seven BG lines (85–100%). MANGO maintains near-zero false positive rate across all settings. For CRAWDAD, triple aggregation is inferred when all three constituent pairwise interactions are individually significant, regardless of direction. For CRAWDAD_Q, the two query types are merged into one group and tested as a single pairwise enrichment. 100 replicates per setting; $k = 35$.

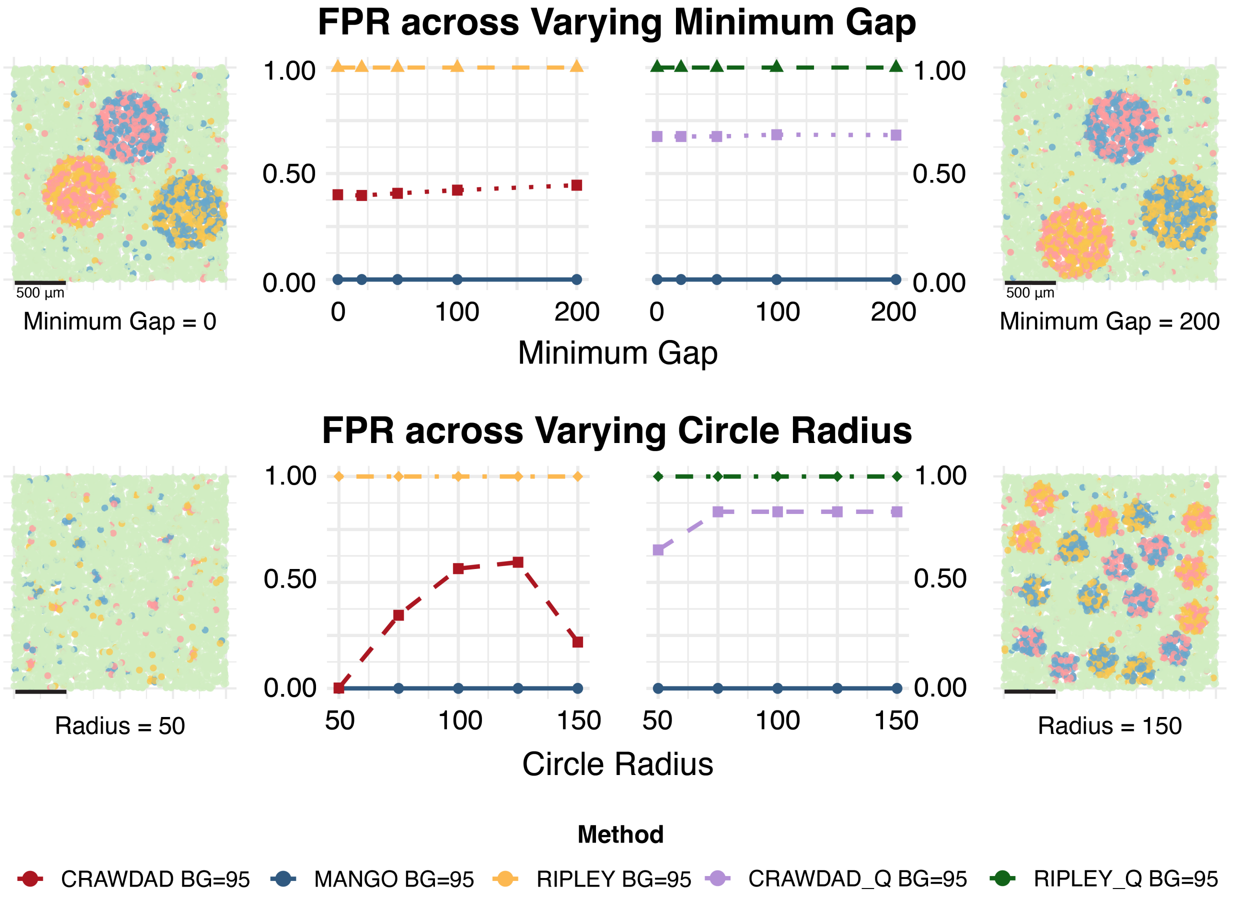



**Fig. S3. Null simulation false positive rate for MANGO and Ripley's K comparison.** False positive rate for MANGO, CRAWDAD (conjunction), Ripley's K (conjunction, RIPLEY), CRAWDAD_Q (merged query), and Ripley's K (merged query, RIPLEY_Q) at BG = 95%. Top: three-circle design, false positive rate versus minimum gap. Bottom: multi-circle design, false positive rate versus circle radius. MANGO maintains zero false positive rate. Both Ripley's K variants reach 100%. Spatial visualizations of representative null tissues shown at left and right.

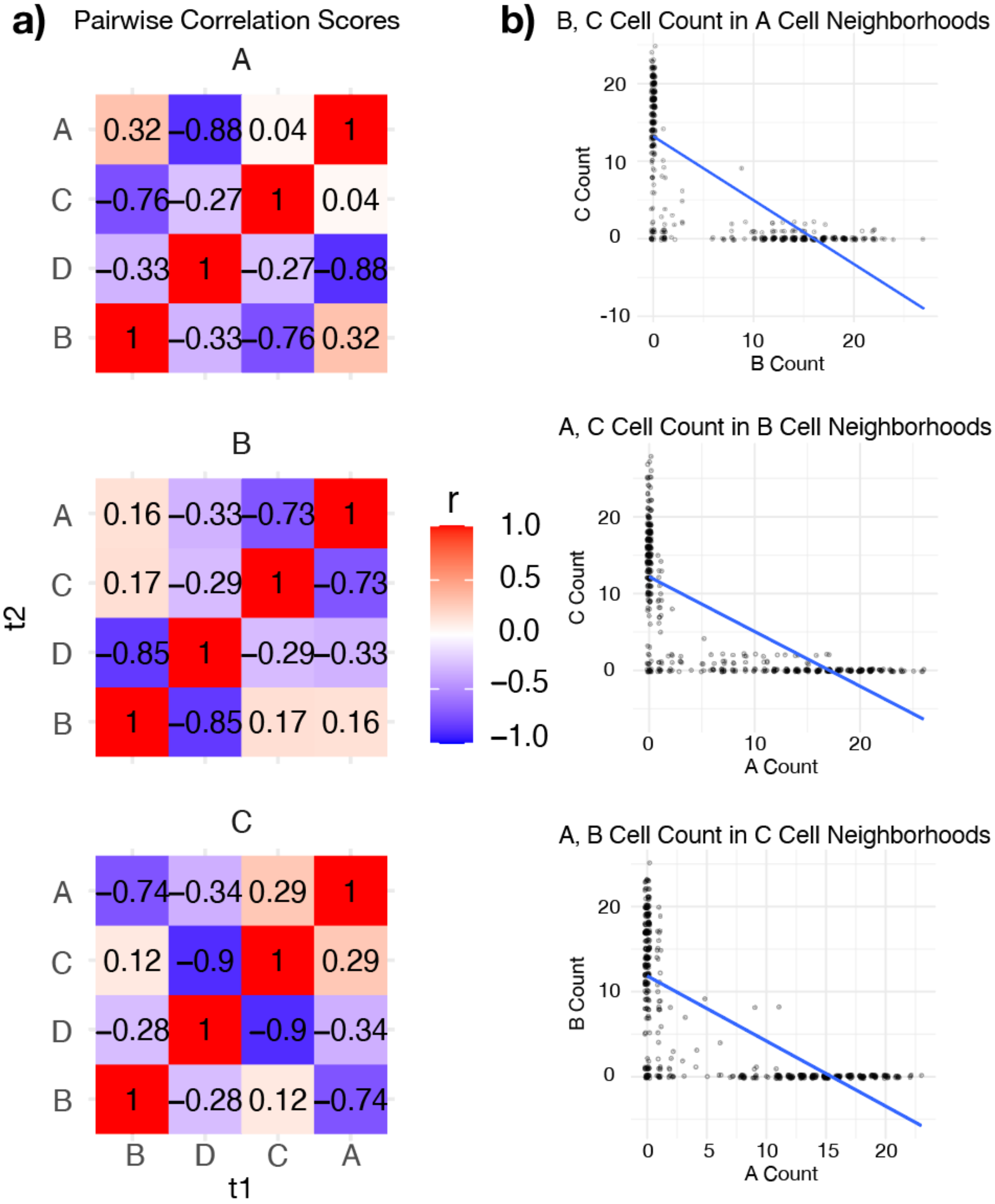



**Fig. S4. Empirical cell neighborhood composition verification of null scenarios.** A representative null tissue with three nonoverlapping circular domains (radius = 350 μm; BG = 95%). (a) Pairwise correlation heatmaps of neighbor cell-type composition ($k = 35$). Off-diagonal correlations of interest (B vs. C for A-reference, A vs. C for B-reference, A vs. B for C-reference) are near zero or negative. (b) Scatter plots of two non-reference query type counts within neighborhoods of each reference type. Each point is one reference cell; lines show OLS fits. Negative slopes confirm that pairwise-domain construction does not produce spurious triple co-occurrence.

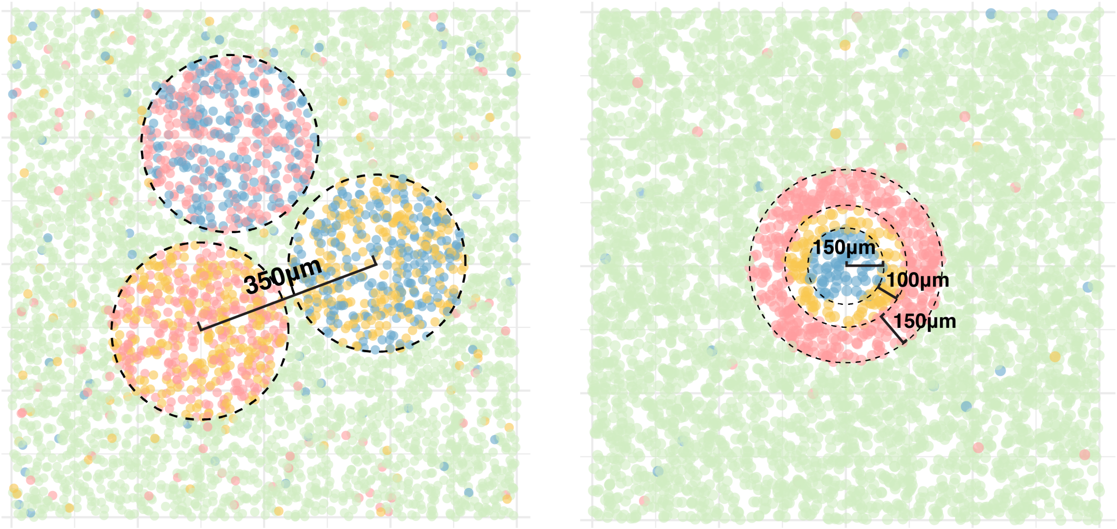


**Fig. S5. Schematic illustration of simulation designs.** Using Designs 3 and 4 as examples, inter-centroid distance and ring thickness are labeled in the diagrams.

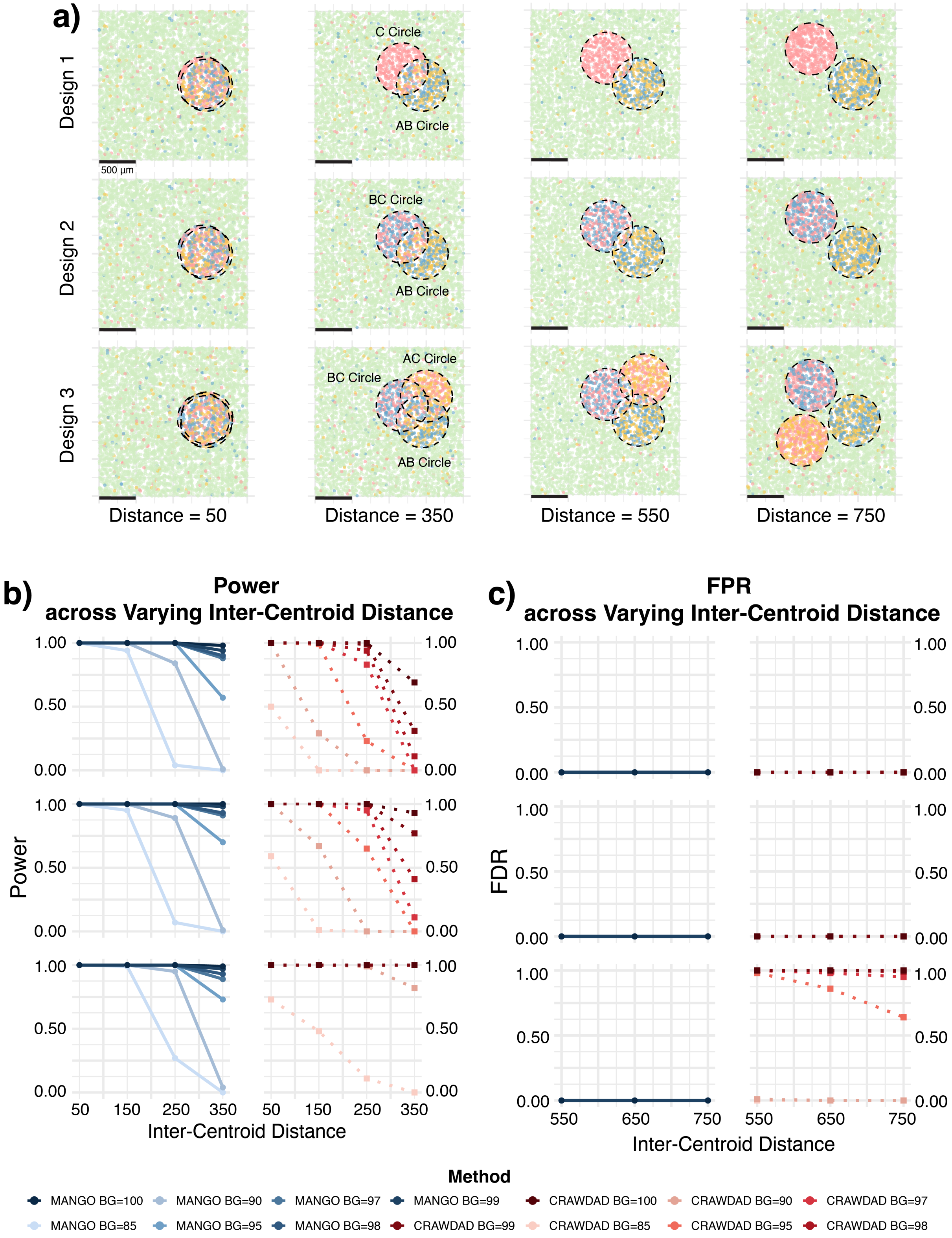

a)
Design 1
Design 2
Design 3
C Circle
AB Circle
500 µm
BC Circle
AB Circle
AC Circle
BC Circle
AB Circle
Distance = 50
Distance = 350
Distance = 550
Distance = 750
b)
Power
across Varying Inter-Centroid Distance
Power
1.00
0.50
0.00
1.00
0.50
0.00
1.00
0.50
0.00
50 150 250 350
50 150 250 350
Inter-Centroid Distance
c)
FPR
across Varying Inter-Centroid Distance
FDR
1.00
0.50
0.00
1.00
0.50
0.00
1.00
0.50
0.00
550 650 750
550 650 750
Inter-Centroid Distance
Method
MANGO BG=100
MANGO BG=90
MANGO BG=97
MANGO BG=99
CRAWDAD BG=100
CRAWDAD BG=90
CRAWDAD BG=97
MANGO BG=85
MANGO BG=95
MANGO BG=98
CRAWDAD BG=99
CRAWDAD BG=85
CRAWDAD BG=95
CRAWDAD BG=98

**Fig. S6. Power and false positive rate across the full BG sweep in circular alternative simulation designs (Designs 1–3).** (a) Spatial visualizations of the three circle designs across four inter-centroid distances (50, 350, 550, 750 μm). Columns: inter-centroid distance. Rows: simulation design — Design 1 (AB circle, one pairwise combination overlaps with the C circle), Design 2 (AB and BC circles overlap), Design 3 (AB, AC, and BC circles all overlap). At small distances, domains overlap and triple co-localization is present; at large distances, domains are separated. (b) Power across inter-centroid distances 50–350 μm, where domains overlap and triple co-localization exists. Left column: MANGO (blue). Right column: CRAWDAD conjunction (red). Rows correspond to the three designs in (a). Each line represents one BG level (85–100%). (c) False positive rate across inter-centroid distances 550–750 μm, where domains are separated and no triple co-localization exists. Layout as in (b). MANGO maintains near-zero false positive rate across all designs and BG levels. CRAWDAD shows elevated false positive rates, particularly for Design 3 where all three pairwise interactions are individually present. Intermediate distance (450 μm) is omitted due to ambiguous ground truth. 100 replicates per setting; $k = 35$; tissue-level significance assessed using the permutation test with log-transformed test statistic (Eq. 6) and Bonferroni correction at $\alpha = 0.05$.

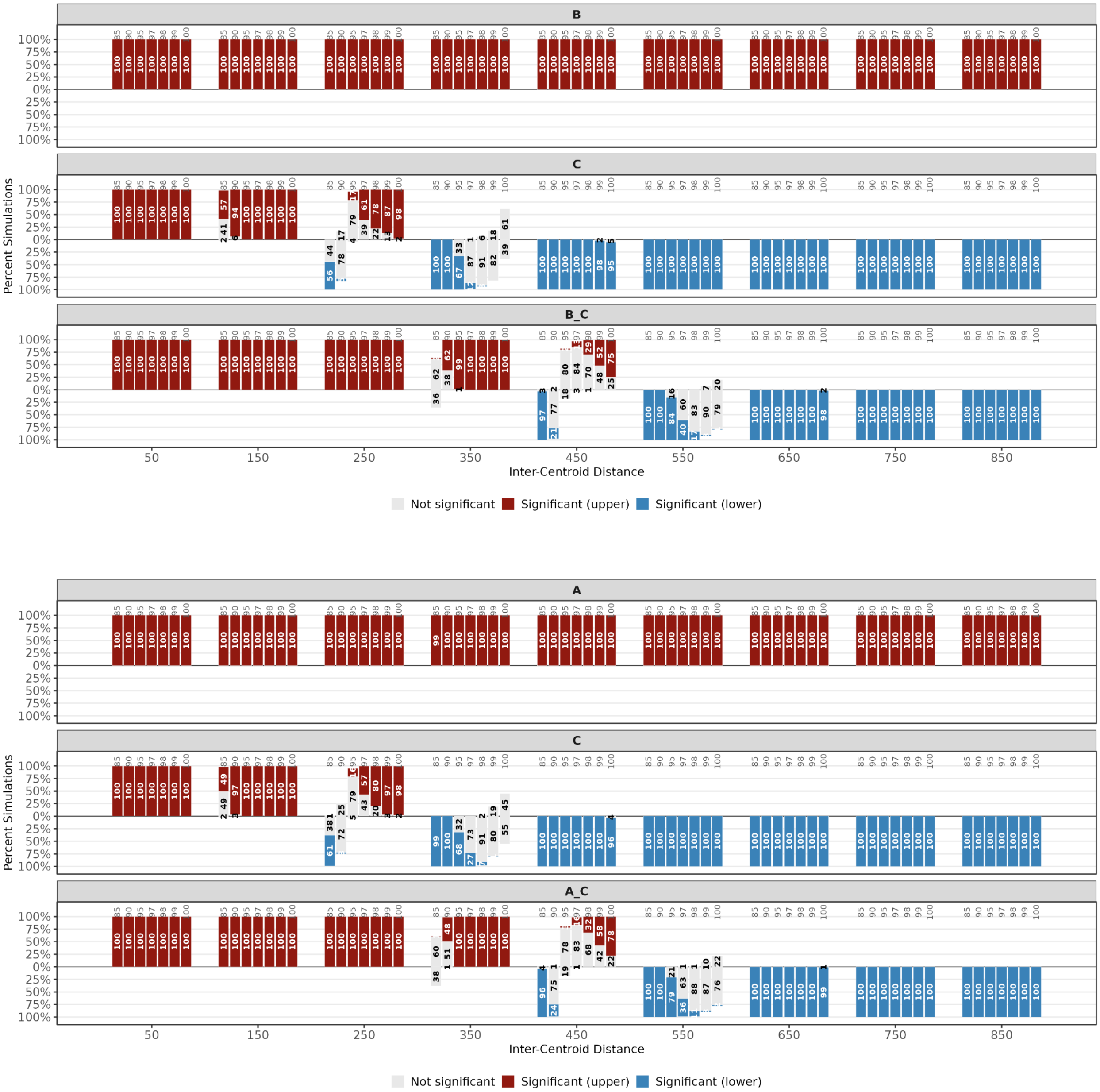


**Fig. S7. MANGO tissue-level permutation results in Design 1 (k = 15; log-transformed test statistic).** Each bar shows the proportion of 100 replicates classified as significant aggregation (red), significant repulsion (blue), or not significant (gray). Seven bars per sub-panel correspond to BG = 85–100%. Results are shown for two reference cell types. For reference cell A (top): sub-panels show pairwise enrichment of query type B, pairwise enrichment of query type C, and their joint enrichment (B_C). For reference cell B (bottom): sub-panels show pairwise enrichment of query type A, pairwise enrichment of query type C, and their joint enrichment (A_C). Tissue-level significance assessed using the two-sided permutation p-value with Bonferroni correction at $\alpha = 0.05$. Design 1: two circles, one containing an A–B mixture and one containing C cells only. Inter-centroid distances 50–850 μm; BG = 85–100%. MANGO detects significant aggregation of query types around each reference type at small inter-centroid distances and significant repulsion at large distances, consistent with the designed ground truth.

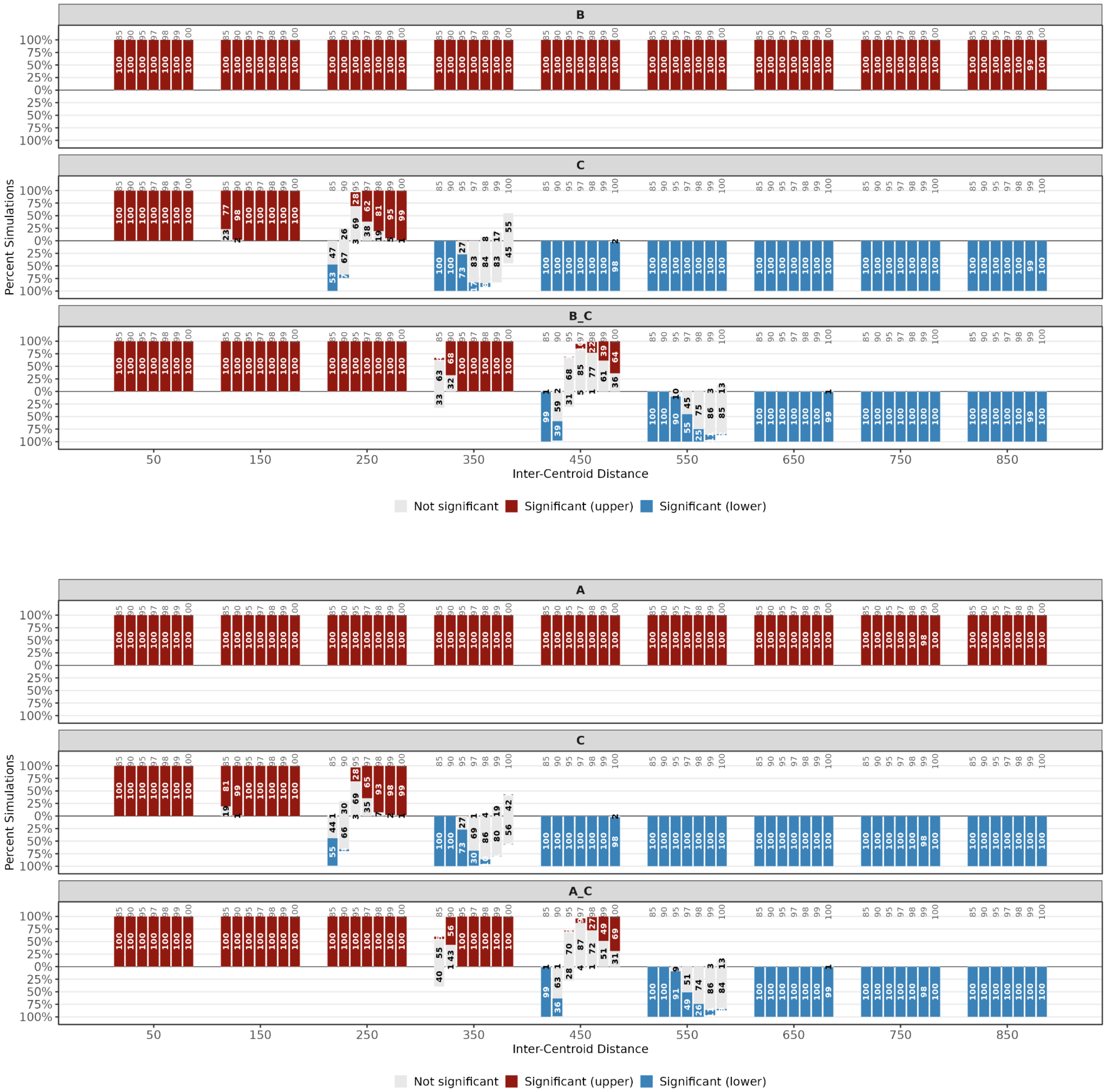


**Fig. S8. MANGO tissue-level permutation results in Design 1 (k = 35; log-transformed test statistic).** Each bar shows the proportion of 100 replicates classified as significant aggregation (red), significant repulsion (blue), or not significant (gray). Seven bars per sub-panel correspond to BG = 85–100%. Results are shown for two reference cell types. For reference cell A (top): sub-panels show pairwise enrichment of query type B, pairwise enrichment of query type C, and their joint enrichment (B_C). For reference cell B (bottom): sub-panels show pairwise enrichment of query type A, pairwise enrichment of query type C, and their joint enrichment (A_C). Tissue-level significance assessed using the two-sided permutation p-value with Bonferroni correction at $\alpha = 0.05$. Design 1: two circles, one containing an A–B mixture and one containing C cells only. Inter-centroid distances 50–850 μm; BG = 85–100%.

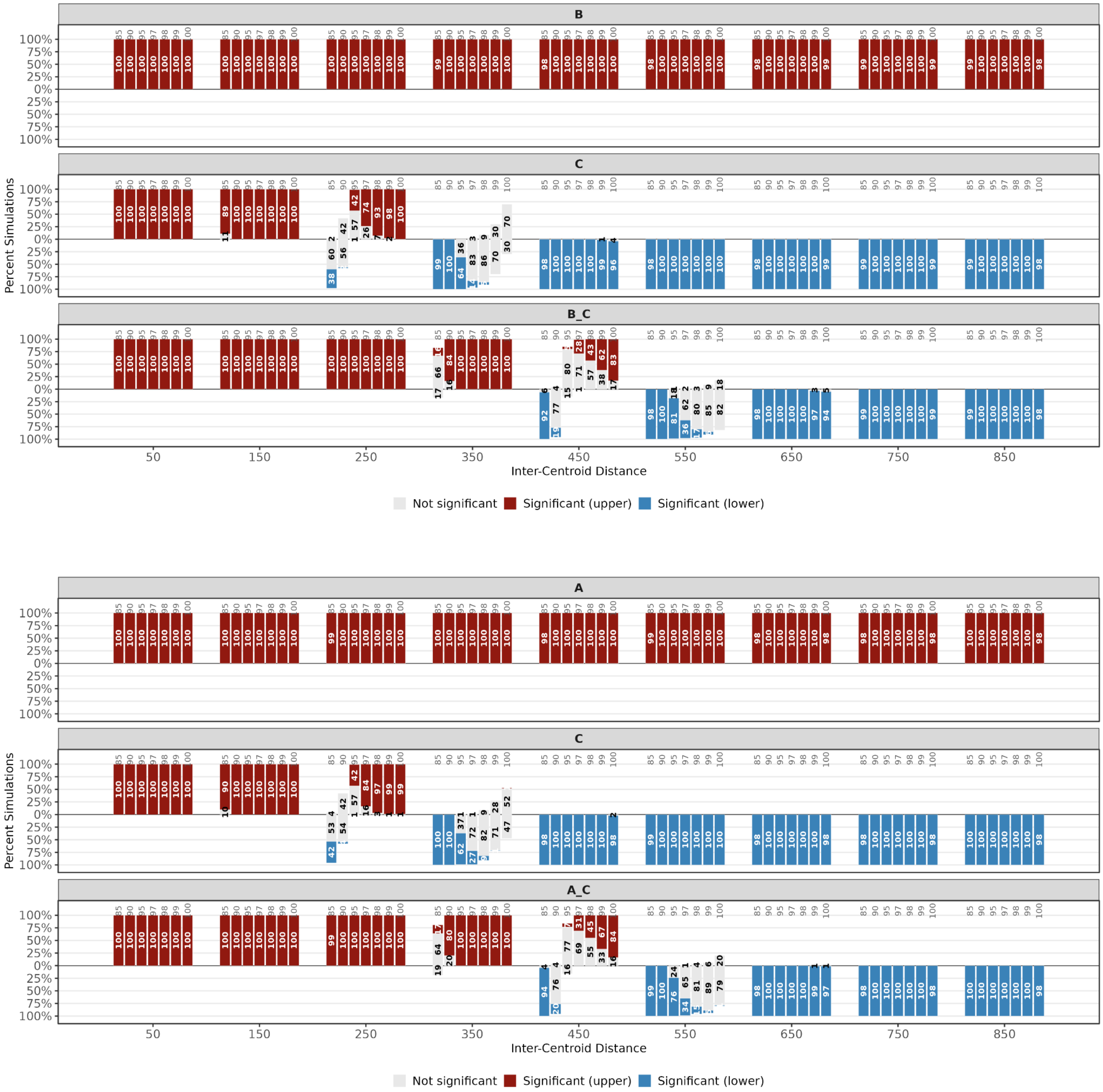


**Fig. S9. MANGO tissue-level permutation results in Design 1 (k = 55; log-transformed test statistic).** Each bar shows the proportion of 100 replicates classified as significant aggregation (red), significant repulsion (blue), or not significant (gray). Seven bars per sub-panel correspond to BG = 85–100%. Results are shown for two reference cell types. For reference cell A (top): sub-panels show pairwise enrichment of query type B, pairwise enrichment of query type C, and their joint enrichment (B_C). For reference cell B (bottom): sub-panels show pairwise enrichment of query type A, pairwise enrichment of query type C, and their joint enrichment (A_C). Tissue-level significance assessed using the two-sided permutation p-value with Bonferroni correction at $\alpha = 0.05$. Design 1: two circles, one containing an A–B mixture and one containing C cells only. Inter-centroid distances 50–850 μm; BG = 85–100%.

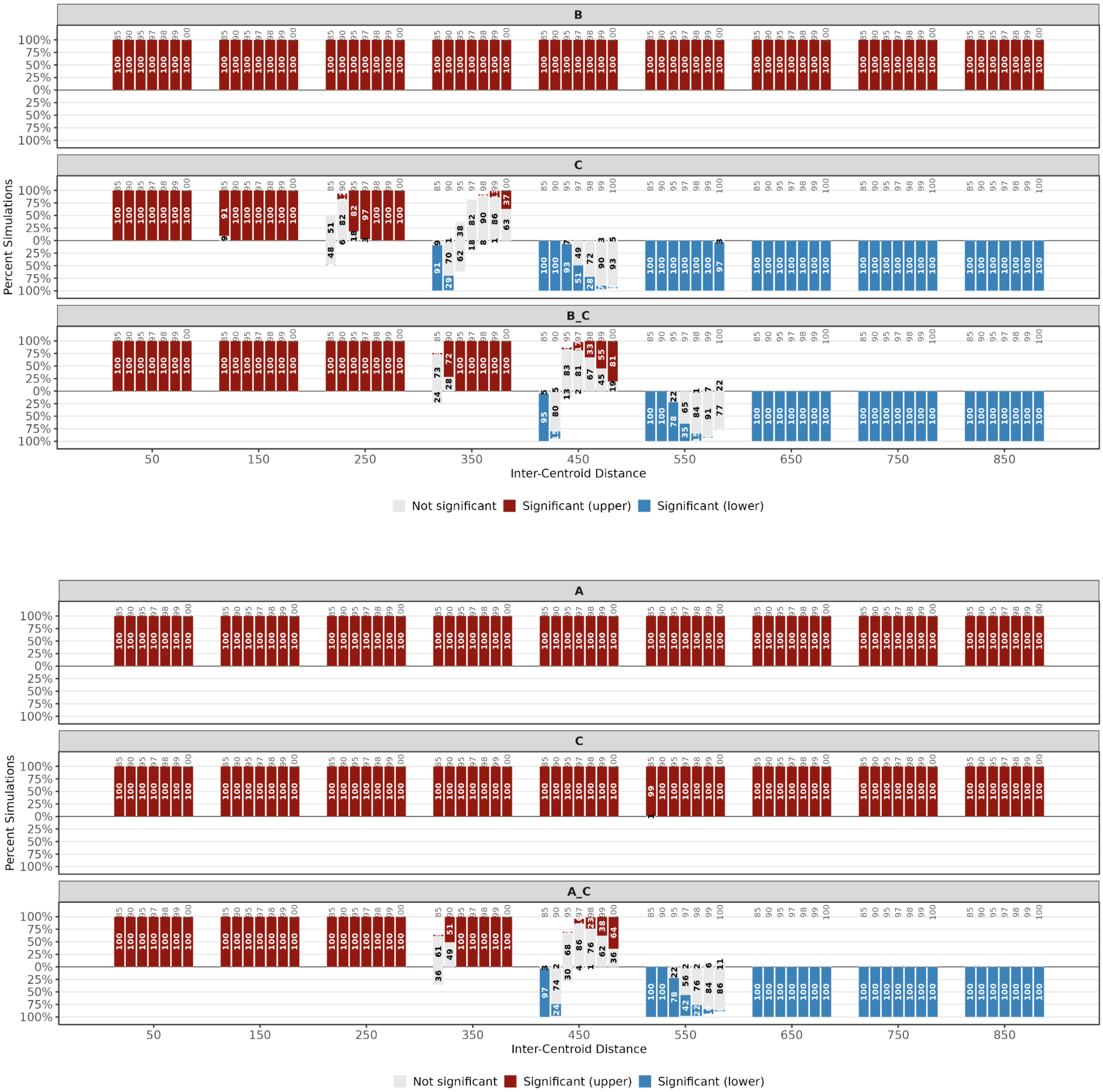


**Fig. S10. MANGO tissue-level permutation results in Design 2 (k = 15; log-transformed test statistic).** Each bar shows the proportion of 100 replicates classified as significant aggregation (red), significant repulsion (blue), or not significant (gray). Seven bars per sub-panel correspond to BG = 85–100%. Results are shown for two reference cell types. For reference cell A (top): sub-panels show pairwise enrichment of query type B, pairwise enrichment of query type C, and their joint enrichment (B_C). For reference cell B (bottom): sub-panels show pairwise enrichment of query type A, pairwise enrichment of query type C, and their joint enrichment (A_C). Tissue-level significance assessed using the two-sided permutation p-value with Bonferroni correction at $\alpha = 0.05$. Design 2: two circles, one containing an A–B mixture and one containing a B–C mixture. Inter-centroid distances 50–850 μm; BG = 85–100%.

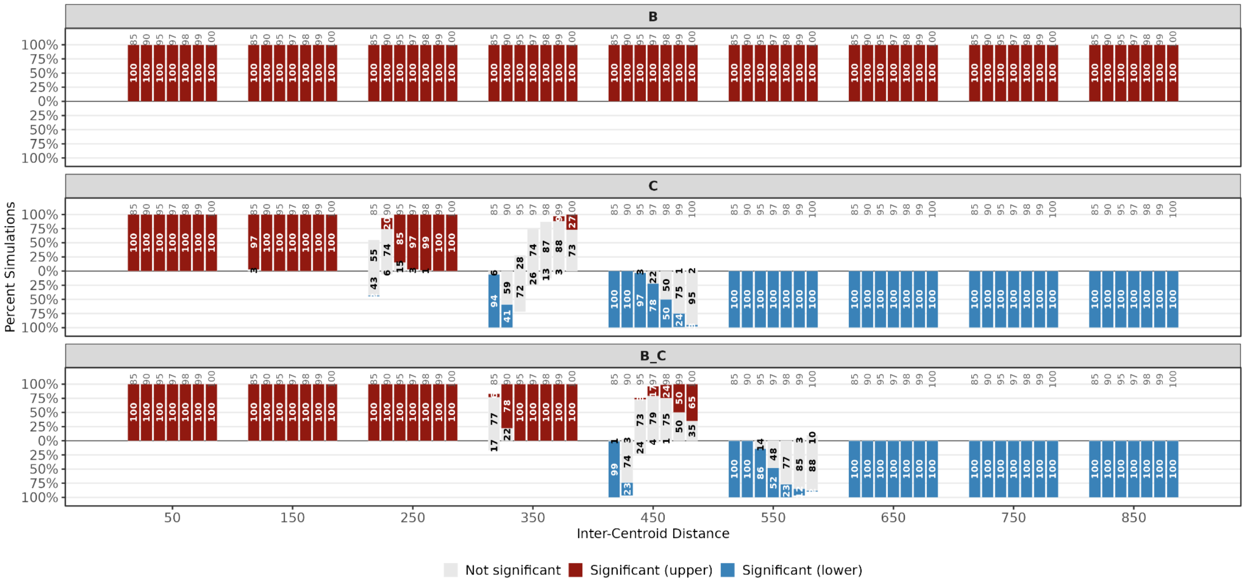


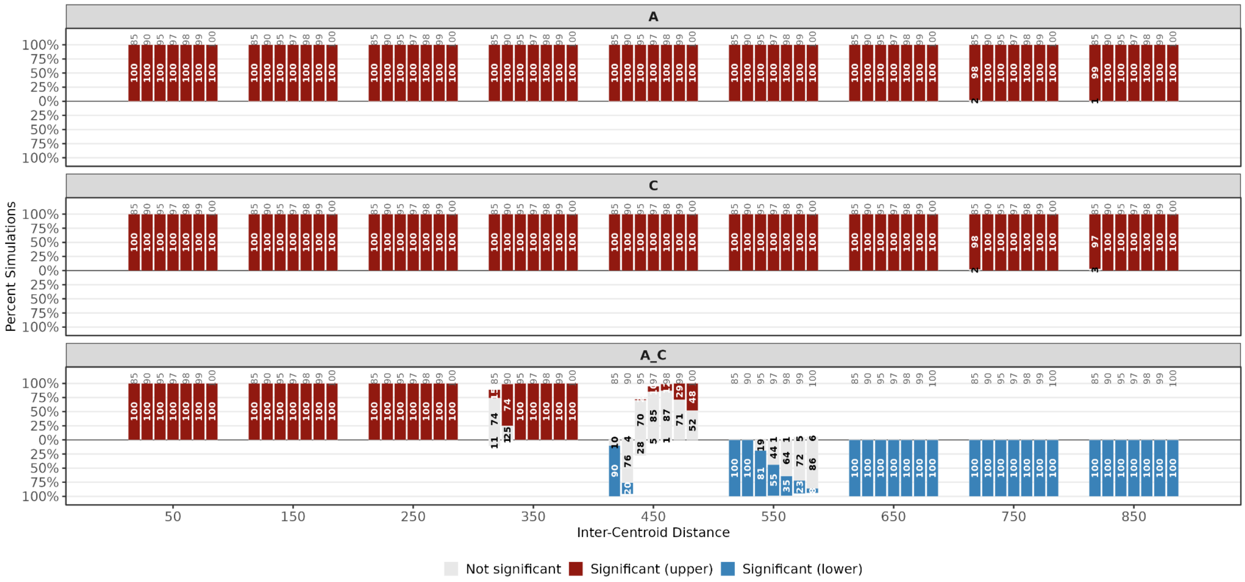


**Fig. S11. MANGO tissue-level permutation results in Design 2 (k = 35; log-transformed test statistic).** Each bar shows the proportion of 100 replicates classified as significant aggregation (red), significant repulsion (blue), or not significant (gray). Seven bars per sub-panel correspond to BG = 85–100%. Results are shown for two reference cell types. For reference cell A (top): sub-panels show pairwise enrichment of query type B, pairwise enrichment of query type C, and their joint enrichment (B_C). For reference cell B (bottom): sub-panels show pairwise enrichment of query type A, pairwise enrichment of query type C, and their joint enrichment (A_C). Tissue-level significance assessed using the two-sided permutation p-value with Bonferroni correction at $\alpha = 0.05$. Design 2: two circles, one containing an A–B mixture and one containing a B–C mixture. Inter-centroid distances 50–850 μm; BG = 85–100%.

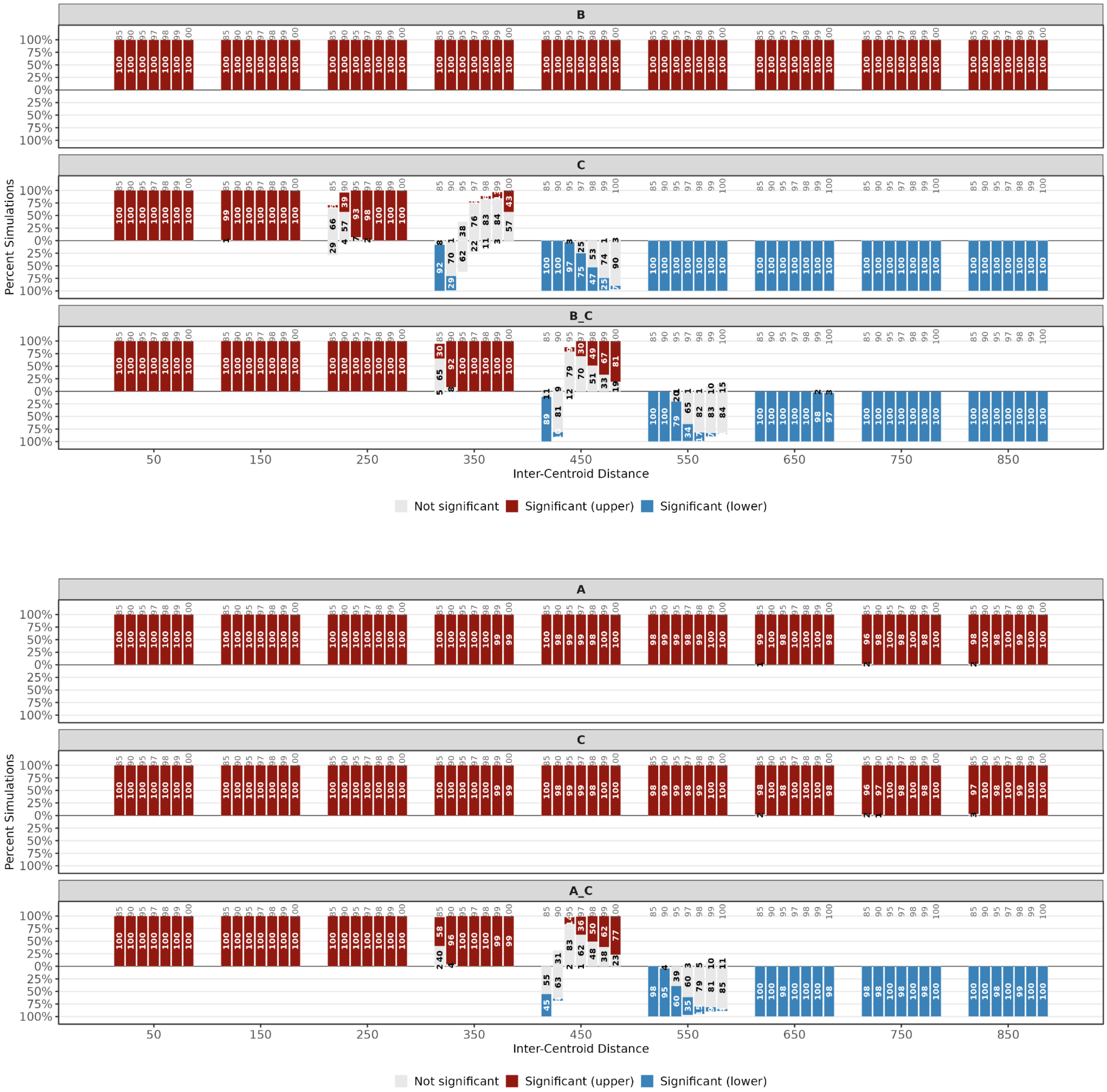


**Fig. S12. MANGO tissue-level permutation results in Design 2 (k = 55; log-transformed test statistic).** Each bar shows the proportion of 100 replicates classified as significant aggregation (red), significant repulsion (blue), or not significant (gray). Seven bars per sub-panel correspond to BG = 85–100%. Results are shown for two reference cell types. For reference cell A (top): sub-panels show pairwise enrichment of query type B, pairwise enrichment of query type C, and their joint enrichment (B_C). For reference cell B (bottom): sub-panels show pairwise enrichment of query type A, pairwise enrichment of query type C, and their joint enrichment (A_C). Tissue-level significance assessed using the two-sided permutation p-value with Bonferroni correction at $\alpha = 0.05$. Design 2: two circles, one containing an A–B mixture and one containing a B–C mixture. Inter-centroid distances 50–850 μm; BG = 85–100%.

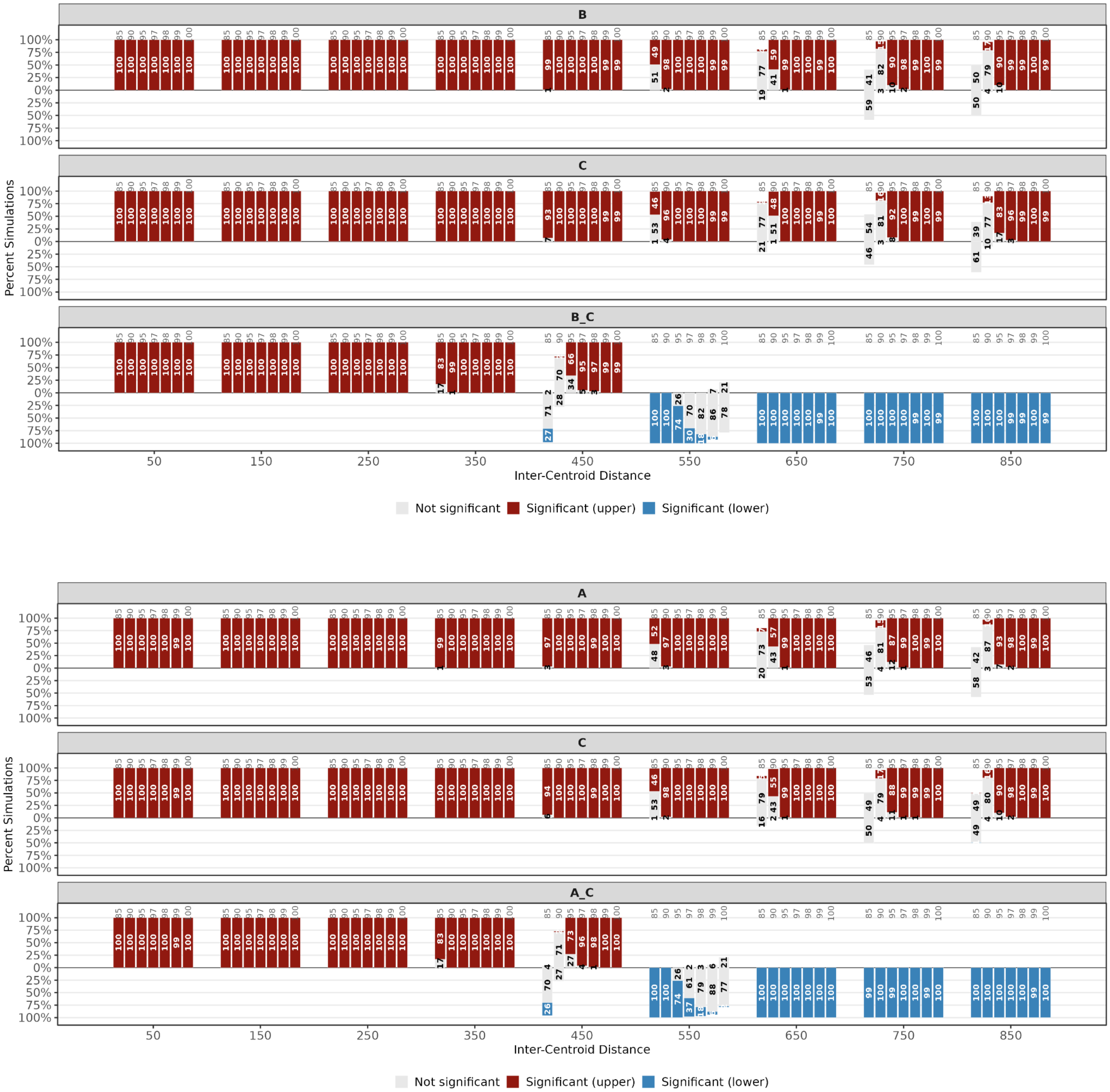


**Fig. S13. MANGO tissue-level permutation results in Design 3 (k = 15; log-transformed test statistic).** Each bar shows the proportion of 100 replicates classified as significant aggregation (red), significant repulsion (blue), or not significant (gray). Seven bars per sub-panel correspond to BG = 85–100%. Results are shown for two reference cell types. For reference cell A (top): sub-panels show pairwise enrichment of query type B, pairwise enrichment of query type C, and their joint enrichment (B_C). For reference cell B (bottom): sub-panels show pairwise enrichment of query type A, pairwise enrichment of query type C, and their joint enrichment (A_C). Tissue-level significance assessed using the two-sided permutation p-value with Bonferroni correction at $\alpha = 0.05$. Design 3: three circles, each containing a 50:50 mixture of two cell types (A–B, B–C, A–C). Inter-centroid distances 50–850 μm; BG = 85–100%.

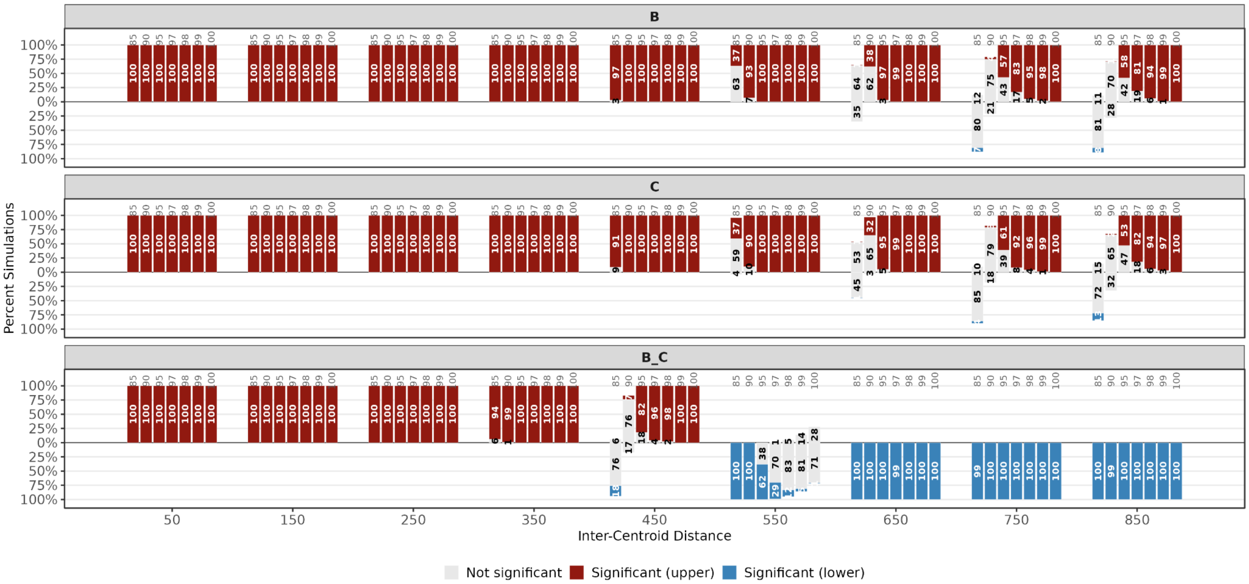


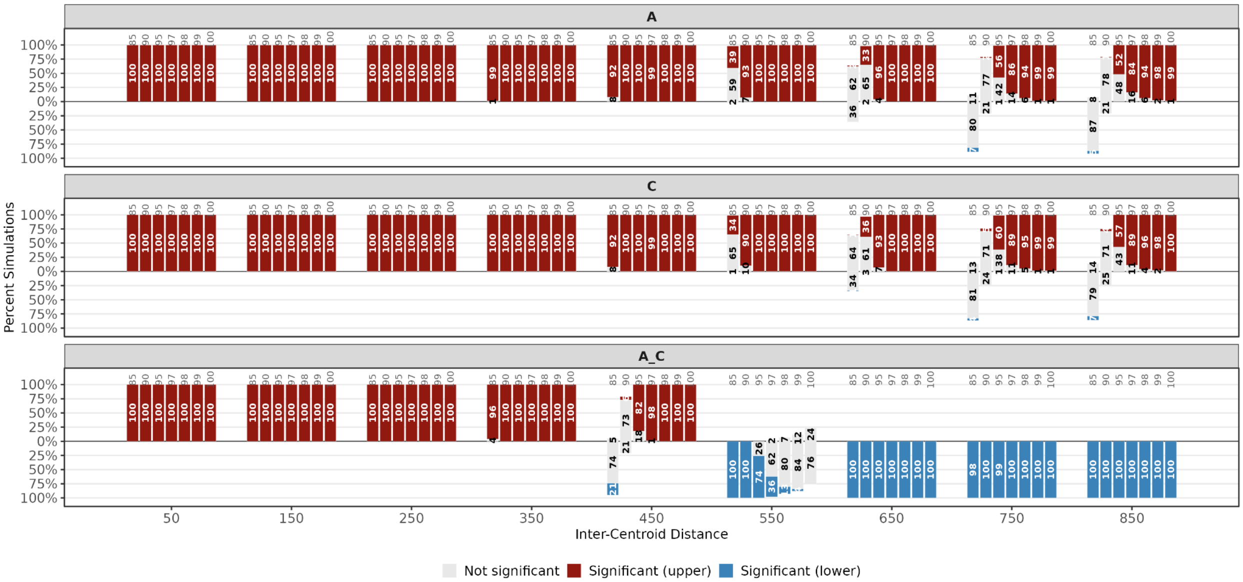


**Fig. S14. MANGO tissue-level permutation results in Design 3 (k = 35; log-transformed test statistic).** Each bar shows the proportion of 100 replicates classified as significant aggregation (red), significant repulsion (blue), or not significant (gray). Seven bars per sub-panel correspond to BG = 85–100%. Results are shown for two reference cell types. For reference cell A (top): sub-panels show pairwise enrichment of query type B, pairwise enrichment of query type C, and their joint enrichment (B_C). For reference cell B (bottom): sub-panels show pairwise enrichment of query type A, pairwise enrichment of query type C, and their joint enrichment (A_C). Tissue-level significance assessed using the two-sided permutation p-value with Bonferroni correction at $\alpha = 0.05$. Design 3: three circles, each containing a 50:50 mixture of two cell types (A–B, B–C, A–C). Inter-centroid distances 50–850 μm; BG = 85–100%.

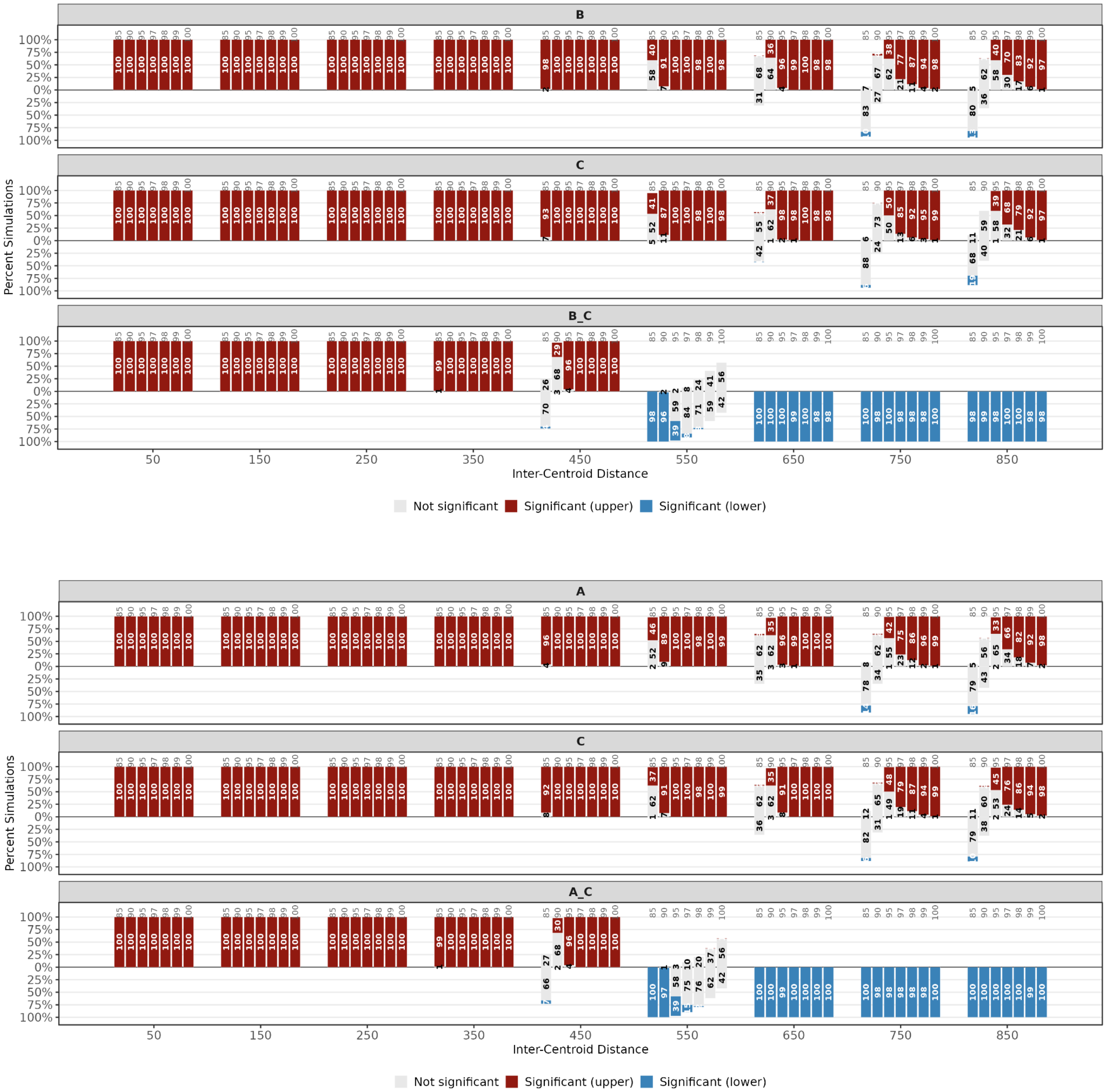


**Fig. S15. MANGO tissue-level permutation results in Design 3 (k = 55; log-transformed test statistic).** Each bar shows the proportion of 100 replicates classified as significant aggregation (red), significant repulsion (blue), or not significant (gray). Seven bars per sub-panel correspond to BG = 85–100%. Results are shown for two reference cell types. For reference cell A (top): sub-panels show pairwise enrichment of query type B, pairwise enrichment of query type C, and their joint enrichment (B_C). For reference cell B (bottom): sub-panels show pairwise enrichment of query type A, pairwise enrichment of query type C, and their joint enrichment (A_C). Tissue-level significance assessed using the two-sided permutation p-value with Bonferroni correction at $\alpha = 0.05$. Design 3: three circles, each containing a 50:50 mixture of two cell types (A–B, B–C, A–C). Inter-centroid distances 50–850 μm; BG = 85–100%.

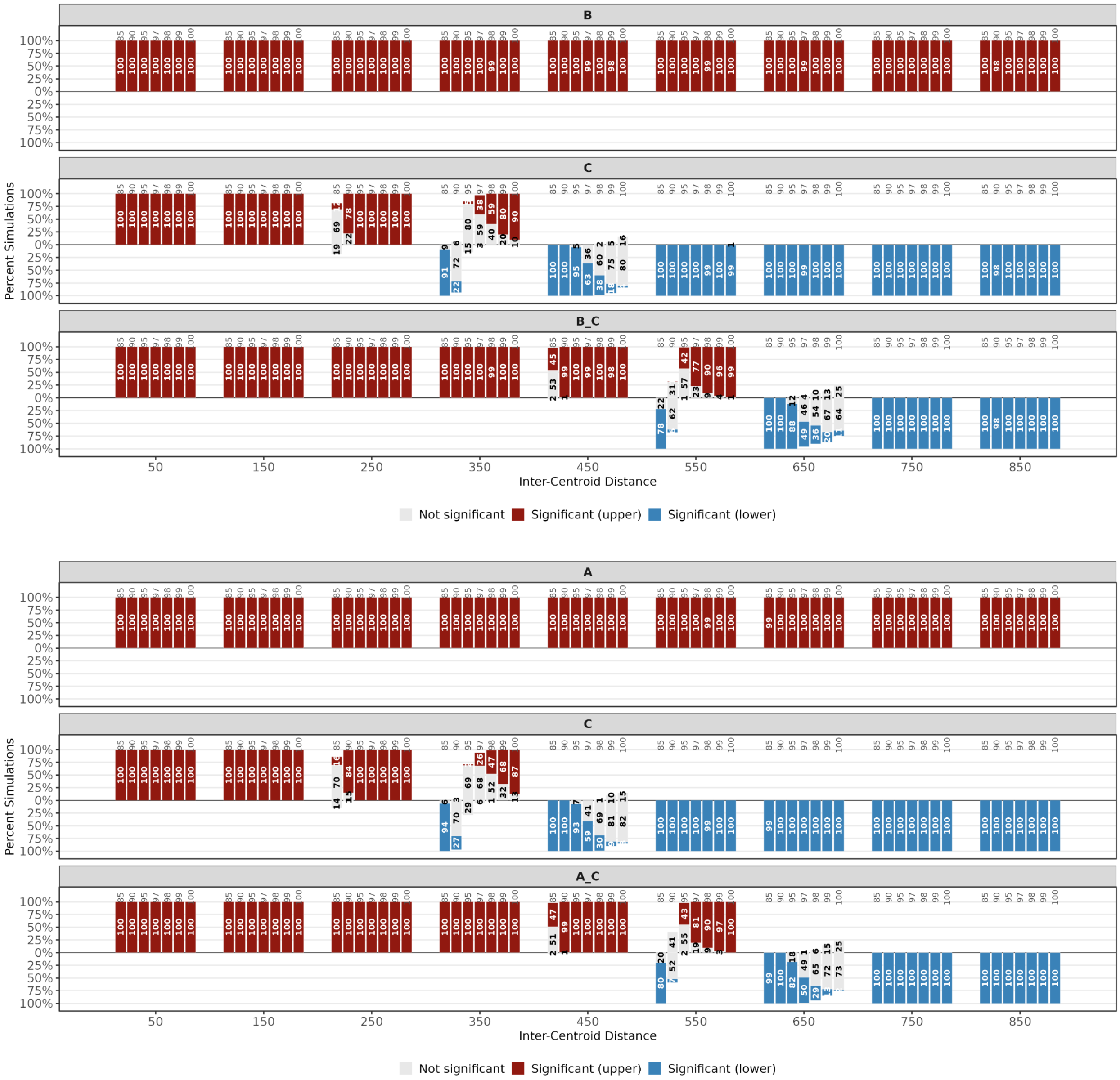


**Fig. S16. MANGO tissue-level permutation results in Design 1 (k = 15; untransformed test statistic).** Each bar shows the proportion of 100 replicates classified as significant aggregation (red), significant repulsion (blue), or not significant (gray). Seven bars per sub-panel correspond to BG = 85–100%. Results are shown for two reference cell types. For reference cell A (top): sub-panels show pairwise enrichment of query type B, pairwise enrichment of query type C, and their joint enrichment (B_C). For reference cell B (bottom): sub-panels show pairwise enrichment of query type A, pairwise enrichment of query type C, and their joint enrichment (A_C). Tissue-level significance assessed using the two-sided permutation p-value with Bonferroni correction at $\alpha = 0.05$. Design 1: two circles, one containing an A–B mixture and one containing C cells only. Inter-centroid distances 50–850 μm; BG = 85–100%. MANGO detects significant aggregation of query types around each reference type at small inter-centroid distances and significant repulsion at large distances, consistent with the designed ground truth. The untransformed statistics show broadly similar trends as those of the transformed statistics, demonstrating robustness to the choice of transformation. Their detection rates differ at intermediate inter-centroid distances, where triple-cell-type aggregation is less clearly defined.

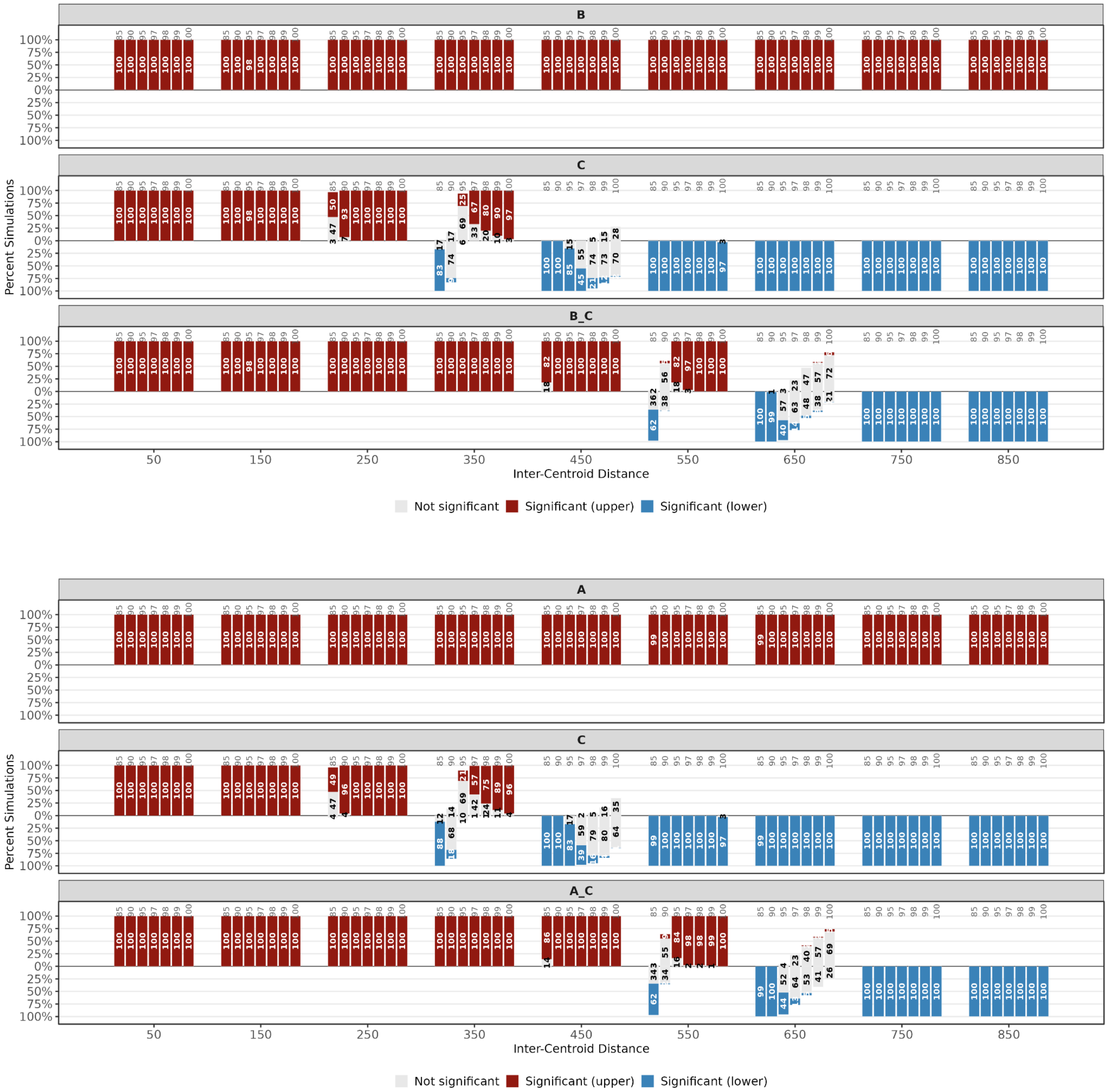


**Fig. S17. MANGO tissue-level permutation results in Design 1 (k = 35; untransformed test statistic).** Each bar shows the proportion of 100 replicates classified as significant aggregation (red), significant repulsion (blue), or not significant (gray). Seven bars per sub-panel correspond to BG = 85–100%. Results are shown for two reference cell types. For reference cell A (top): sub-panels show pairwise enrichment of query type B, pairwise enrichment of query type C, and their joint enrichment (B_C). For reference cell B (bottom): sub-panels show pairwise enrichment of query type A, pairwise enrichment of query type C, and their joint enrichment (A_C). Tissue-level significance assessed using the two-sided permutation p-value with Bonferroni correction at $\alpha = 0.05$. Design 1: two circles, one containing an A–B mixture and one containing C cells only. Inter-centroid distances 50–850 μm; BG = 85–100%.

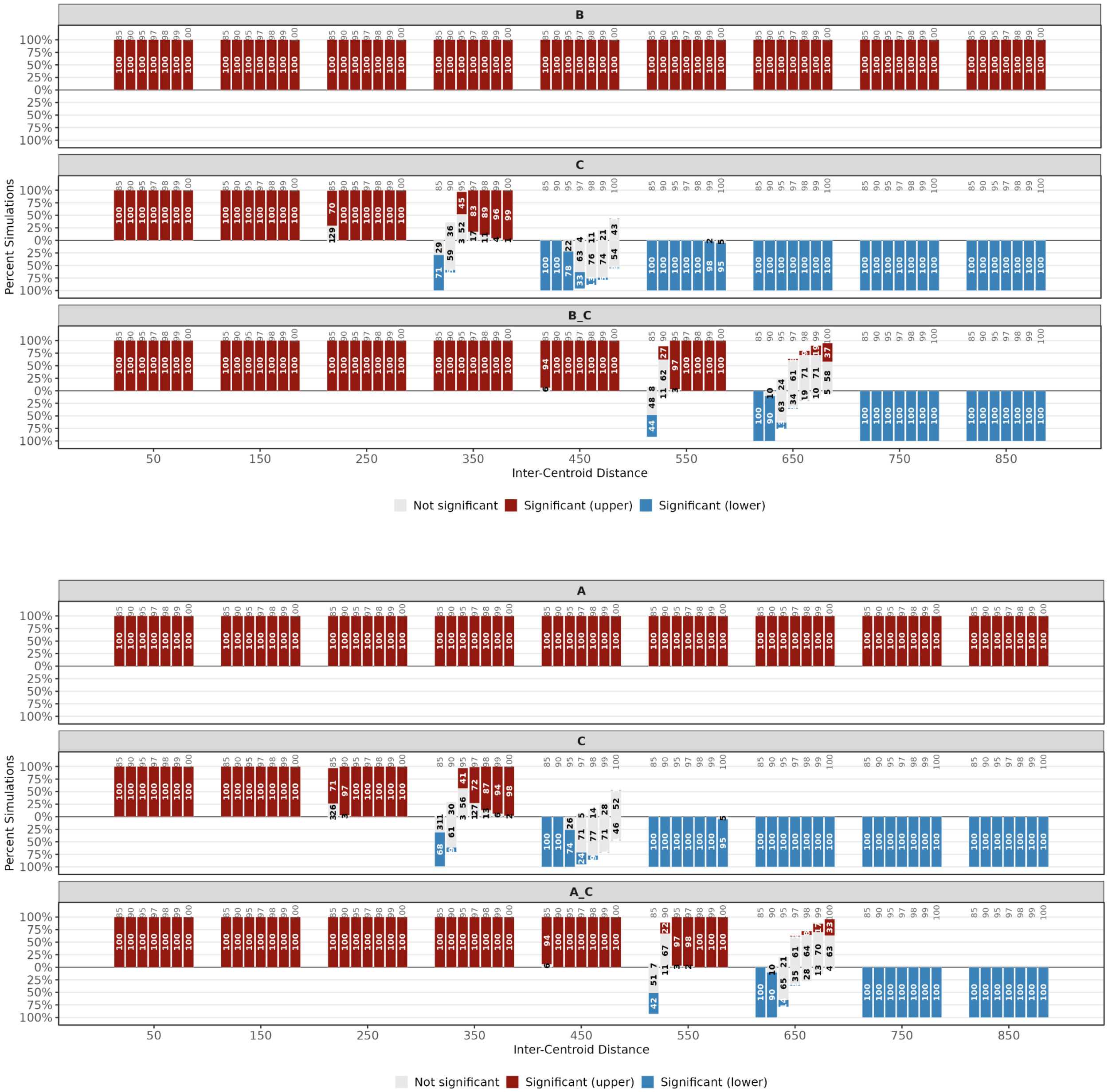


**Fig. S18. MANGO tissue-level permutation results in Design 1 (k = 55; untransformed test statistic).** Each bar shows the proportion of 100 replicates classified as significant aggregation (red), significant repulsion (blue), or not significant (gray). Seven bars per sub-panel correspond to BG = 85–100%. Results are shown for two reference cell types. For reference cell A (top): sub-panels show pairwise enrichment of query type B, pairwise enrichment of query type C, and their joint enrichment (B_C). For reference cell B (bottom): sub-panels show pairwise enrichment of query type A, pairwise enrichment of query type C, and their joint enrichment (A_C). Tissue-level significance assessed using the two-sided permutation p-value with Bonferroni correction at $\alpha = 0.05$. Design 1: two circles, one containing an A–B mixture and one containing C cells only. Inter-centroid distances 50–850 μm; BG = 85–100%.

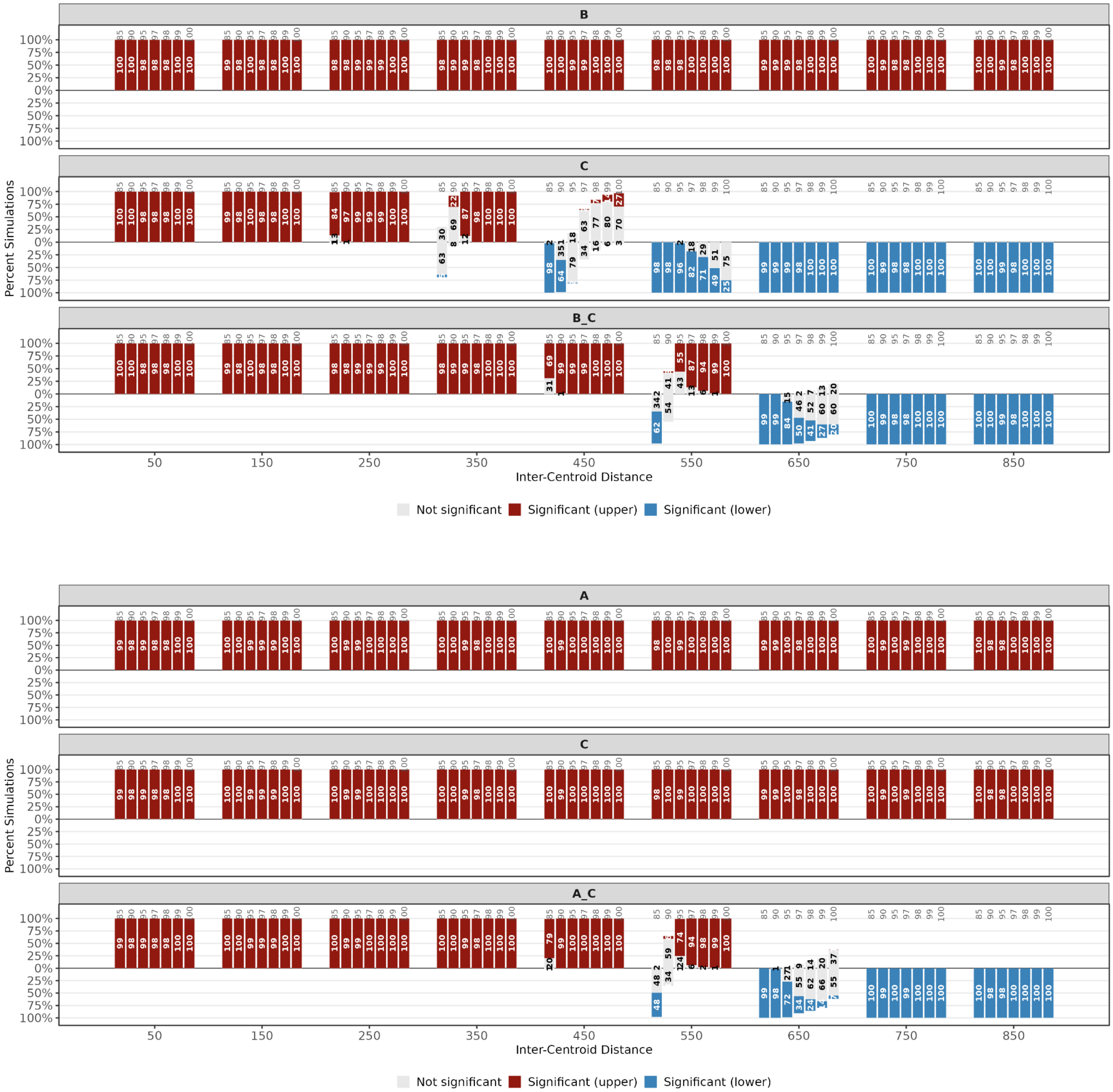


**Fig. S19. MANGO tissue-level permutation results in Design 2 (k = 15; untransformed test statistic).** Each bar shows the proportion of 100 replicates classified as significant aggregation (red), significant repulsion (blue), or not significant (gray). Seven bars per sub-panel correspond to BG = 85–100%. Results are shown for two reference cell types. For reference cell A (top): sub-panels show pairwise enrichment of query type B, pairwise enrichment of query type C, and their joint enrichment (B_C). For reference cell B (bottom): sub-panels show pairwise enrichment of query type A, pairwise enrichment of query type C, and their joint enrichment (A_C). Tissue-level significance assessed using the two-sided permutation p-value with Bonferroni correction at $\alpha = 0.05$. Design 2: two circles, one containing an A–B mixture and one containing a B–C mixture. Inter-centroid distances 50–850 μm; BG = 85–100%.

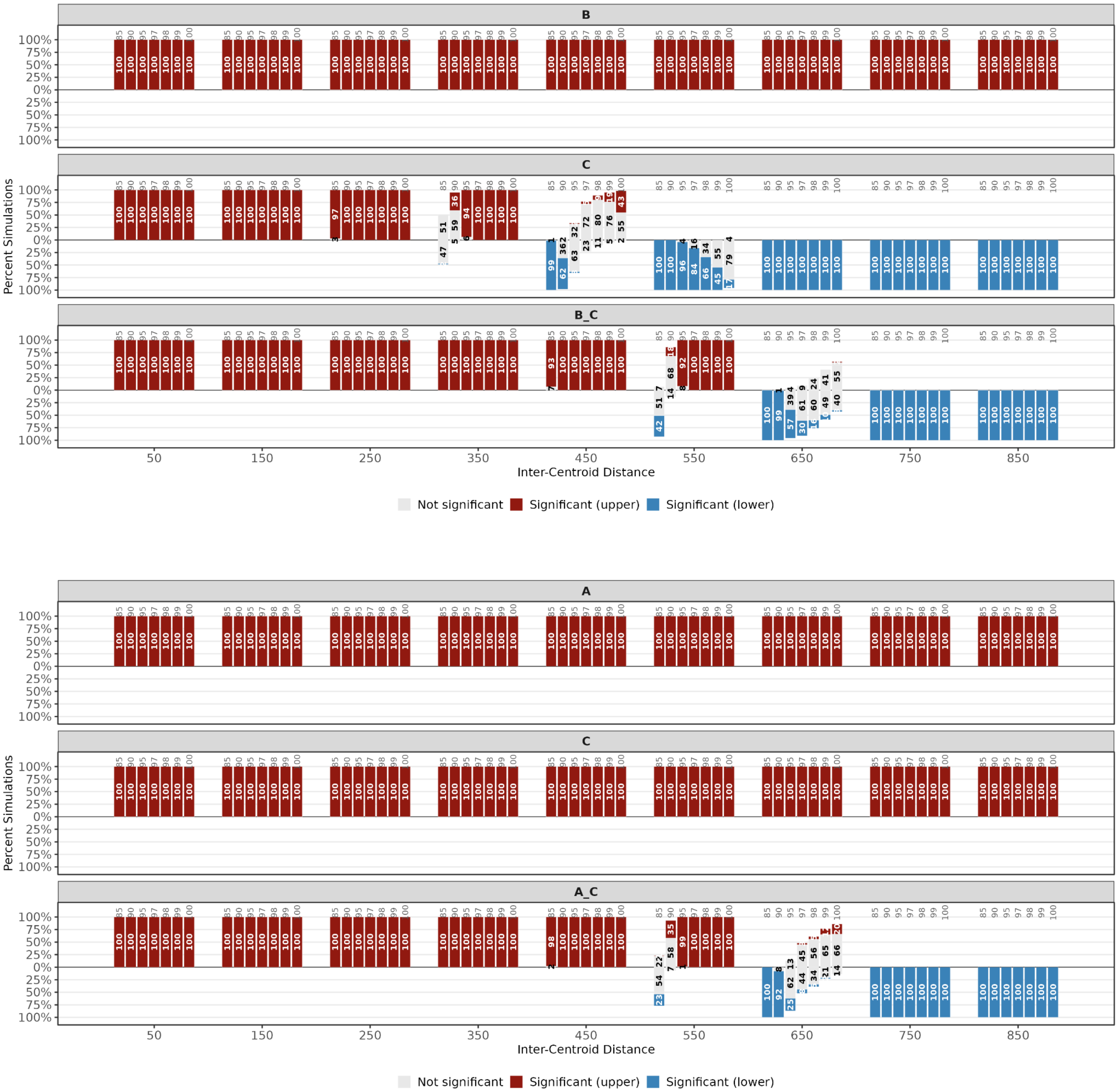


**Fig. S20. MANGO tissue-level permutation results in Design 2 (k = 35; untransformed test statistic).** Each bar shows the proportion of 100 replicates classified as significant aggregation (red), significant repulsion (blue), or not significant (gray). Seven bars per sub-panel correspond to BG = 85–100%. Results are shown for two reference cell types. For reference cell A (top): sub-panels show pairwise enrichment of query type B, pairwise enrichment of query type C, and their joint enrichment (B_C). For reference cell B (bottom): sub-panels show pairwise enrichment of query type A, pairwise enrichment of query type C, and their joint enrichment (A_C). Tissue-level significance assessed using the two-sided permutation p-value with Bonferroni correction at $\alpha = 0.05$. Design 2: two circles, one containing an A–B mixture and one containing a B–C mixture. Inter-centroid distances 50–850 μm; BG = 85–100%.

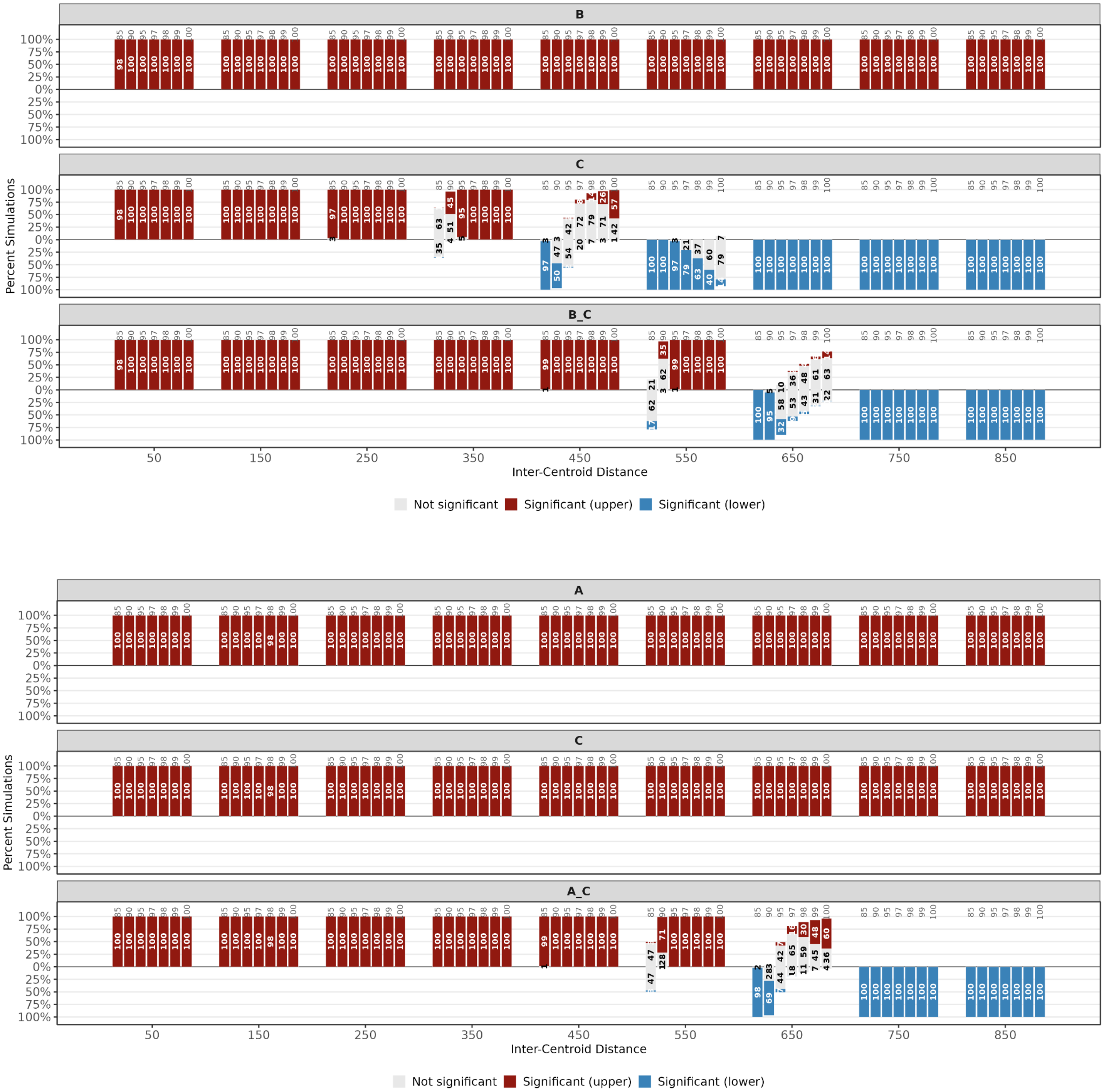


**Fig. S21. MANGO tissue-level permutation results in Design 2 (k = 55; untransformed test statistic).** Each bar shows the proportion of 100 replicates classified as significant aggregation (red), significant repulsion (blue), or not significant (gray). Seven bars per sub-panel correspond to BG = 85–100%. Results are shown for two reference cell types. For reference cell A (top): sub-panels show pairwise enrichment of query type B, pairwise enrichment of query type C, and their joint enrichment (B_C). For reference cell B (bottom): sub-panels show pairwise enrichment of query type A, pairwise enrichment of query type C, and their joint enrichment (A_C). Tissue-level significance assessed using the two-sided permutation p-value with Bonferroni correction at $\alpha = 0.05$. Design 2: two circles, one containing an A–B mixture and one containing a B–C mixture. Inter-centroid distances 50–850 μm; BG = 85–100%.

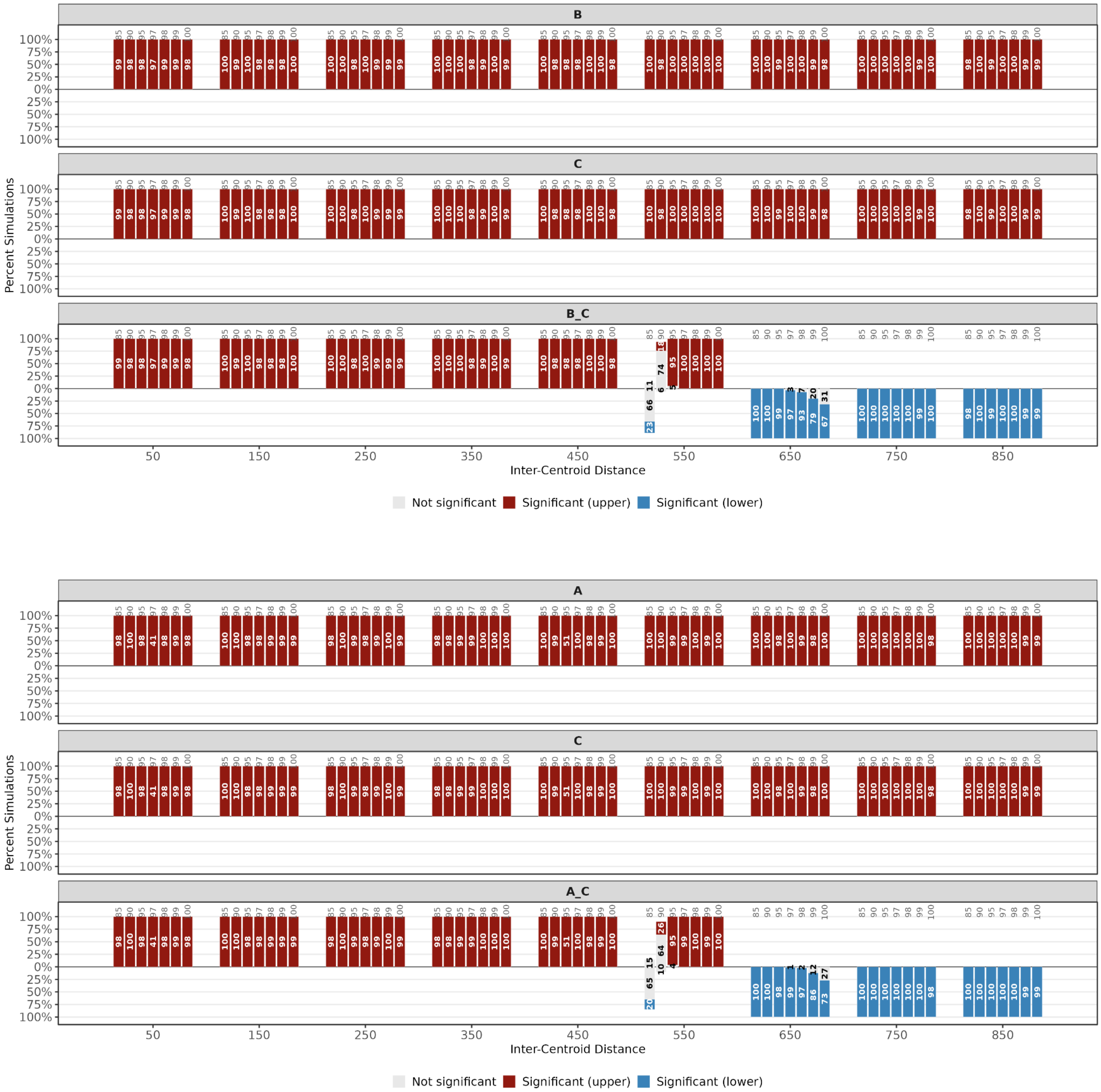


**Fig. S22. MANGO tissue-level permutation results in Design 3 (k = 15; untransformed test statistic).** Each bar shows the proportion of 100 replicates classified as significant aggregation (red), significant repulsion (blue), or not significant (gray). Seven bars per sub-panel correspond to BG = 85–100%. Results are shown for two reference cell types. For reference cell A (top): sub-panels show pairwise enrichment of query type B, pairwise enrichment of query type C, and their joint enrichment (B_C). For reference cell B (bottom): sub-panels show pairwise enrichment of query type A, pairwise enrichment of query type C, and their joint enrichment (A_C). Tissue-level significance assessed using the two-sided permutation p-value with Bonferroni correction at $\alpha = 0.05$. Design 3: three circles, each containing a 50:50 mixture of two cell types (A–B, B–C, A–C). Inter-centroid distances 50–850 μm; BG = 85–100%.

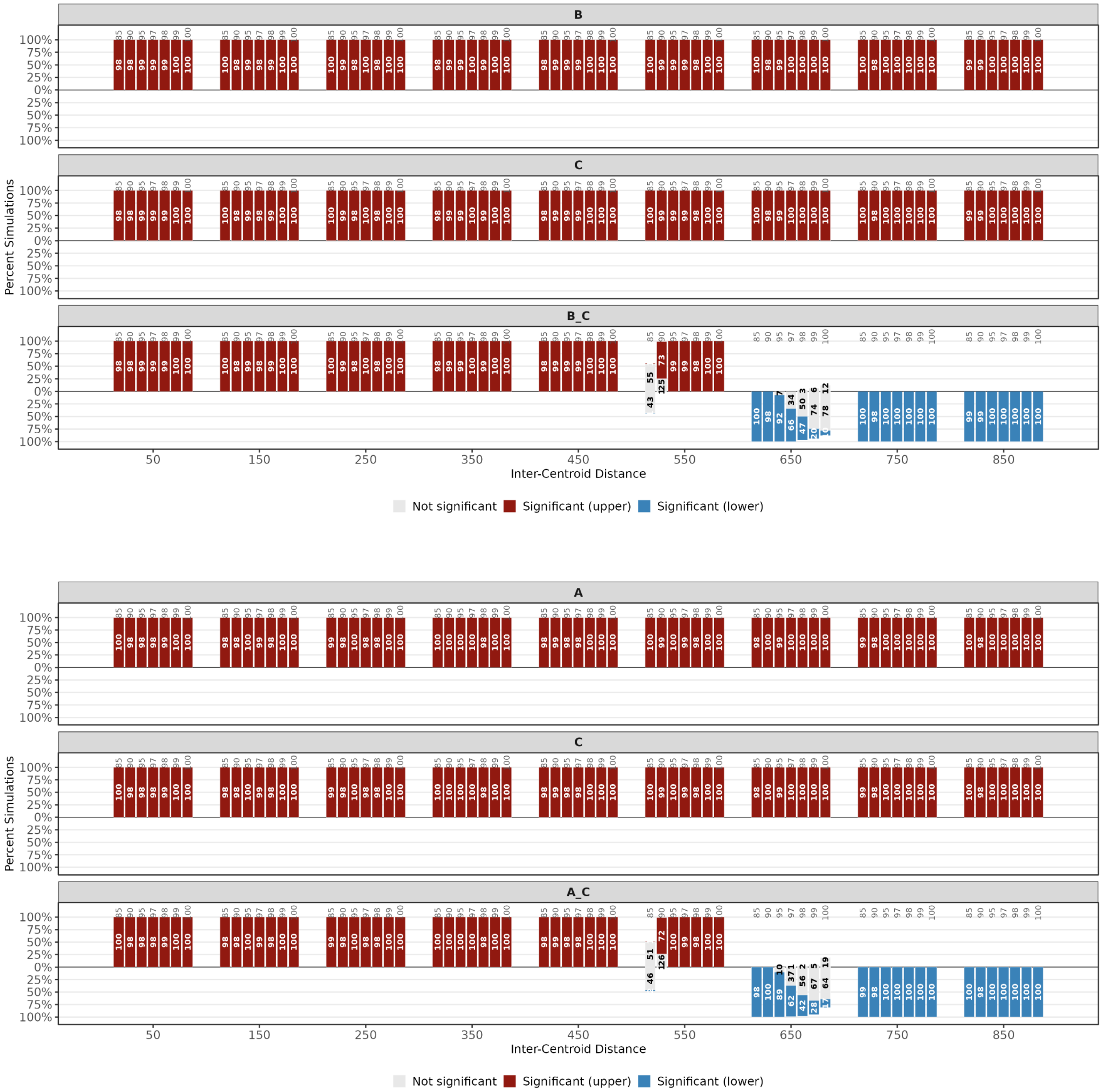


**Fig. S23. MANGO tissue-level permutation results in Design 3 (k = 35; untransformed test statistic).** Each bar shows the proportion of 100 replicates classified as significant aggregation (red), significant repulsion (blue), or not significant (gray). Seven bars per sub-panel correspond to BG = 85–100%. Results are shown for two reference cell types. For reference cell A (top): sub-panels show pairwise enrichment of query type B, pairwise enrichment of query type C, and their joint enrichment (B_C). For reference cell B (bottom): sub-panels show pairwise enrichment of query type A, pairwise enrichment of query type C, and their joint enrichment (A_C). Tissue-level significance assessed using the two-sided permutation p-value with Bonferroni correction at $\alpha = 0.05$. Design 3: three circles, each containing a 50:50 mixture of two cell types (A–B, B–C, A–C). Inter-centroid distances 50–850 μm; BG = 85–100%.

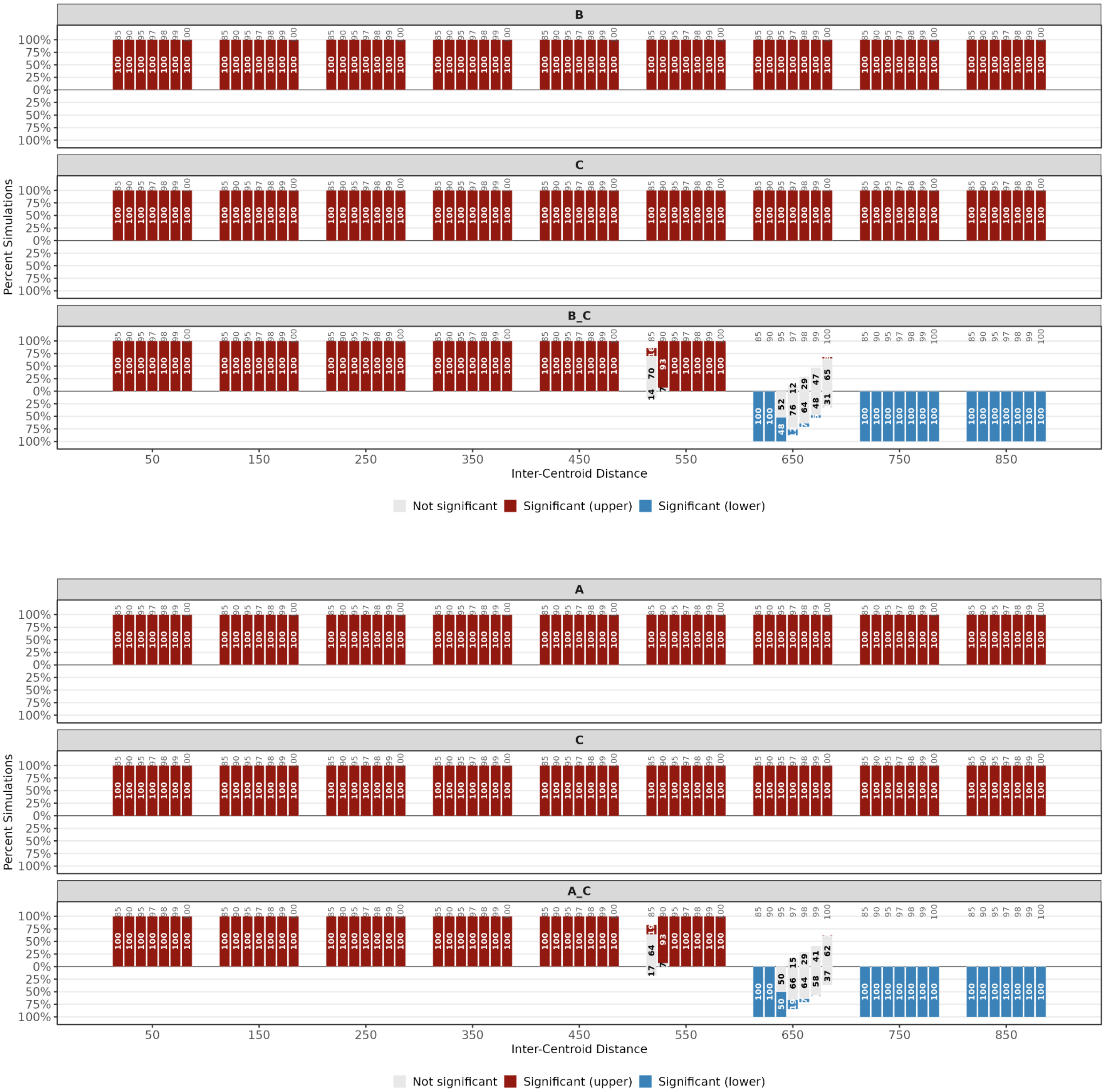


**Fig. S24. MANGO tissue-level permutation results in Design 3 (k = 55; untransformed test statistic).** Each bar shows the proportion of 100 replicates classified as significant aggregation (red), significant repulsion (blue), or not significant (gray). Seven bars per sub-panel correspond to BG = 85–100%. Results are shown for two reference cell types. For reference cell A (top): sub-panels show pairwise enrichment of query type B, pairwise enrichment of query type C, and their joint enrichment (B_C). For reference cell B (bottom): sub-panels show pairwise enrichment of query type A, pairwise enrichment of query type C, and their joint enrichment (A_C). Tissue-level significance assessed using the two-sided permutation p-value with Bonferroni correction at $\alpha = 0.05$. Design 3: three circles, each containing a 50:50 mixture of two cell types (A–B, B–C, A–C). Inter-centroid distances 50–850 μm; BG = 85–100%.

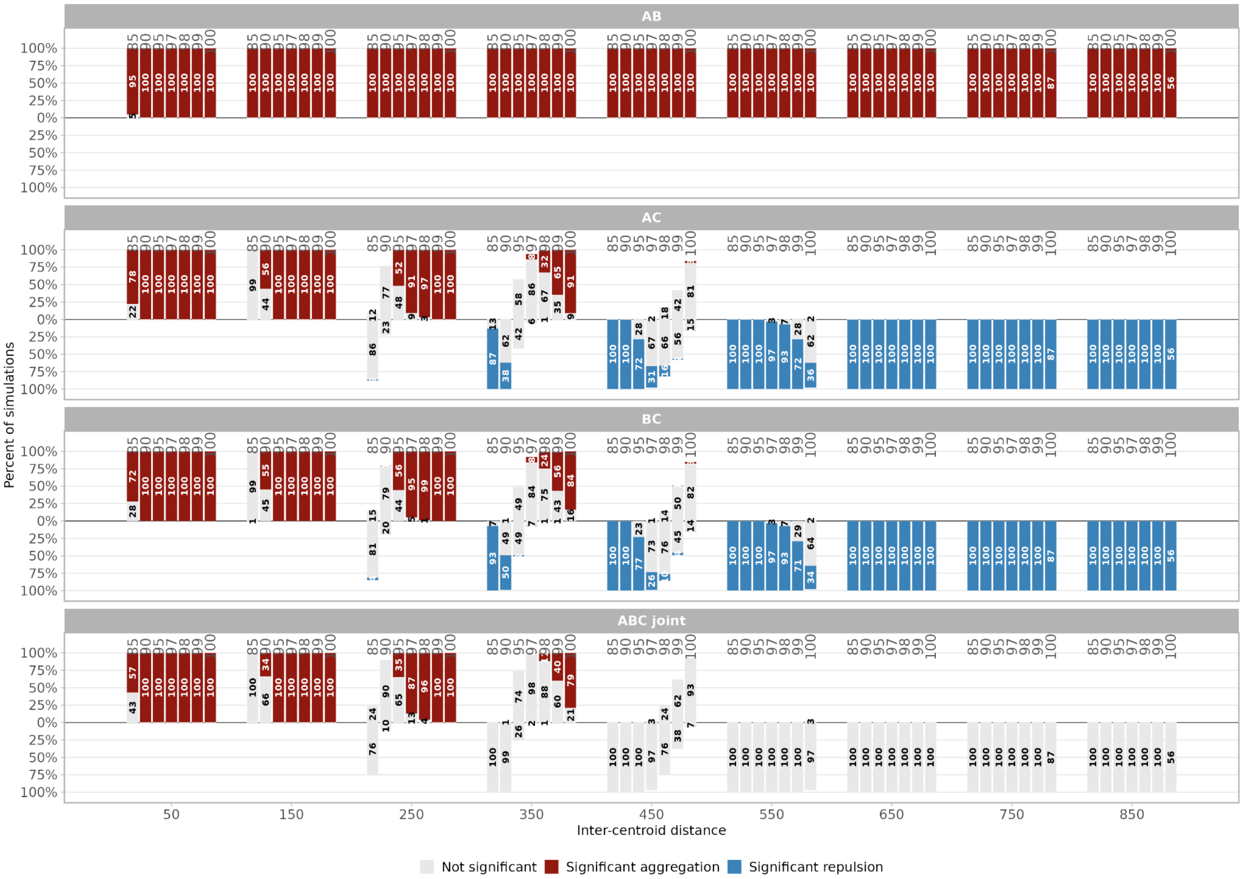


**Fig. S25. CRAWDAD tissue-level permutation results in Design 1.** Each bar shows the proportion of 100 replicates classified as significant aggregation (red), significant repulsion (blue), or not significant (gray). Seven bars per sub-panel correspond to BG = 85–100%. Sub-panels show each constituent pairwise interaction (AB, AC, BC) and the inferred triple interaction (ABC joint). Triple-cell-type aggregation was inferred as significant when all three constituent pairwise interactions were individually significant (conjunction strategy), regardless of direction. Significance determined by CRAWDAD's z-scores with Bonferroni correction. Design 1: two circles, one containing an A–B mixture and one containing C cells only. Inter-centroid distances 50–850 μm.

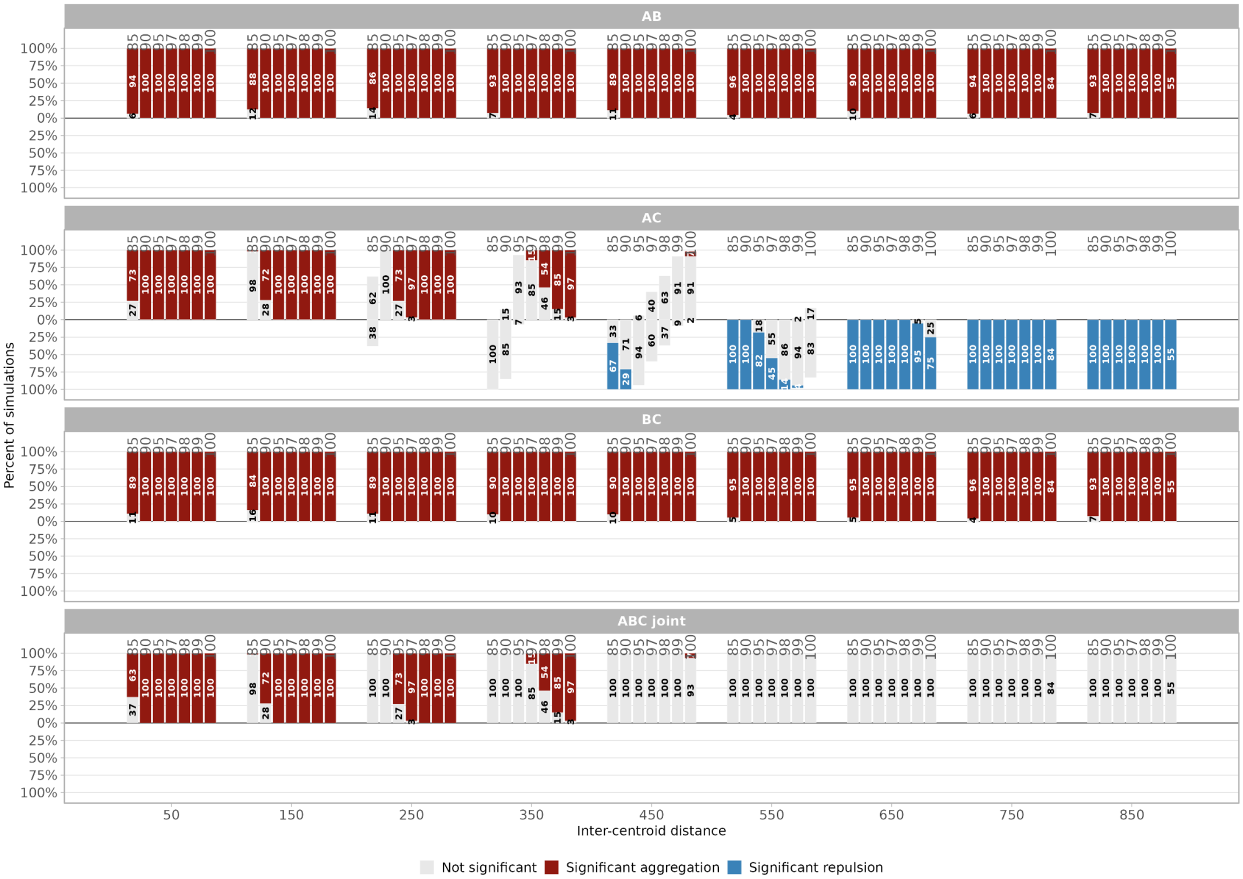


**Fig. S26. CRAWDAD tissue-level permutation results in Design 2.** Each bar shows the proportion of 100 replicates classified as significant aggregation (red), significant repulsion (blue), or not significant (gray). Seven bars per sub-panel correspond to BG = 85–100%. Sub-panels show each constituent pairwise interaction (AB, AC, BC) and the inferred triple interaction (ABC joint). Triple-cell-type aggregation was inferred as significant when all three constituent pairwise interactions were individually significant (conjunction strategy), regardless of direction. Significance determined by CRAWDAD's z-scores with Bonferroni correction. Design 2: two circles, one containing an A–B mixture and one containing a B–C mixture. Inter-centroid distances 50–850 μm.

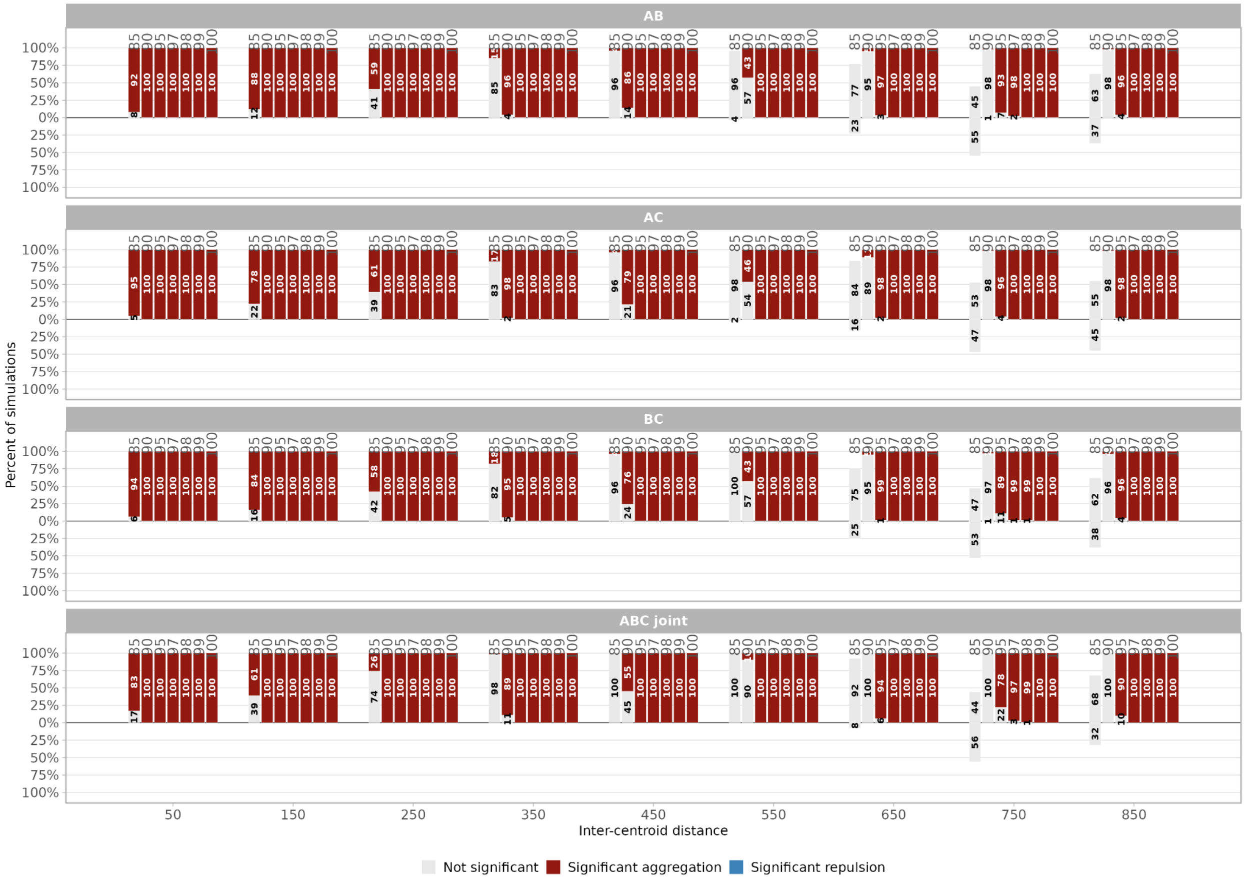


**Fig. S27. CRAWDAD tissue-level permutation results in Design 3.** Each bar shows the proportion of 100 replicates classified as significant aggregation (red), significant repulsion (blue), or not significant (gray). Seven bars per sub-panel correspond to BG = 85–100%. Sub-panels show each constituent pairwise interaction (AB, AC, BC) and the inferred triple interaction (ABC joint). Triple-cell-type aggregation was inferred as significant when all three constituent pairwise interactions were individually significant (conjunction strategy), regardless of direction. Significance determined by CRAWDAD's z-scores with Bonferroni correction. Design 3: three circles, each containing a 50:50 mixture of two cell types (A–B, B–C, A–C). Inter-centroid distances 50–850 μm.

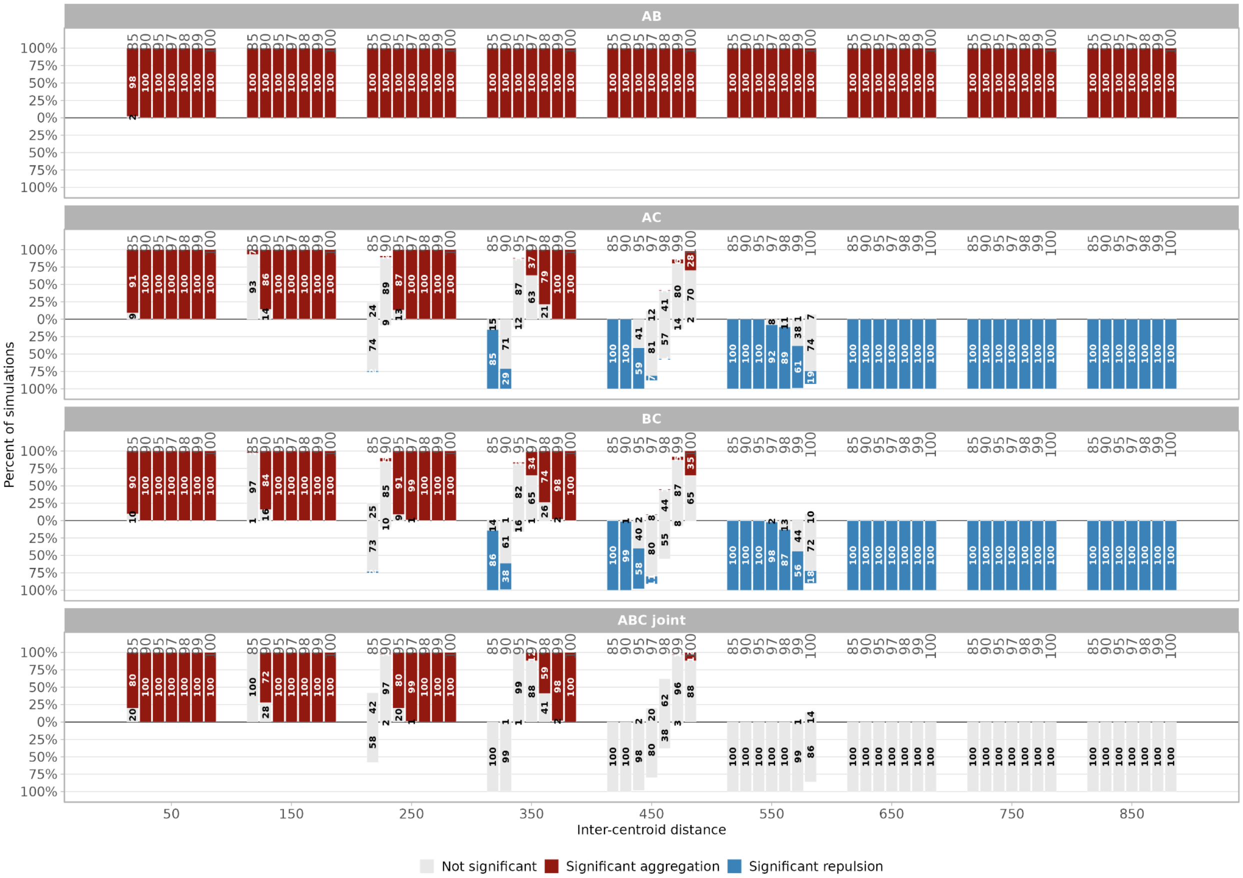


**Fig. S28. CRAWDAD (modified) tissue-level permutation results in Design 1.** Each bar shows the proportion of 100 replicates classified as significant aggregation (red), significant repulsion (blue), or not significant (gray). Seven bars per sub-panel correspond to BG = 85–100%. Sub-panels show each constituent pairwise interaction (AB, AC, BC) and the inferred triple interaction (ABC joint). Triple-cell-type aggregation was inferred as significant when all three constituent pairwise interactions were individually significant (conjunction strategy), regardless of direction. Significance determined by CRAWDAD's z-scores with Bonferroni correction. CRAWDAD's makeShuffledCells function was modified to perform shuffling at the full-tissue level without square shifting, enabling direct comparison with MANGO's tissue-level permutation framework. Design 1: two circles, one containing an A–B mixture and one containing C cells only. Inter-centroid distances 50–850 μm.

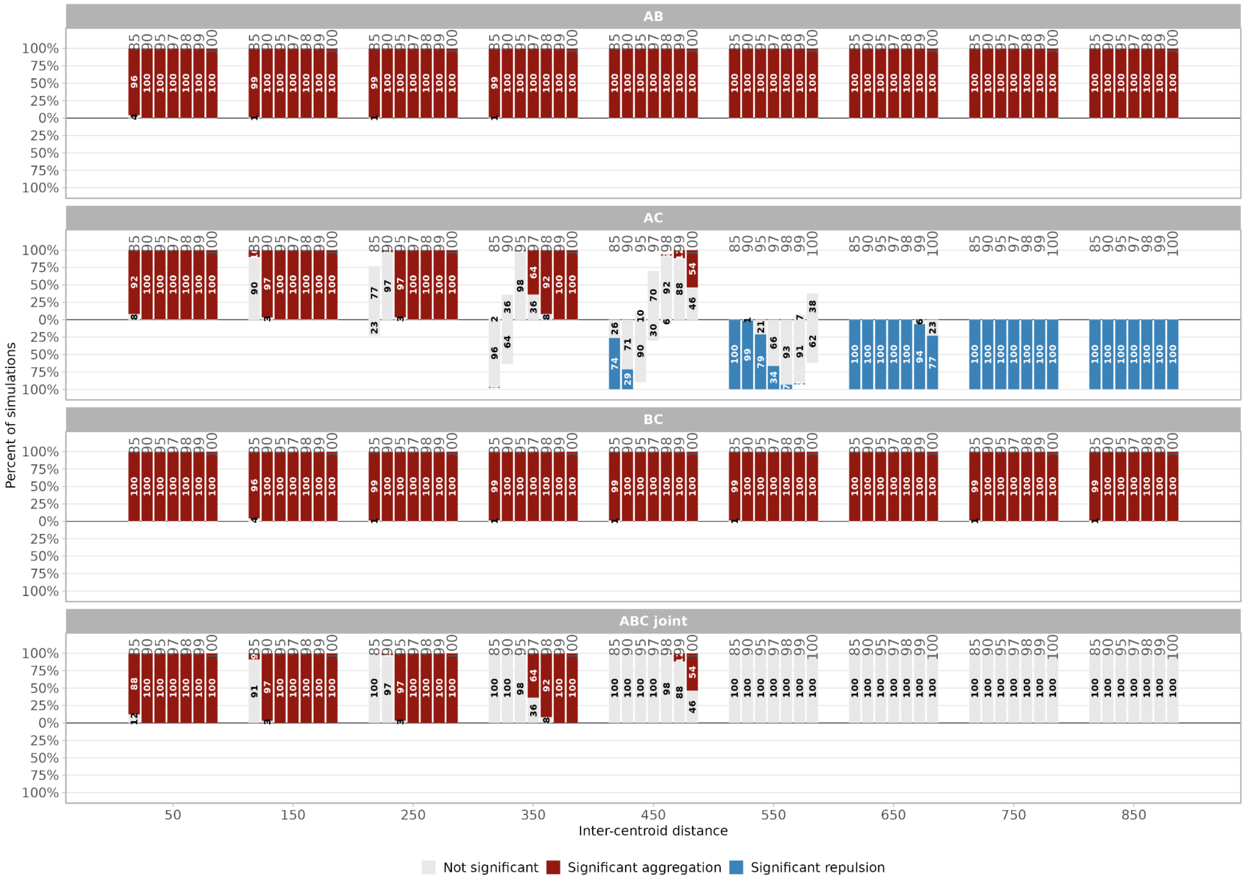


**Fig. S29. CRAWDAD (modified) tissue-level permutation results in Design 2.** Each bar shows the proportion of 100 replicates classified as significant aggregation (red), significant repulsion (blue), or not significant (gray). Seven bars per sub-panel correspond to BG = 85–100%. Sub-panels show each constituent pairwise interaction (AB, AC, BC) and the inferred triple interaction (ABC joint). Triple-cell-type aggregation was inferred as significant when all three constituent pairwise interactions were individually significant (conjunction strategy), regardless of direction. Significance determined by CRAWDAD's z-scores with Bonferroni correction. CRAWDAD's makeShuffledCells function was modified to perform shuffling at the full-tissue level without square shifting, enabling direct comparison with MANGO's tissue-level permutation framework. Design 2: two circles, one containing an A–B mixture and one containing a B–C mixture. Inter-centroid distances 50–850 μm.

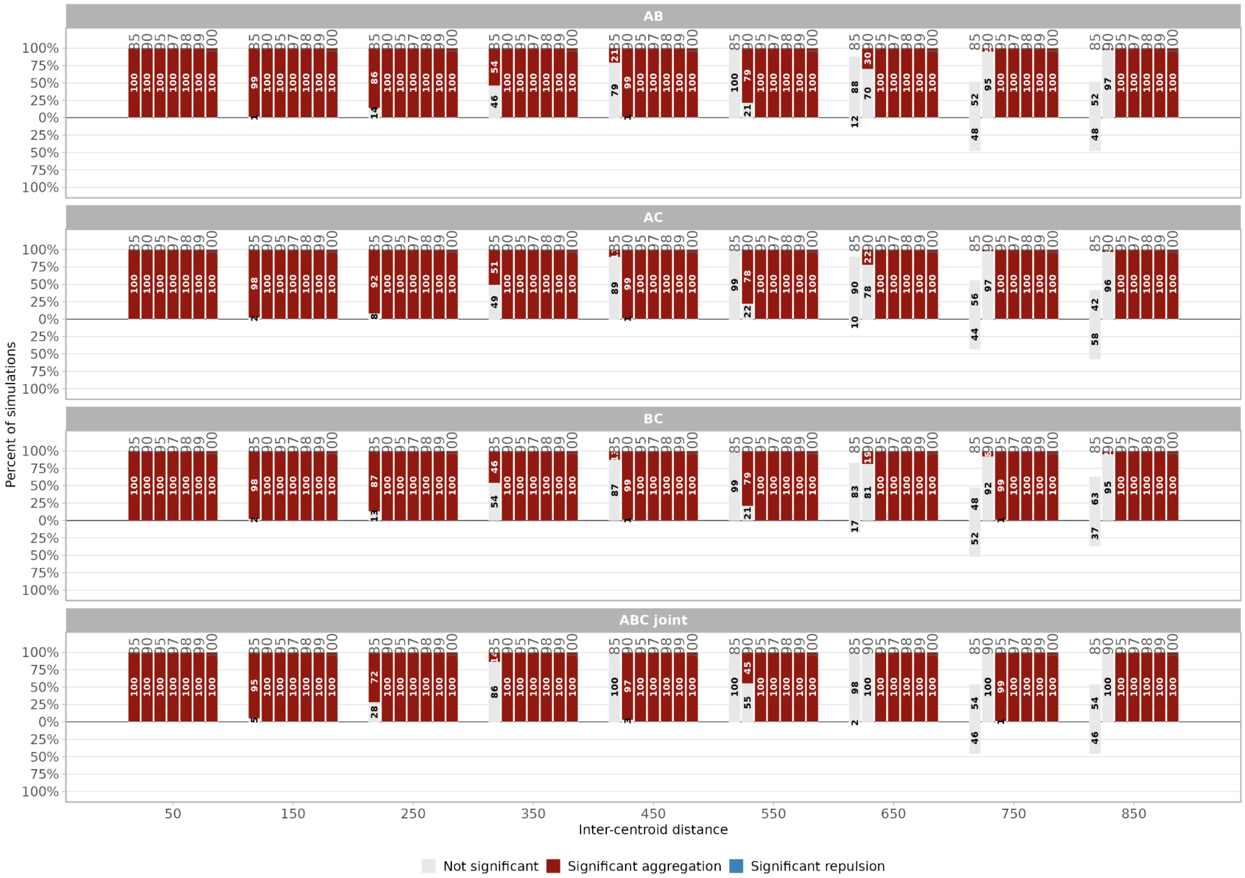



**Fig. S30. CRAWDAD (modified) tissue-level permutation results in Design 3.** Each bar shows the proportion of 100 replicates classified as significant aggregation (red), significant repulsion (blue), or not significant (gray). Seven bars per sub-panel correspond to BG = 85–100%. Sub-panels show each constituent pairwise interaction (AB, AC, BC) and the inferred triple interaction (ABC joint). Triple-cell-type aggregation was inferred as significant when all three constituent pairwise interactions were individually significant (conjunction strategy), regardless of direction. Significance determined by CRAWDAD's z-scores with Bonferroni correction. CRAWDAD's makeShuffledCells function was modified to perform shuffling at the full-tissue level without square shifting, enabling direct comparison with MANGO's tissue-level permutation framework. Design 3: three circles, each containing a 50:50 mixture of two cell types (A–B, B–C, A–C). Inter-centroid distances 50–850 μm.

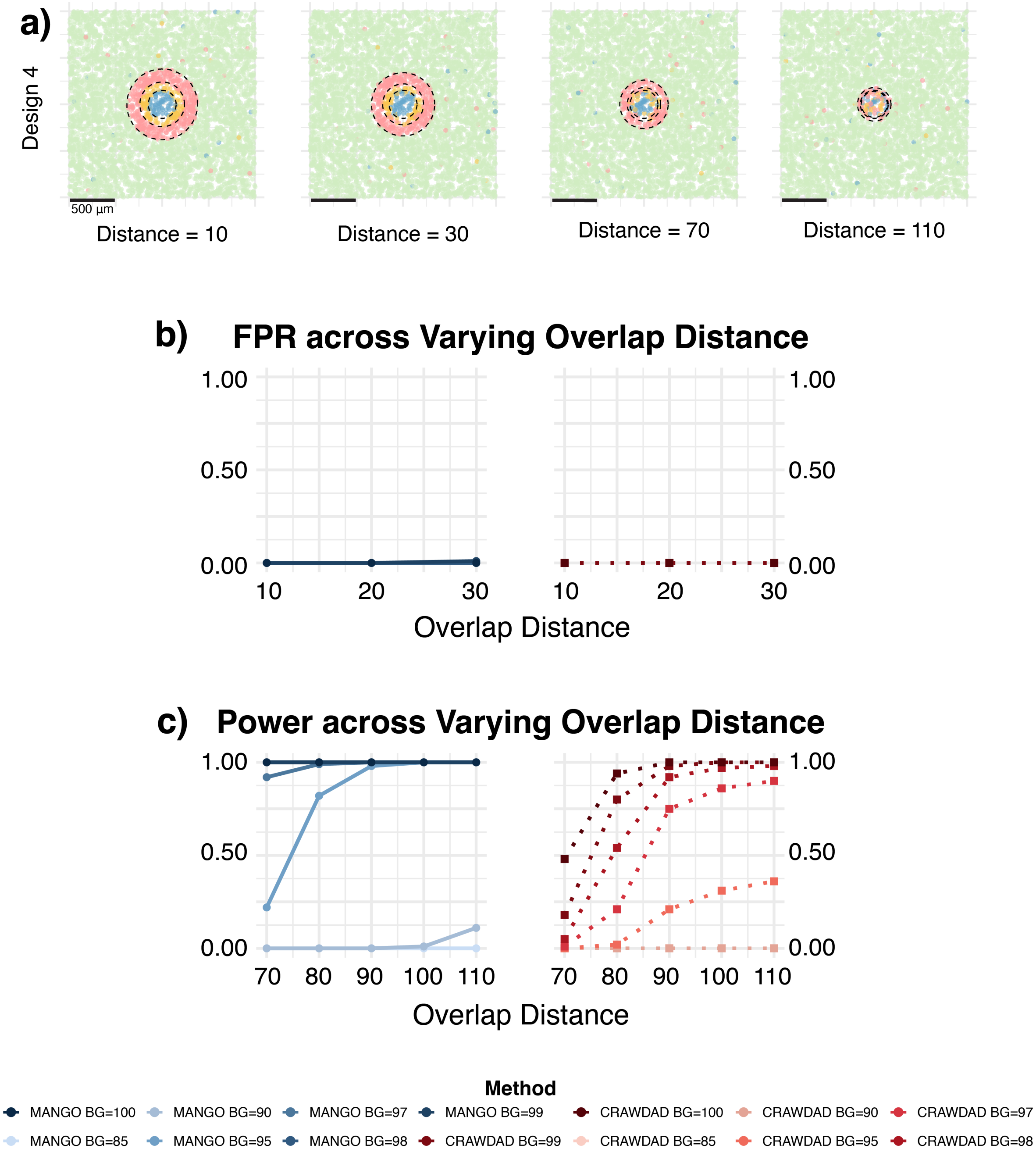

a)
Design 4
500 µm
Distance = 10
Distance = 30
Distance = 70
Distance = 110
b)
FPR across Varying Overlap Distance
1.00
0.50
0.00
10 20 30
1.00
0.50
0.00
10 20 30
Overlap Distance
c)
Power across Varying Overlap Distance
1.00
0.50
0.00
70 80 90 100 110
1.00
0.50
0.00
70 80 90 100 110
Overlap Distance
Method
MANGO BG=100
MANGO BG=90
MANGO BG=97
MANGO BG=99
CRAWDAD BG=100
CRAWDAD BG=90
CRAWDAD BG=97
MANGO BG=85
MANGO BG=95
MANGO BG=98
CRAWDAD BG=99
CRAWDAD BG=85
CRAWDAD BG=95
CRAWDAD BG=98

**Fig. S31. Power and false positive rate across the full BG sweep in the concentric ring alternative simulation design (Design 4).** (a) Spatial visualizations of the concentric ring design across four overlap distances (10, 30, 70, 110 μm). A central B-cell core (radius = 150 μm) is surrounded by a ring of A cells (thickness = 100 μm) and a ring of C cells (thickness = 150 μm). At small overlaps (10, 30 μm), adjacent rings do not substantially intermix and no triple co-localization exists. At large overlaps (70, 110 μm), all three cell types share local neighborhoods. (b) False positive rate across overlap distances 10–30 μm, where no triple co-localization is present. Left column: MANGO (blue). Right column: CRAWDAD conjunction (red). Each line represents one BG level (85–100%). Both methods maintain near-zero false positive rates under null conditions. (c) Power across overlap distances 70–110 μm, where triple co-localization exists. Layout as in (b). MANGO achieves higher power than CRAWDAD across BG levels, with the advantage most pronounced at smaller overlap distances (70–80 μm) where the zone of triple co-localization is narrow. Intermediate overlap distances (40, 60 μm) are omitted due to ambiguous ground truth. 100 replicates per setting; $k = 35$; tissue-level significance assessed using the permutation test with log-transformed test statistic (Eq. 6) and Bonferroni correction at $\alpha = 0.05$.

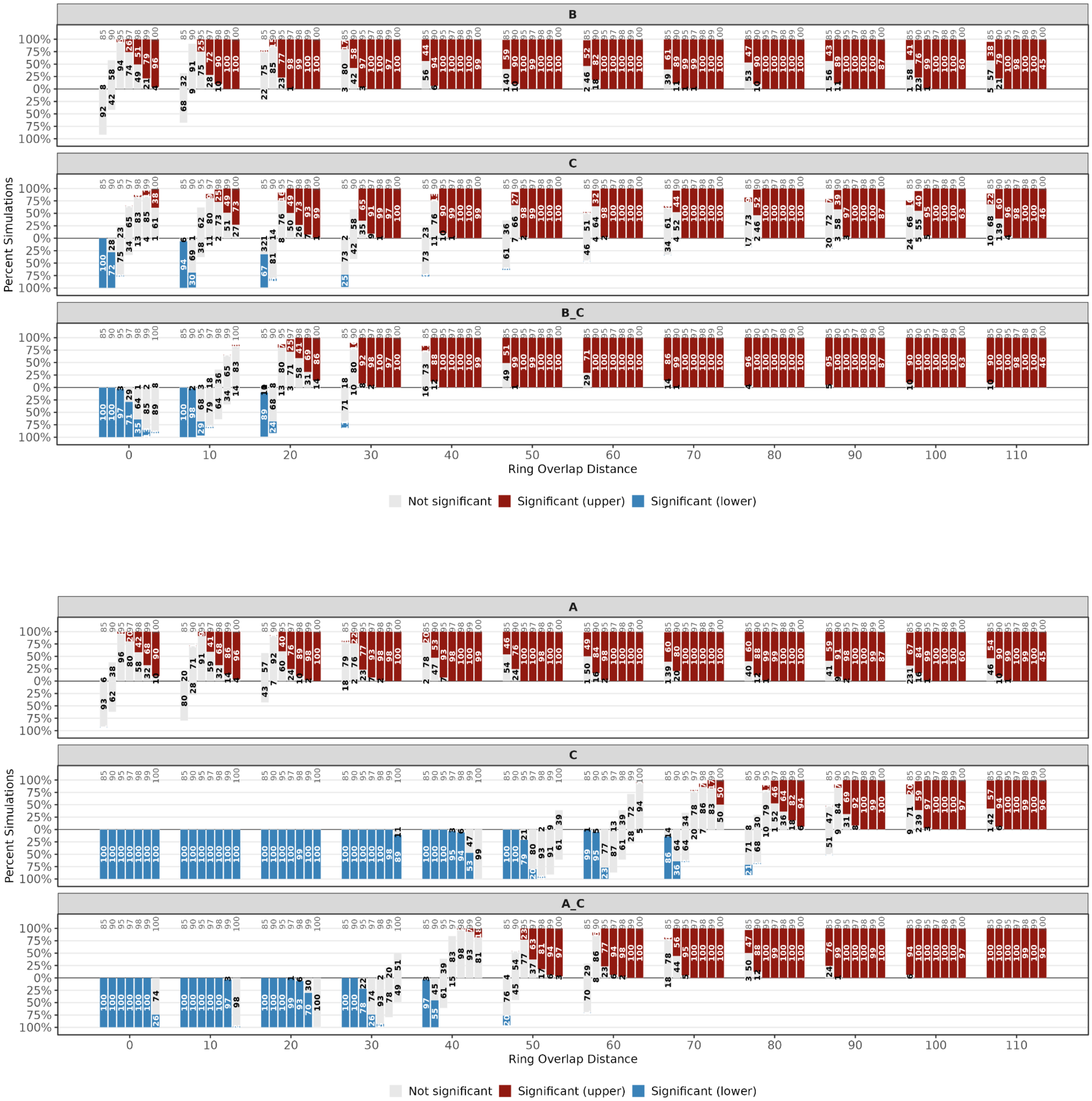


**Fig. S32. MANGO tissue-level permutation results in Design 4 (k = 15; log-transformed test statistic).** Each bar shows the proportion of 100 replicates classified as significant aggregation (red), significant repulsion (blue), or not significant (gray). Seven bars per sub-panel correspond to BG = 85–100%. Results are shown for two reference cell types. For reference cell A (top): sub-panels show pairwise enrichment of query type B, pairwise enrichment of query type C, and their joint enrichment (B_C). For reference cell B (bottom): sub-panels show pairwise enrichment of query type A, pairwise enrichment of query type C, and their joint enrichment (A_C). Tissue-level significance assessed using the two-sided permutation p-value with Bonferroni correction at $\alpha = 0.05$. Design 4: concentric rings with a B-cell core (radius = 150 μm) surrounded by an A ring (thickness = 100 μm) and a C ring (thickness = 150 μm). Overlap distances 0–110 μm; BG = 85–100%. MANGO detects significant repulsion at small overlap distances and significant aggregation at large overlap distances, consistent with the designed ground truth.

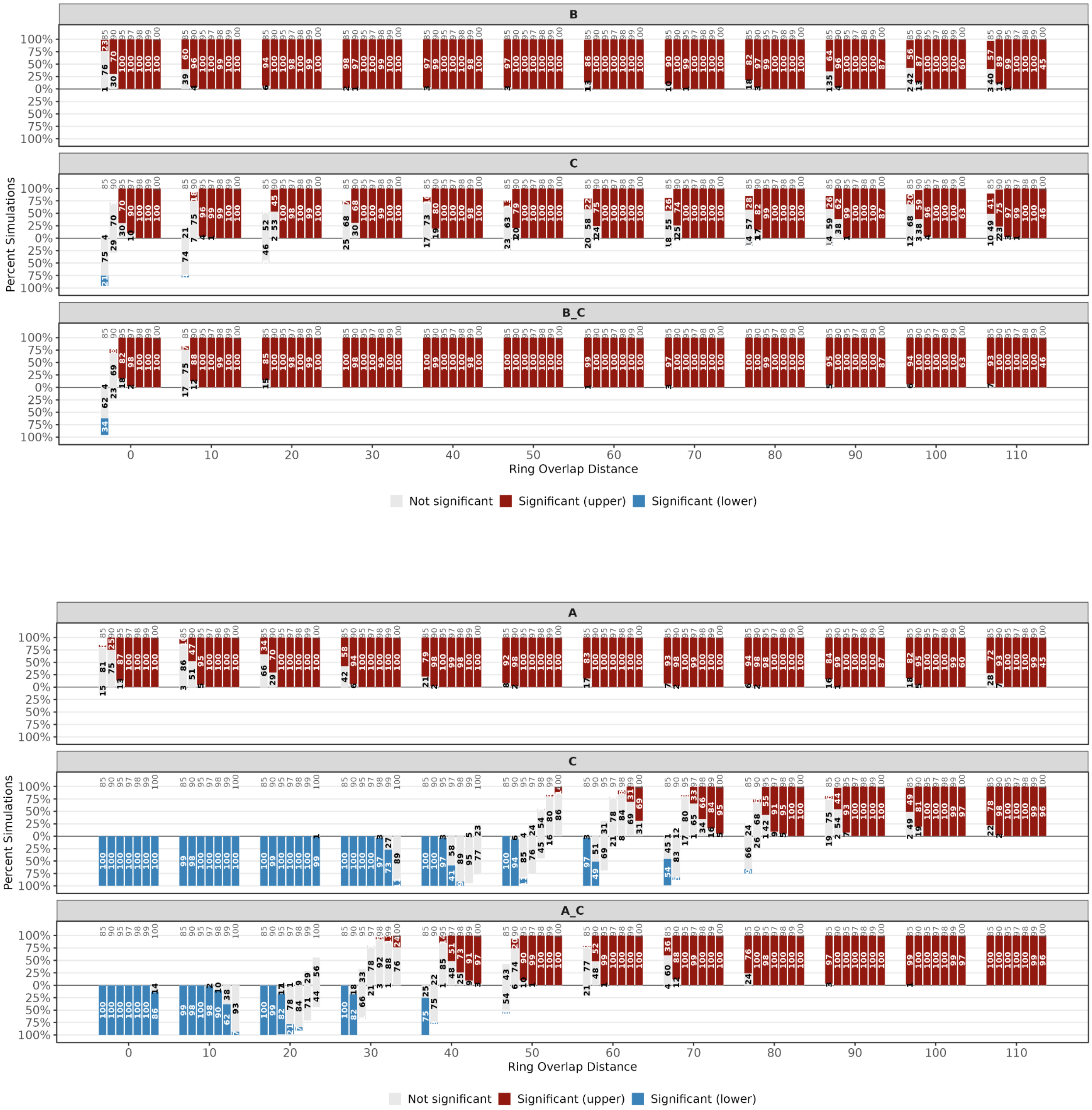


**Fig. S33. MANGO tissue-level permutation results in Design 4 (k = 35; log-transformed test statistic).** Each bar shows the proportion of 100 replicates classified as significant aggregation (red), significant repulsion (blue), or not significant (gray). Seven bars per sub-panel correspond to BG = 85–100%. Results are shown for two reference cell types. For reference cell A (top): sub-panels show pairwise enrichment of query type B, pairwise enrichment of query type C, and their joint enrichment (B_C). For reference cell B (bottom): sub-panels show pairwise enrichment of query type A, pairwise enrichment of query type C, and their joint enrichment (A_C). Tissue-level significance assessed using the two-sided permutation p-value with Bonferroni correction at $\alpha = 0.05$. Design 4: concentric rings with a B-cell core (radius = 150 μm) surrounded by an A ring (thickness = 100 μm) and a C ring (thickness = 150 μm). Overlap distances 0–110 μm; BG = 85–100%. MANGO detects significant repulsion at small overlap distances and significant aggregation at large overlap distances, consistent with the designed ground truth.

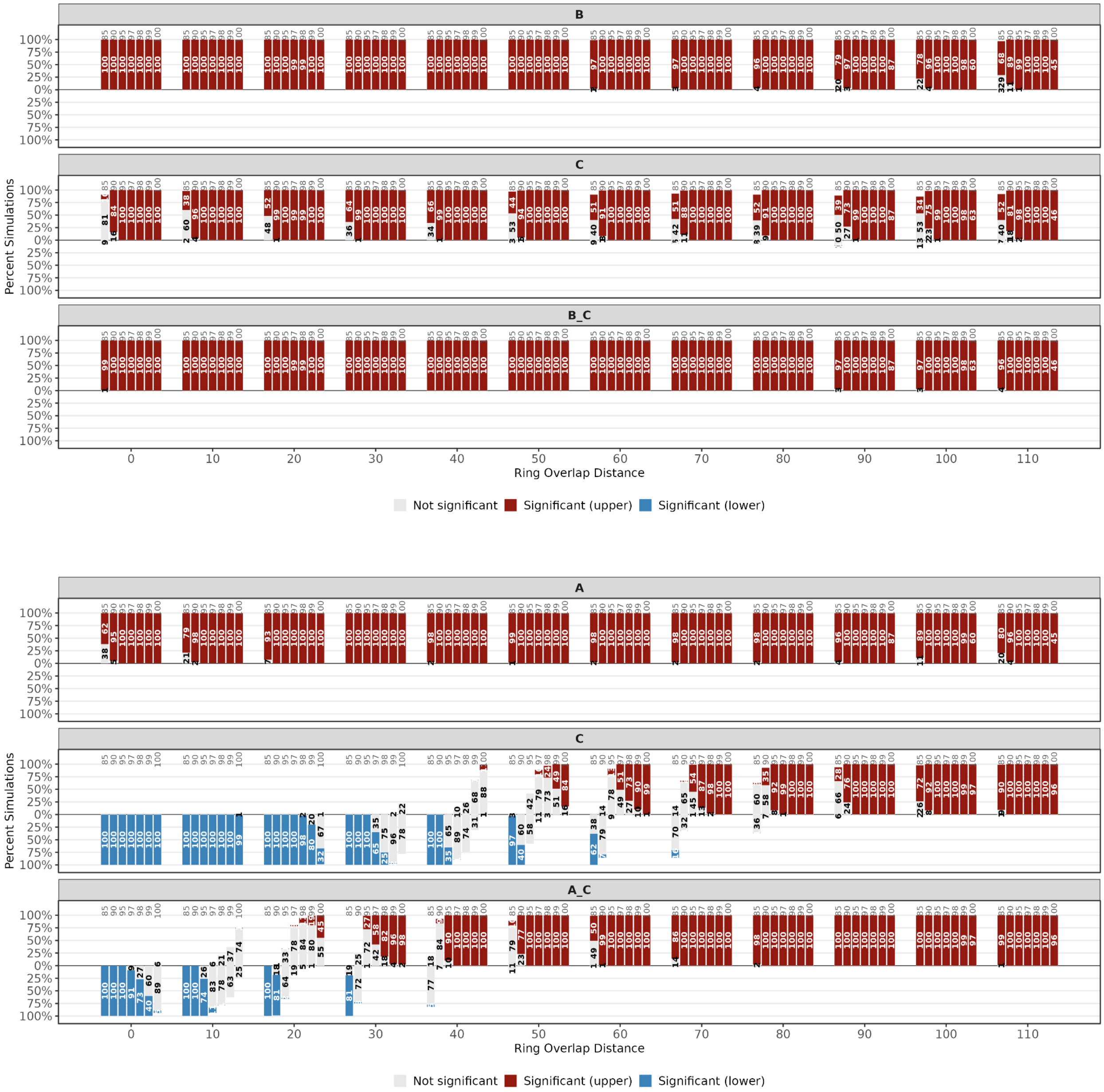


**Fig. S34. MANGO tissue-level permutation results in Design 4 (k = 55; log-transformed test statistic).** Each bar shows the proportion of 100 replicates classified as significant aggregation (red), significant repulsion (blue), or not significant (gray). Seven bars per sub-panel correspond to BG = 85–100%. Results are shown for two reference cell types. For reference cell A (top): sub-panels show pairwise enrichment of query type B, pairwise enrichment of query type C, and their joint enrichment (B_C). For reference cell B (bottom): sub-panels show pairwise enrichment of query type A, pairwise enrichment of query type C, and their joint enrichment (A_C). Tissue-level significance assessed using the two-sided permutation p-value with Bonferroni correction at $\alpha = 0.05$. Design 4: concentric rings with a B-cell core (radius = 150 μm) surrounded by an A ring (thickness = 100 μm) and a C ring (thickness = 150 μm). Overlap distances 0–110 μm; BG = 85–100%. MANGO detects significant repulsion at small overlap distances and significant aggregation at large overlap distances, consistent with the designed ground truth.

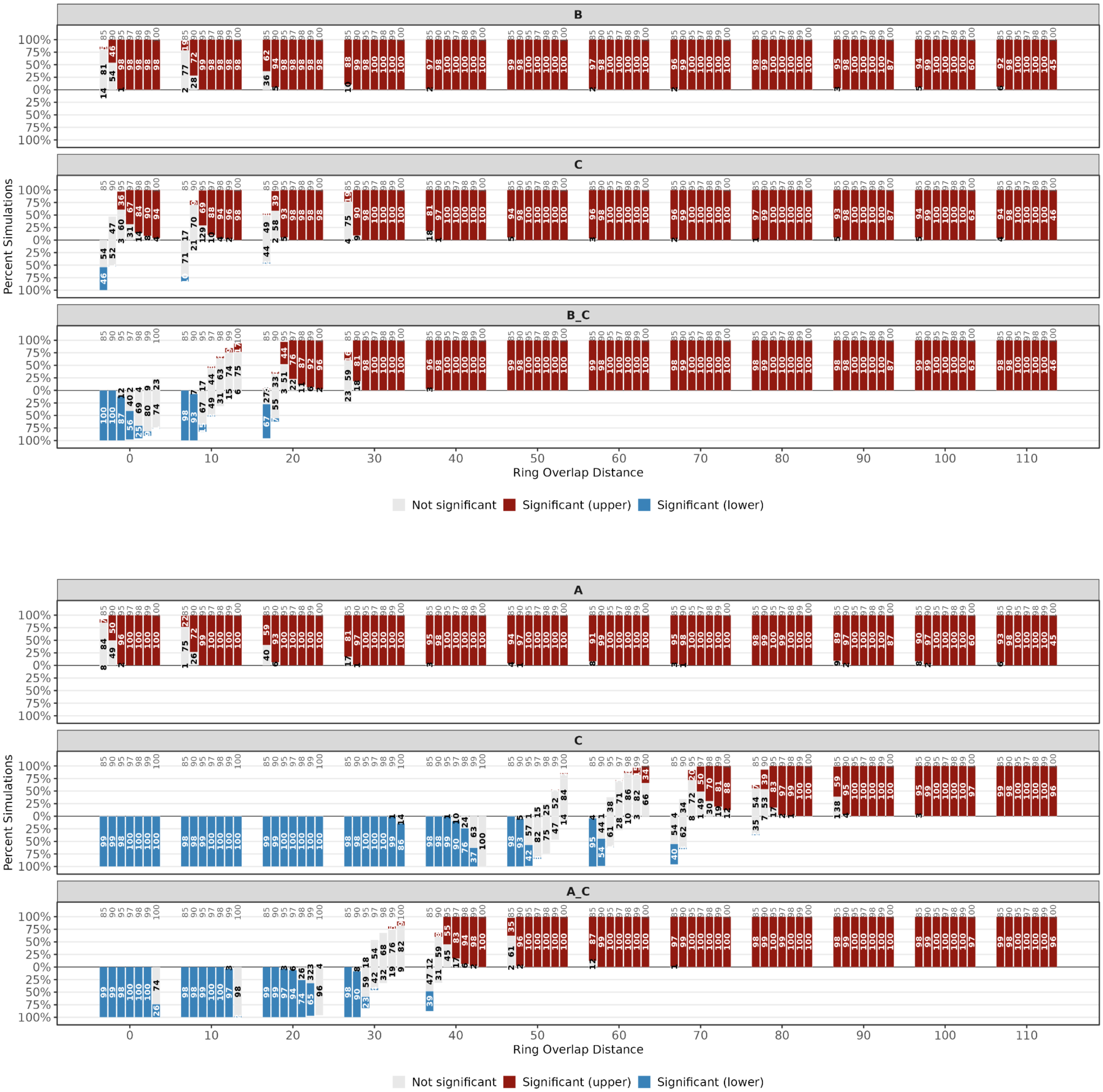


**Fig. S35. MANGO tissue-level permutation results in Design 4 (k = 15; untransformed test statistic).** Each bar shows the proportion of 100 replicates classified as significant aggregation (red), significant repulsion (blue), or not significant (gray). Seven bars per sub-panel correspond to BG = 85–100%. Results are shown for two reference cell types. For reference cell A (top): sub-panels show pairwise enrichment of query type B, pairwise enrichment of query type C, and their joint enrichment (B_C). For reference cell B (bottom): sub-panels show pairwise enrichment of query type A, pairwise enrichment of query type C, and their joint enrichment (A_C). Tissue-level significance assessed using the two-sided permutation p-value with Bonferroni correction at $\alpha = 0.05$. Design 4: concentric rings with a B-cell core (radius = 150 μm) surrounded by an A ring (thickness = 100 μm) and a C ring (thickness = 150 μm). Overlap distances 0–110 μm; BG = 85–100%. MANGO detects significant repulsion at small overlap distances and significant aggregation at large overlap distances, consistent with the designed ground truth.

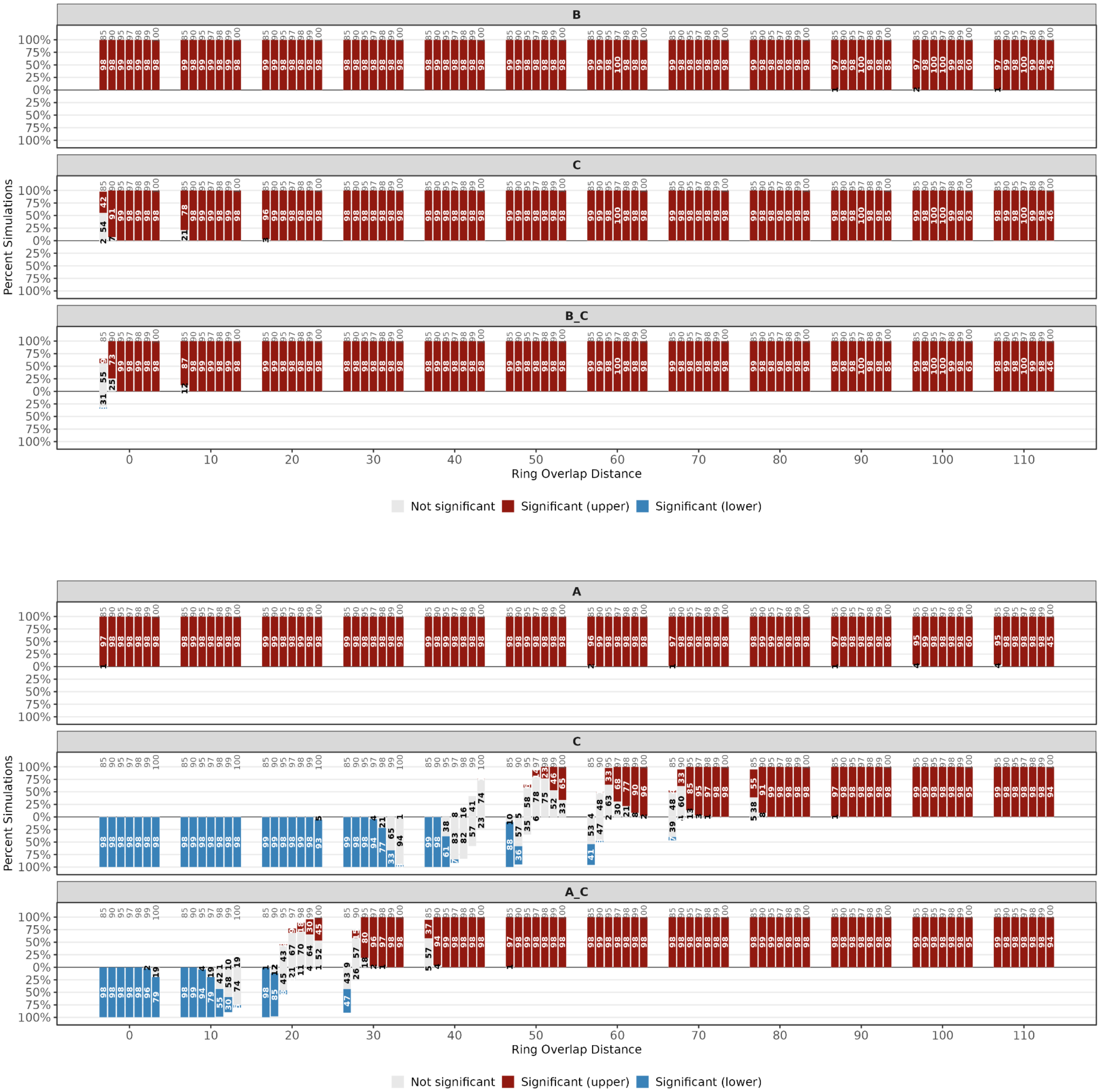


**Fig. S36. MANGO tissue-level permutation results in Design 4 (k = 35; untransformed test statistic).** Each bar shows the proportion of 100 replicates classified as significant aggregation (red), significant repulsion (blue), or not significant (gray). Seven bars per sub-panel correspond to BG = 85–100%. Results are shown for two reference cell types. For reference cell A (top): sub-panels show pairwise enrichment of query type B, pairwise enrichment of query type C, and their joint enrichment (B_C). For reference cell B (bottom): sub-panels show pairwise enrichment of query type A, pairwise enrichment of query type C, and their joint enrichment (A_C). Tissue-level significance assessed using the two-sided permutation p-value with Bonferroni correction at $\alpha = 0.05$. Design 4: concentric rings with a B-cell core (radius = 150 μm) surrounded by an A ring (thickness = 100 μm) and a C ring (thickness = 150 μm). Overlap distances 0–110 μm; BG = 85–100%. MANGO detects significant repulsion at small overlap distances and significant aggregation at large overlap distances, consistent with the designed ground truth.

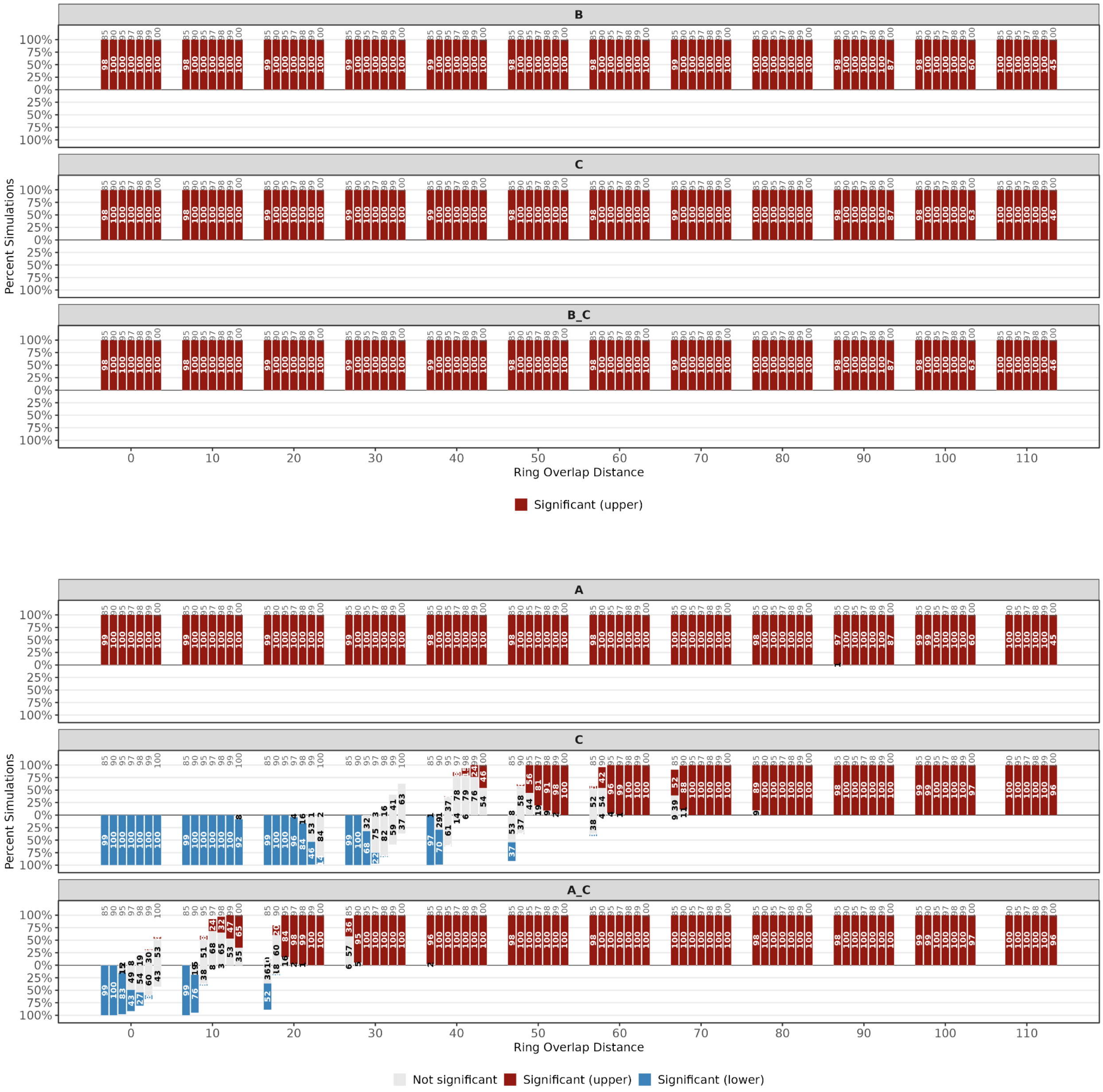


**Fig. S37. MANGO tissue-level permutation results in Design 4 (k = 55; untransformed test statistic).** Each bar shows the proportion of 100 replicates classified as significant aggregation (red), significant repulsion (blue), or not significant (gray). Seven bars per sub-panel correspond to BG = 85–100%. Results are shown for two reference cell types. For reference cell A (top): sub-panels show pairwise enrichment of query type B, pairwise enrichment of query type C, and their joint enrichment (B_C). For reference cell B (bottom): sub-panels show pairwise enrichment of query type A, pairwise enrichment of query type C, and their joint enrichment (A_C). Tissue-level significance assessed using the two-sided permutation p-value with Bonferroni correction at $\alpha = 0.05$. Design 4: concentric rings with a B-cell core (radius = 150 μm) surrounded by an A ring (thickness = 100 μm) and a C ring (thickness = 150 μm). Overlap distances 0–110 μm; BG = 85–100%. MANGO detects significant repulsion at small overlap distances and significant aggregation at large overlap distances, consistent with the designed ground truth.

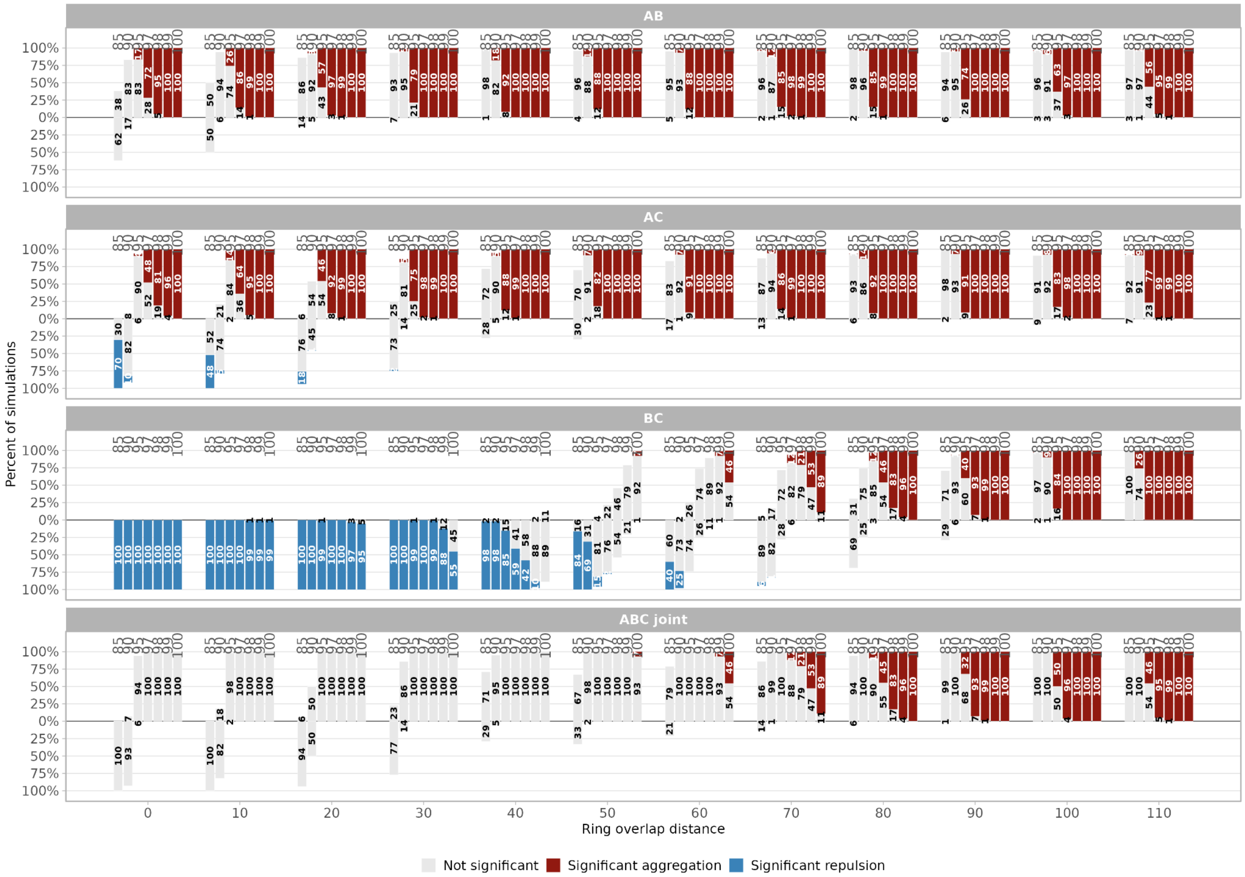


**Fig. S38. CRAWDAD tissue-level permutation results in Design 4.** Each bar shows the proportion of 100 replicates classified as significant aggregation (red), significant repulsion (blue), or not significant (gray). Seven bars per sub-panel correspond to BG = 85–100%. Sub-panels show each constituent pairwise interaction (AB, AC, BC) and the inferred triple interaction (ABC joint). Triple-cell-type aggregation was inferred as significant when all three constituent pairwise interactions were individually significant (conjunction strategy), regardless of direction. Significance determined by CRAWDAD's z-scores with Bonferroni correction. Design 4: concentric rings with a B-cell core (radius = 150 μm) surrounded by an A ring (thickness = 100 μm) and a C ring (thickness = 150 μm). Overlap distances 0–110 μm.

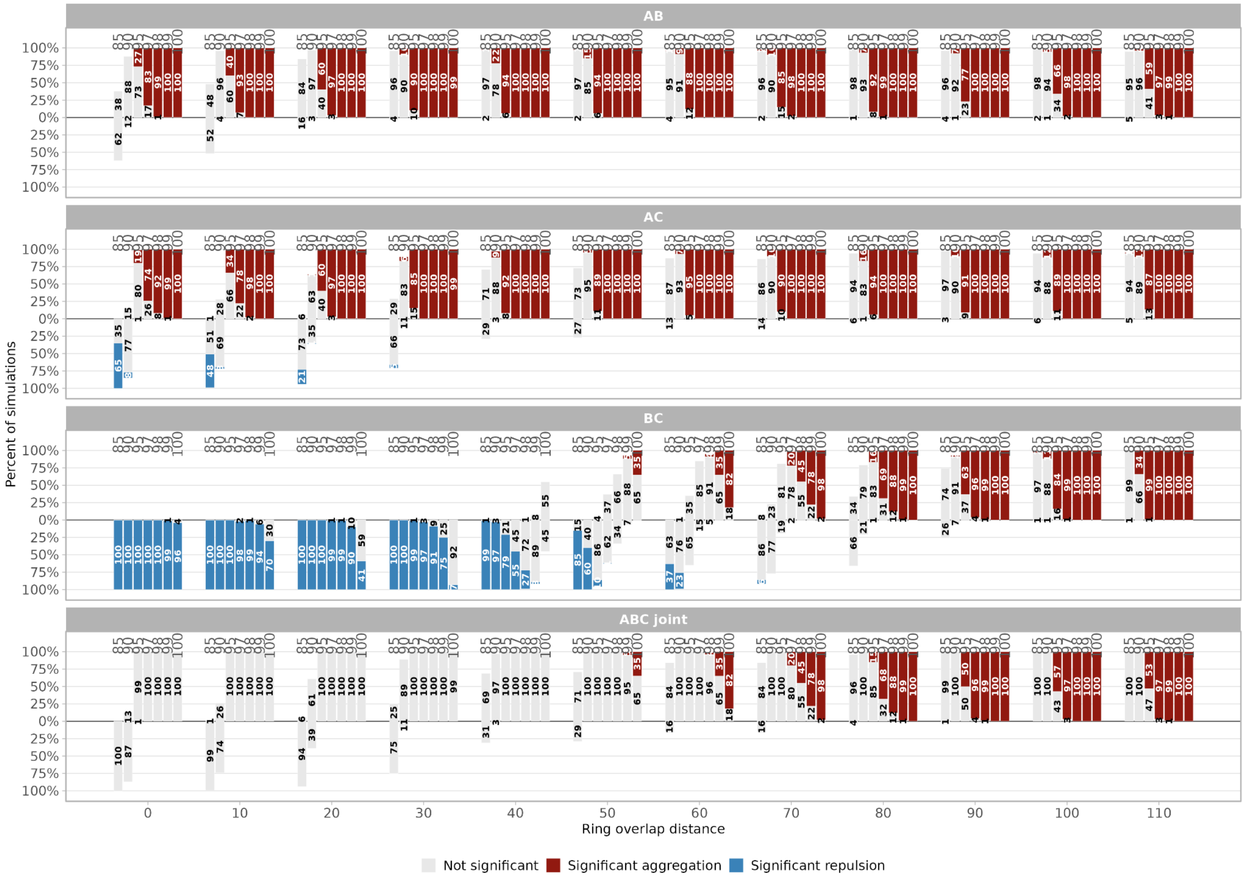


**Fig. S39. CRAWDAD (modified) tissue-level permutation results in Design 4.** Each bar shows the proportion of 100 replicates classified as significant aggregation (red), significant repulsion (blue), or not significant (gray). Seven bars per sub-panel correspond to BG = 85–100%. Sub-panels show each constituent pairwise interaction (AB, AC, BC) and the inferred triple interaction (ABC joint). Triple-cell-type aggregation was inferred as significant when all three constituent pairwise interactions were individually significant (conjunction strategy), regardless of direction. Significance determined by CRAWDAD's z-scores with Bonferroni correction. CRAWDAD's makeShuffledCells function was modified to perform shuffling at the full-tissue level without square shifting, enabling direct comparison with MANGO's tissue-level permutation framework. Design 4: concentric rings with a B-cell core (radius = 150 μm) surrounded by an A ring (thickness = 100 μm) and a C ring (thickness = 150 μm). Overlap distances 0–110 μm.
