## Supplementary II for "MANGO: Mapping Multi-cell-type Multi-scale Spatial Relationships in Spatially Resolved Omics"


### ***Survival Analysis Sensitivity***


Fig. S56. Survival analysis with Cauchy combination for p-value aggregation.
Fig. S57. Survival analysis with Simes aggregation for p-value aggregation.


### ***Supplementary Tables***


Table S1. Summary of alternative simulation designs for evaluating higher-order co-localization detection.
Table S2. Triple-cell-type combinations tested for association with recurrence-free survival.

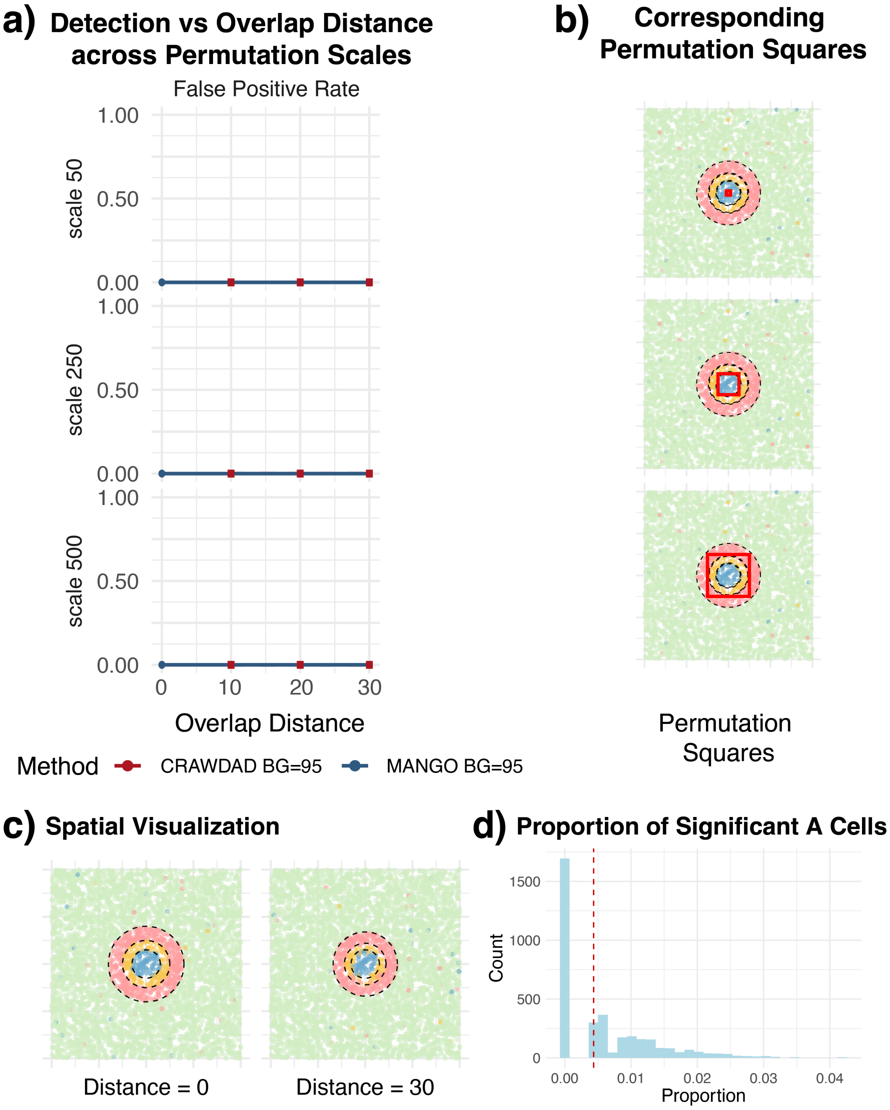



**Fig. S40. False positive rate at three smaller permutation scales (50, 250, 500 μm) in the concentric ring design (Design 4).** (a) False positive rate at overlap distances 0–30 μm (no triple co-localization) for MANGO and CRAWDAD at BG = 95%. (b) Permutation square visualizations at each scale. (c) Spatial visualizations of ring designs at overlap distances 0 and 30 μm. (d) Proportion of A cells exceeding SES > 2.39 (Bonferroni-corrected, $\alpha = 0.05/3$, two-sided, correcting for three interactions A–B–C, A–B, A–C tested per reference type). Both methods maintain near-zero false positive rates at these scales.

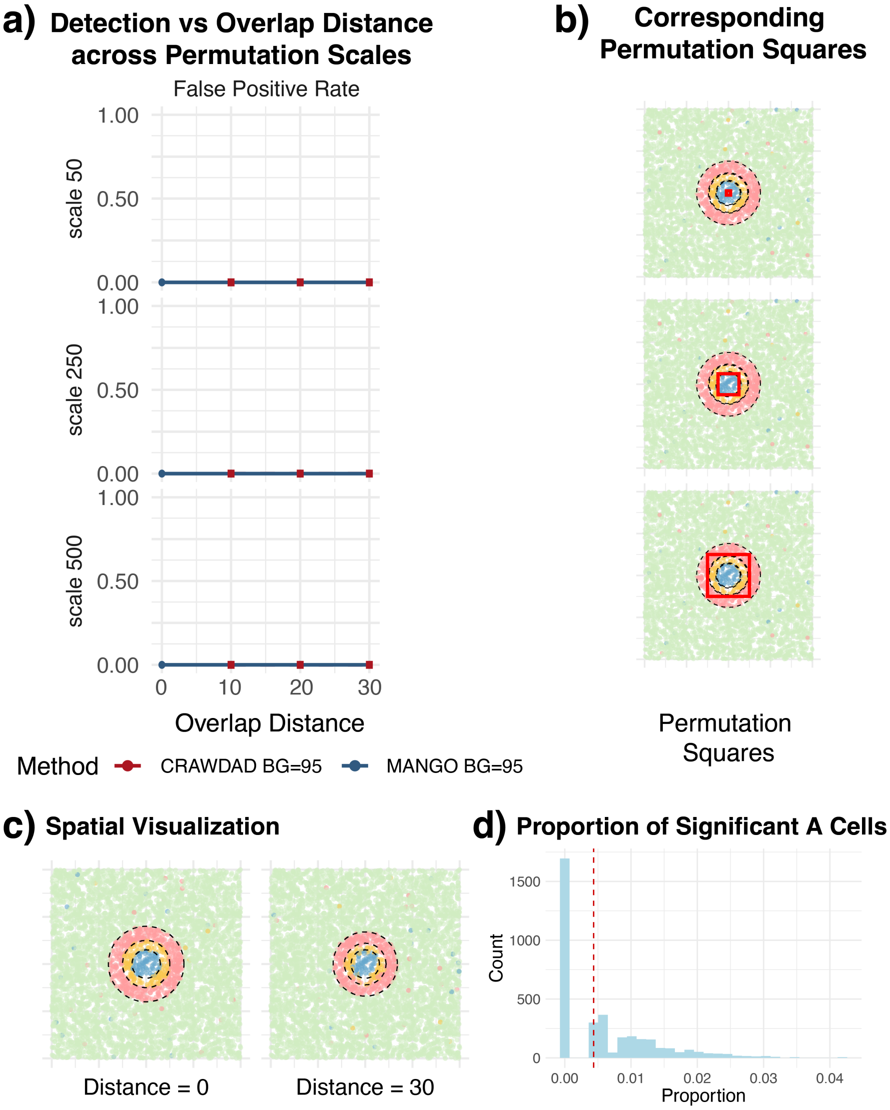



**Fig. S41. False positive rate at three larger permutation scales (1,000, 1,500, 1,750 μm) in the concentric ring design (Design 4).** Layout as in Fig. S7 but at larger permutation scales. (a) False positive rate at null overlap distances (0–30 μm). (b) Permutation square visualizations. (c) Spatial visualizations. (d) Proportion of A cells exceeding SES > 2.39 (Bonferroni-corrected, $\alpha = 0.05/3$, two-sided, correcting for three interactions A–B–C, A–B, A–C tested per reference type).

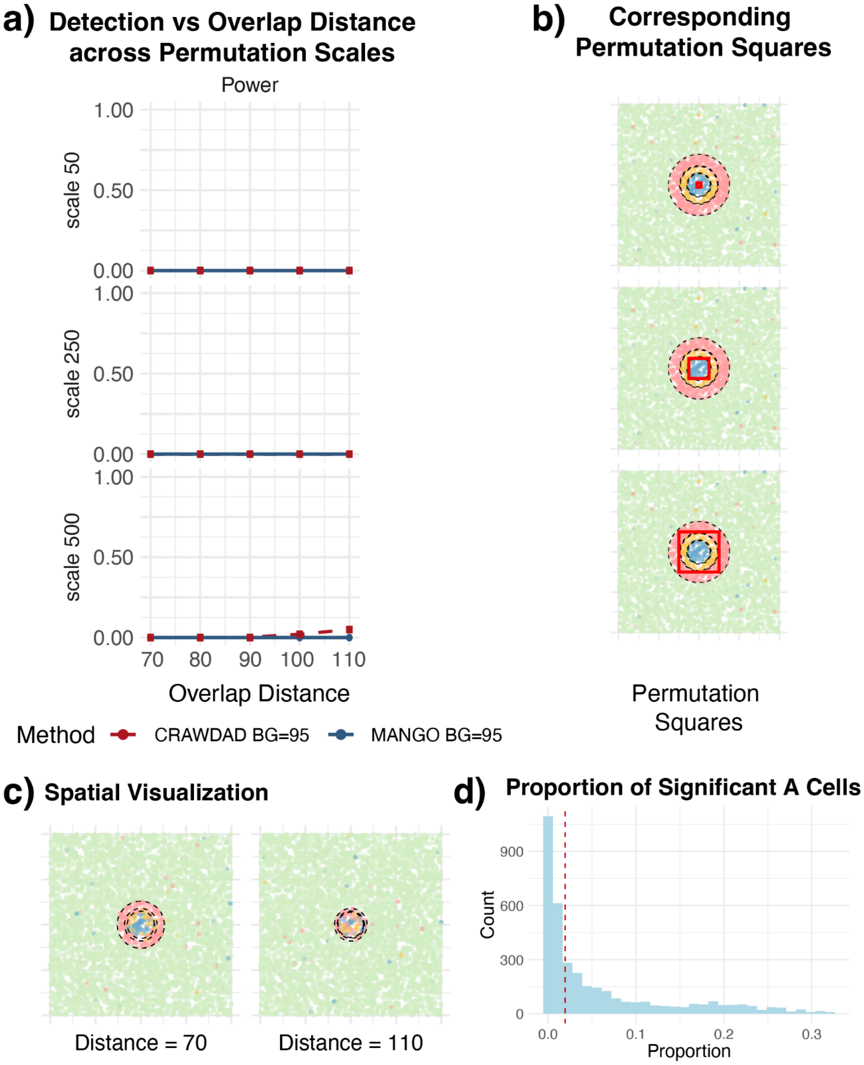


**Fig. S42. Power at three smaller permutation scales (50, 250, 500 μm) in the concentric ring design (Design 4).** (a) Power at overlap distances 70–110 μm (triple co-localization present) for MANGO and CRAWDAD at BG = 95%. Neither method achieves substantial power at these small scales. (b) Permutation square visualizations. (c) Spatial visualizations at overlap distances 70 and 110 μm. (d) Proportion of A cells exceeding SES > 2.39 (Bonferroni-corrected, $\alpha = 0.05/3$, two-sided, correcting for three interactions A–B–C, A–B, A–C tested per reference type).

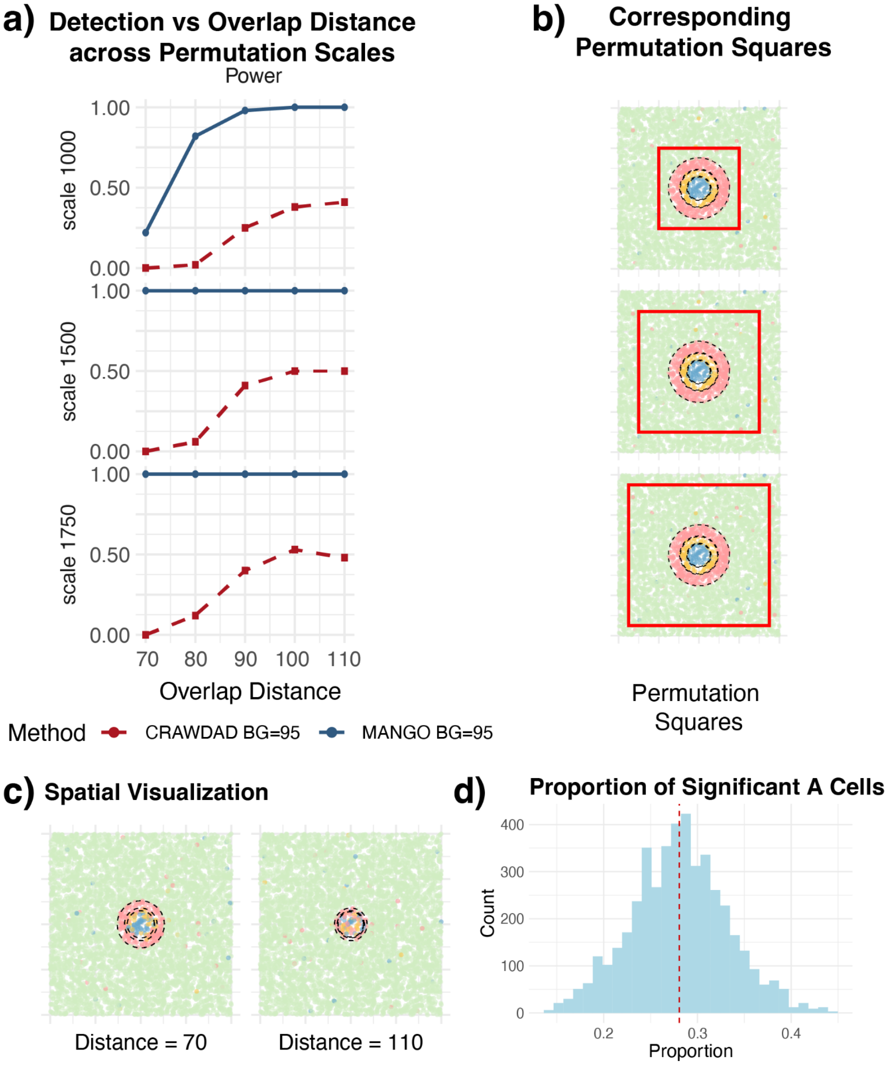



**Fig. S43. Power at three larger permutation scales (1,000, 1,500, 1,750 μm) in the concentric ring design (Design 4).** Layout as in Fig. S9 but at larger scales. MANGO achieves higher power than CRAWDAD, with the gap widening at larger permutation scales. (a) Power at overlap distances 70–110 μm. (b) Permutation square visualizations. (c) Spatial visualizations. (d) Proportion of A cells exceeding SES > 2.39 (Bonferroni-corrected, $\alpha = 0.05/3$, two-sided, correcting for three interactions A–B–C, A–B, A–C tested per reference type).

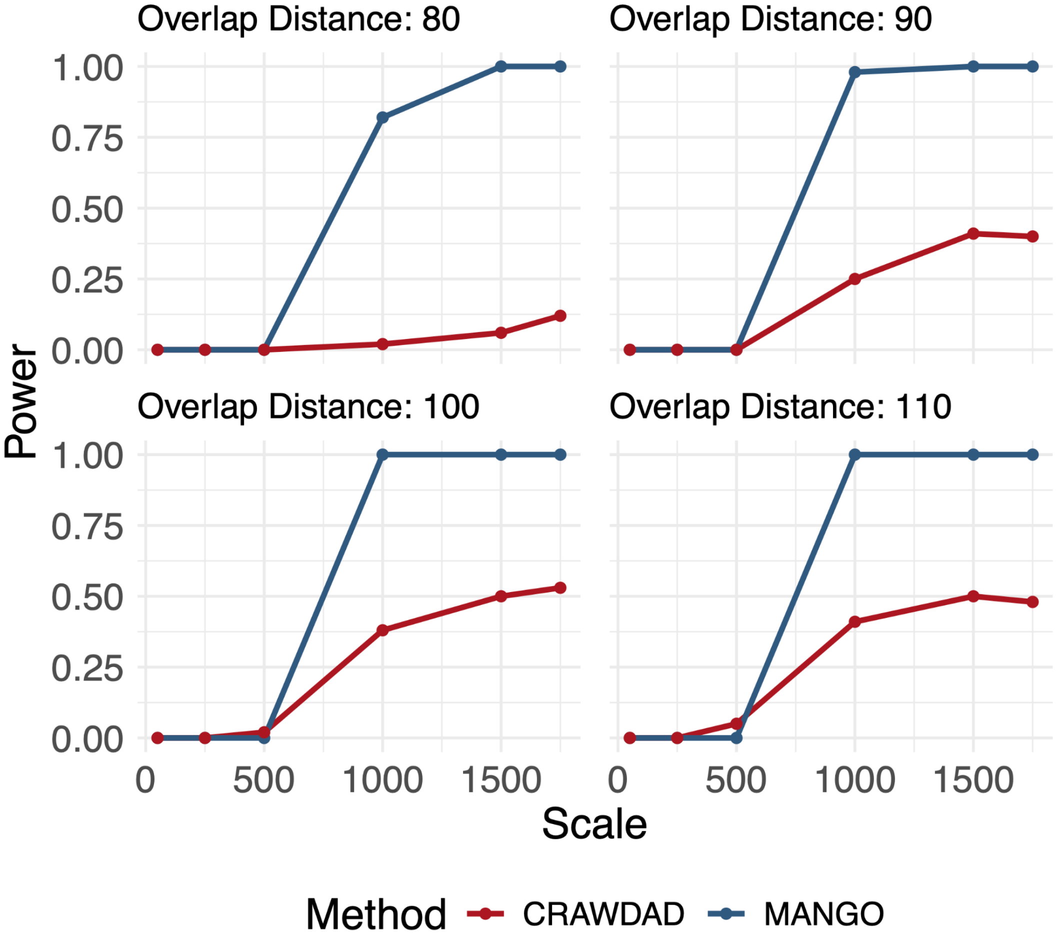


**Fig. S44. Detection power across permutation scales in the concentric ring design.** MANGO (blue) and CRAWDAD conjunction (red) compared across six permutation scales (50, 250, 500, 1,000, 1,500, 1,750 μm). Each panel corresponds to one overlap distance (80, 90, 100, 110 μm), all within the alternative regime where triple co-localization is present. MANGO reaches near-maximum power at permutation scales of 1,000 μm, whereas CRAWDAD requires scales of 1,500 μm or larger to approach comparable power. This is consistent with MANGO's joint permutation framework detecting the onset of co-localization at smaller spatial scales than the conjunction of independent pairwise tests. BG = 95%; k = 35; 100 replicates per setting.

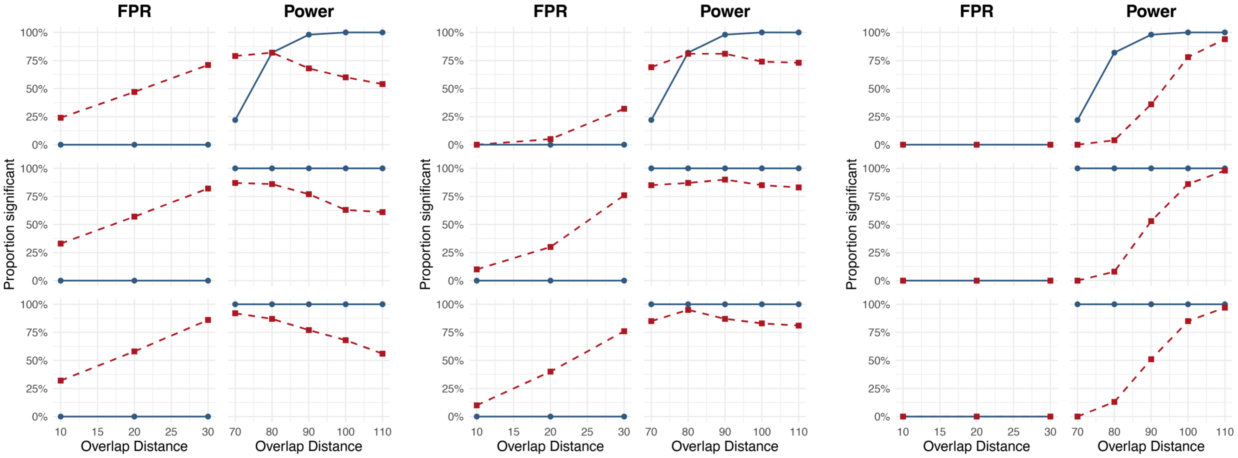


**Fig. S45. CRAWDAD pairwise detection compared with MANGO triple-cell-type detection in the concentric ring design.** Each column shows one constituent pairwise interaction: A–B (left), A–C (middle), B–C (right) in CRAWDAD. Red dashed lines: CRAWDAD pairwise detection rate (proportion of replicates with significant z-score). Blue solid lines: MANGO A–B–C triple detection rate. Rows correspond to permutation scales 1,000, 1,500, and 1,750 μm. x-axis: overlap distance (10–110 μm). The three constituent pairwise trends peak at different overlap distances, reflecting the distinct spatial extents at which each pair overlaps within the ring geometry and therefore do not provide a unified characterization of the scale at which all three cell types jointly co-localize. In contrast, MANGO's triple detection rate rises monotonically with overlap distance and captures the onset of co-localization in a single trend. BG = 95%; k = 35; 100 replicates per setting.

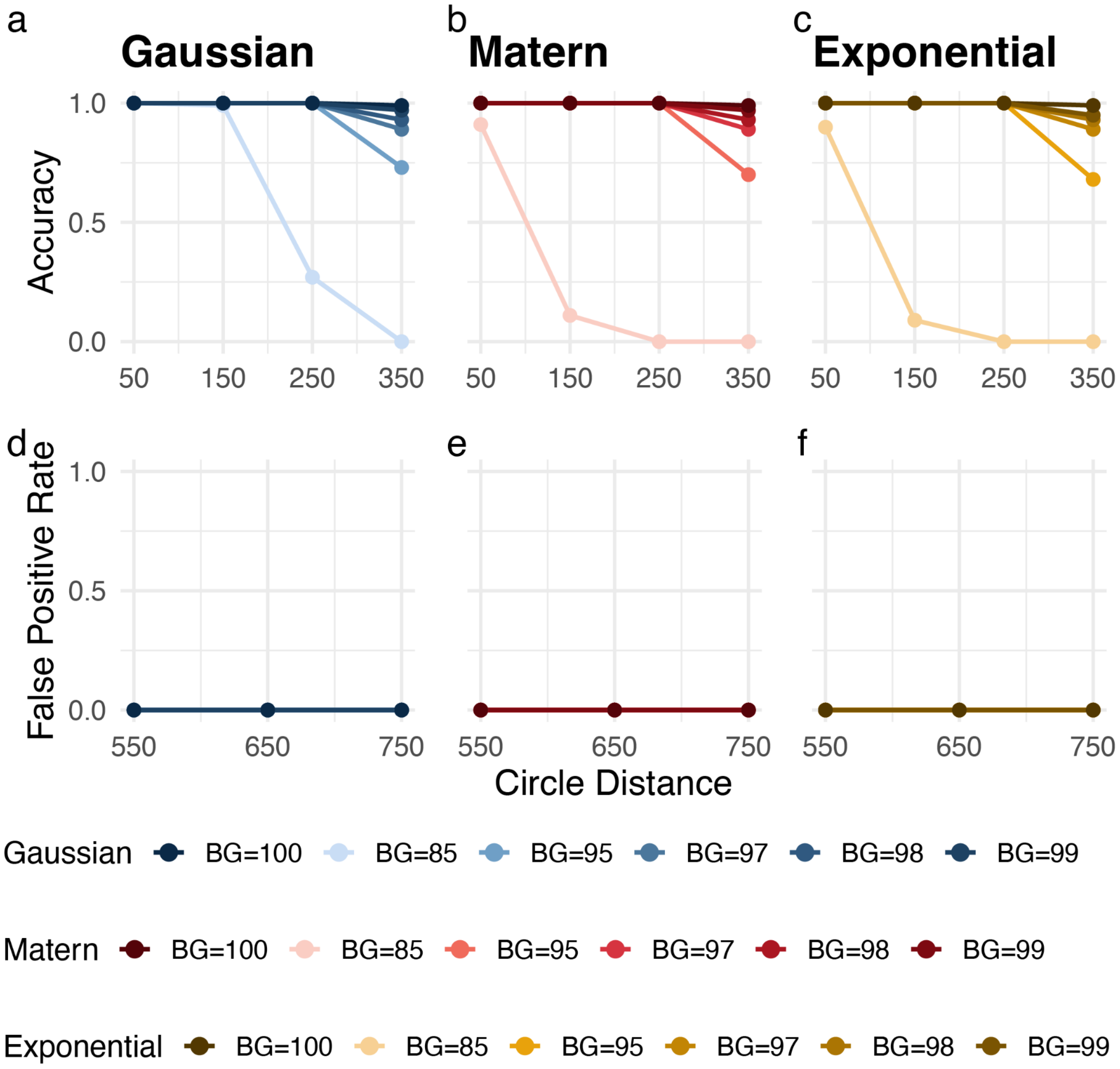



**Fig. S46. Sensitivity to distance-decay kernel choice in Design 3.** (a–c) Power across inter-centroid distances 50–350 μm (triple co-localization present) for Gaussian (a), Matérn (b, $\nu = 3/2$), and exponential (c, $\nu = 1/2$) kernels. (d–f) False positive rate across inter-centroid distances 550–750 μm (no triple co-localization) for the same three kernels. Each line represents one BG level (85–100%). All three kernels produce comparable power and false positive rates. The Gaussian kernel yields slightly more stable performance at low BG levels, motivating its use as the default. Design 3: three circles, each containing a 50:50 mixture of two cell types (A–B, B–C, A–C). 5,000 cells per tissue section; 100 replicates per setting; $k = 35$.

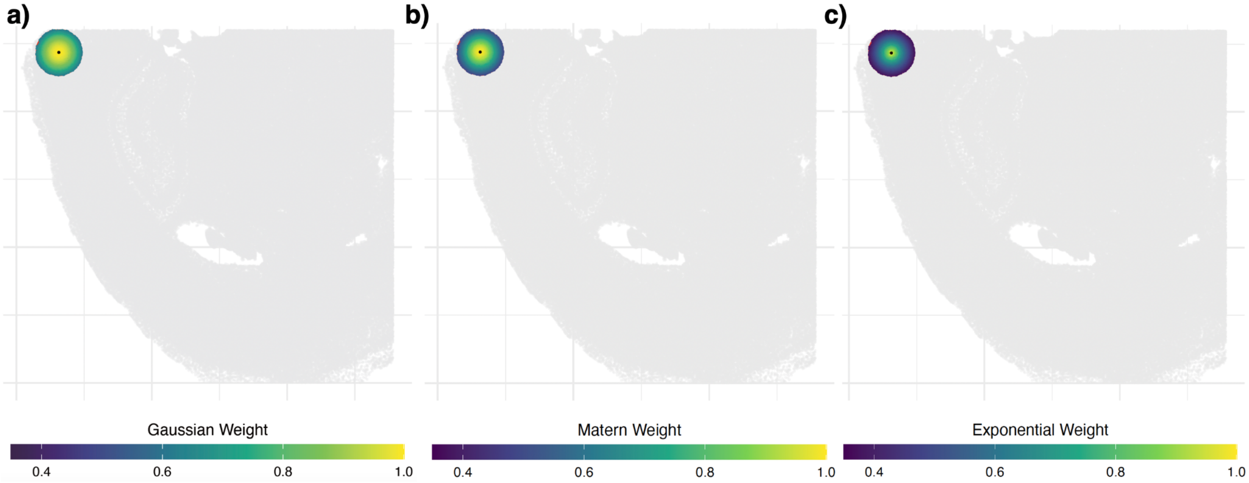


**Fig. S47. Spatial visualizations of three distance-decay kernels applied to the Deep-STARmap dataset.**
(a) Gaussian kernel. (b) Matérn kernel ($\nu = 3/2$). (c) Exponential kernel ($\nu = 1/2$). All weights plotted on the same color scale. Neighborhood constructed with $k = 3,000$ using telencephalon inhibitory neuron No. 7818 as the centroid. The Gaussian kernel produces the smoothest spatial decay; the exponential kernel assigns higher relative weight to distant neighbors.

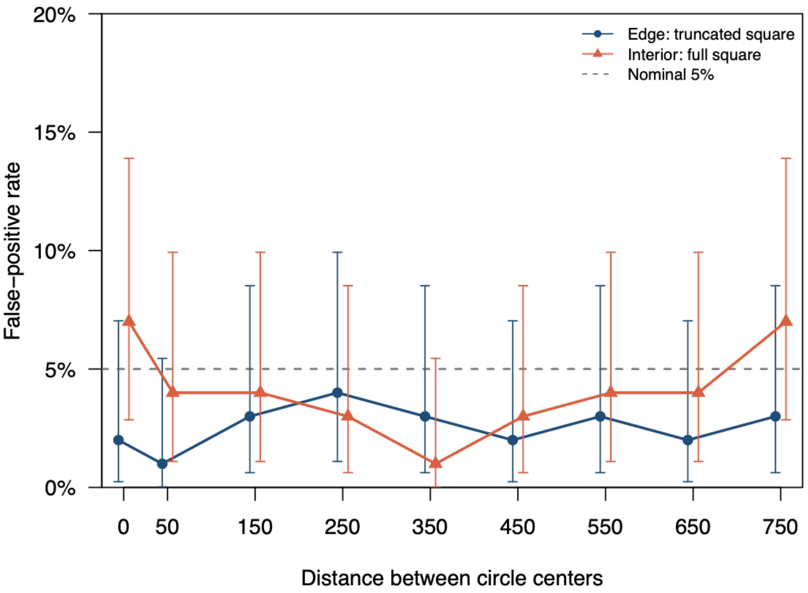


**Fig. S48. Cell-level type I error for edge versus interior reference cells.** Two-sided cell-level false positive rate across inter-centroid distances (0–750 μm) for reference cells near the tissue edge (truncated permutation square; blue) versus reference cells in the tissue interior (full permutation square; orange). Dashed line: nominal 5% threshold. Error bars: 95% Clopper–Pearson binomial intervals from 100 independent tissue sections per distance. Edge cells produced 23 out of 900 false positives (2.56%); interior cells produced 37 out of 900 (4.11%). These pooled rates were below 5%, confirming that truncating the permutation region at tissue boundaries does not inflate the cell-level type I error rate. BG = 95%; k = 35.

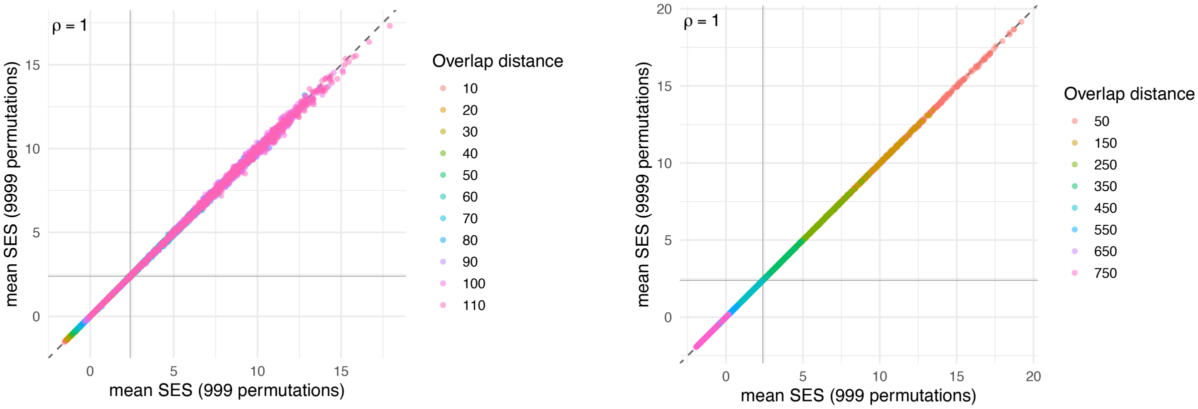


**Fig. S49. Robustness of MANGO detection to permutation count.** Concordance of mean mLCLQ SES-scores between 999 and 9,999 permutations for the (a) circle design (inter-centroid distances 50–750 μm) and (b) ring design (overlap distances 10–110 μm). Each point represents one simulation replicate × permutation scale × distance combination; color denotes distance. Dashed diagonal: identity line. Gray horizontal and vertical lines: Bonferroni-corrected significance threshold (SES = 2.39, $\alpha = 0.05/3$, two-sided). Spearman $\rho > 0.999$ for both designs, confirming that increasing the permutation count from 999 to 9,999 does not substantively change the results. BG = 95%; $k = 35$.

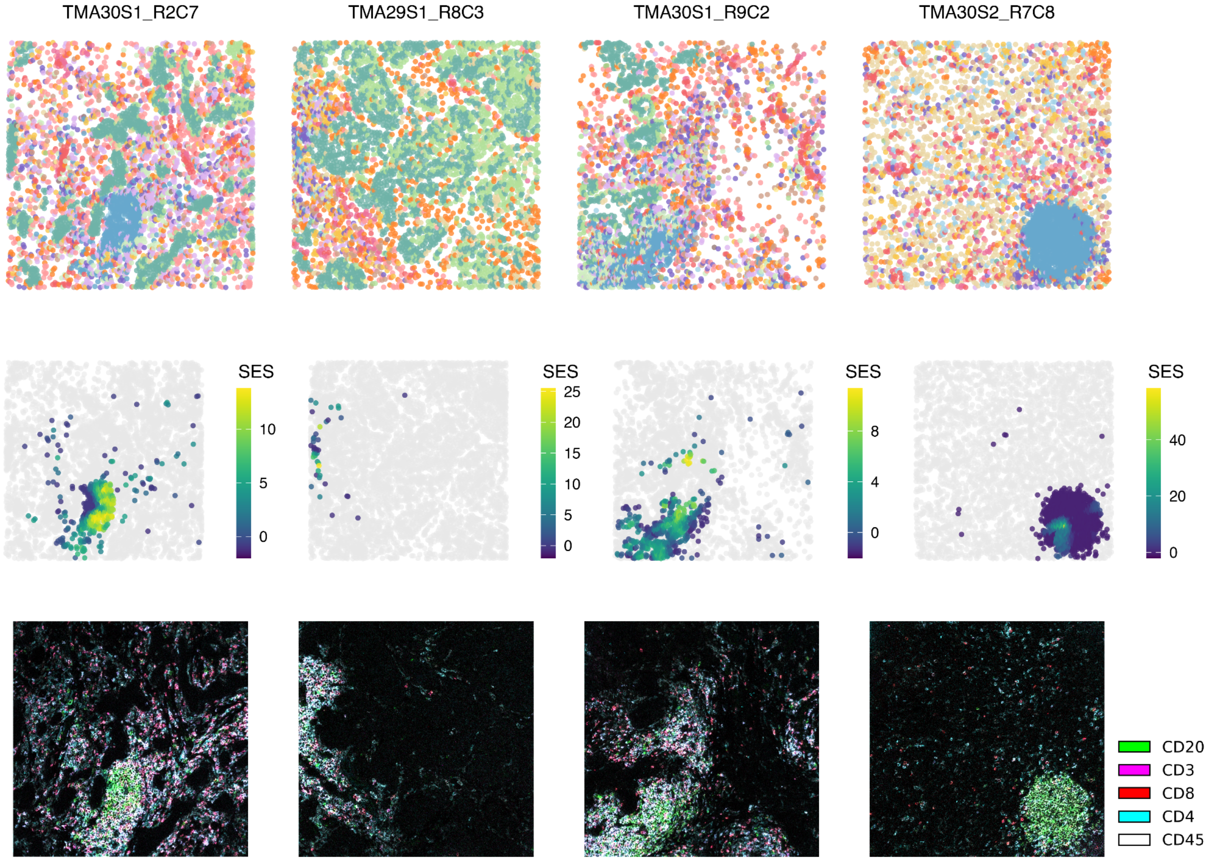


**Fig. S50. Four example tissue sections with TLS-like lymphocyte neighborhoods in the TNBC cohort.** Top row: cell-type spatial distributions in four tissue regions (TMA30S1_R2C7, TMA29S1_R8C3, TMA30S1_R9C2, TMA30S2_R7C8). Middle row: MANGO cell-level SES heatmaps for B–CD4+T–CD8+T co-localization, showing that aggregation intensity varies across space. Bottom row: multiplexed protein images (green: CD20; magenta: CD3; red: CD8; cyan: CD4; white: CD45). MANGO-positive neighborhoods align with lymphocyte-dense regions visible in the protein overlay. Normalization coefficients applied per marker; intensity scaled to 0–1; 1st and 99.8th percentile outliers excluded; gamma correction of 0.8 applied.

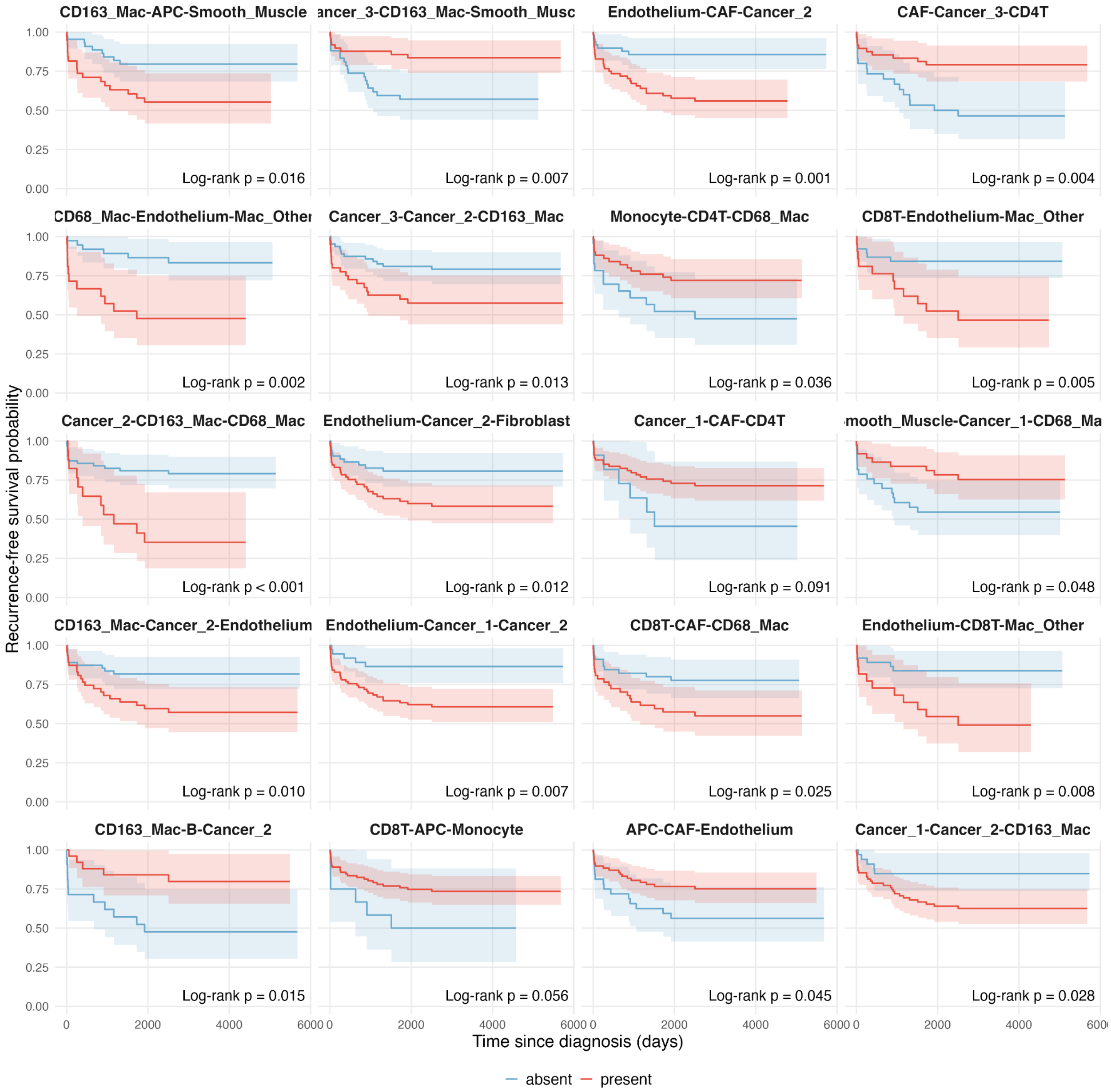


**Fig. S51. Kaplan-Meier survival curves for MANGO-identified triple-cell-type aggregations in the TNBC cohort.** Recurrence-free survival curves for 20 biologically motivated triple-cell-type combinations (Supplementary Table S1). Patients stratified by presence (red) versus absence (blue) of significant higher-order co-localization in any tissue region. Log-rank p-values labeled per panel. Shaded regions: 95% confidence intervals. Tissue-level significance determined by whole-tissue permutation p-value in the reference-including mode; for patients with two tissue regions, the minimum p-value across regions was used.

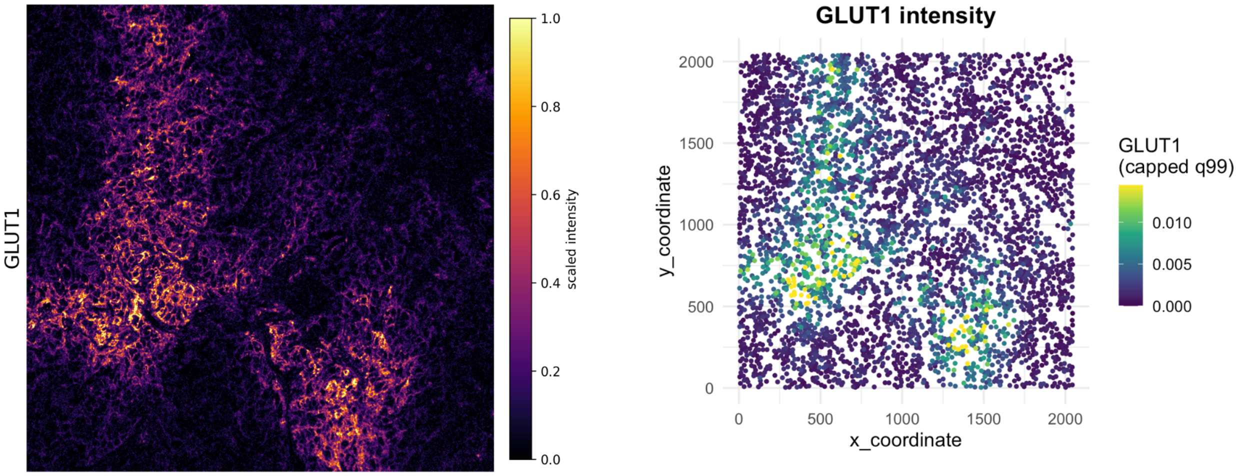


**Fig. S52. GLUT1 protein expression in tissue region TMA30S1_R7C1.** Left: GLUT1 immunofluorescence image. Right: spatial distribution of per-cell GLUT1 intensity (capped at 99th percentile). GLUT1 is highly expressed in regions where cancer-associated fibroblasts co-occur with Cancer_1 cells, consistent with a glycolytic CAF phenotype. This spatial pattern corresponds to MANGO-positive CAF–Cancer_1 neighborhoods identified in Fig. 4f–g.

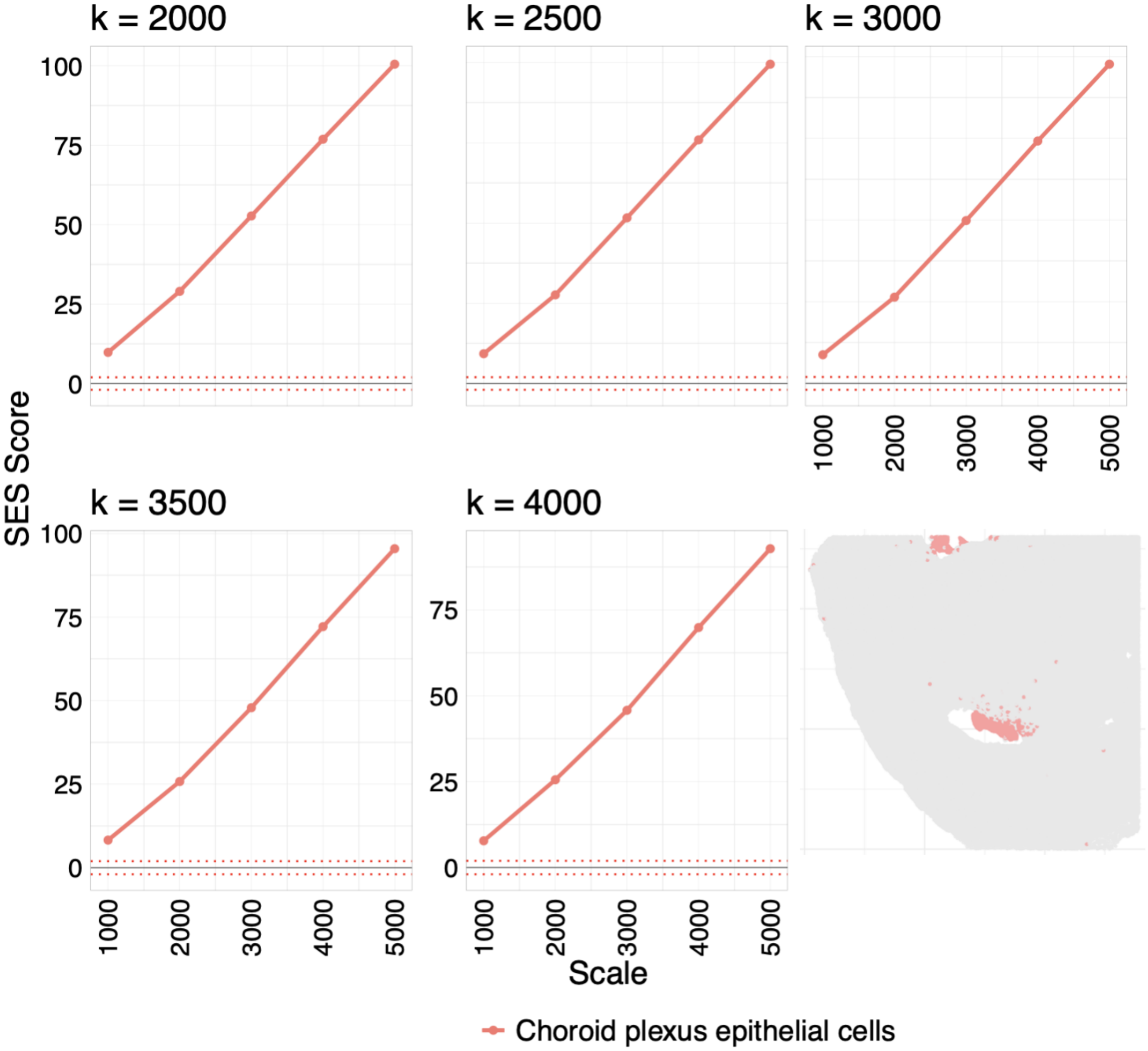



**Fig. S53. Choroid plexus epithelial cell self-aggregation in the Deep-STARmap mouse brain dataset.** SES trends across permutation scales (1,000–5,000 μm) at five neighborhood sizes (k = 2,000, 2,500, 3,000, 3,500, 4,000). Self-aggregation is consistently detected across all scales and k values, with SES increasing monotonically. Spatial distribution of SES scores (k = 3,000) shows MANGO-positive cells concentrated in the ventricular system region, consistent with the known anatomical localization of choroid plexus epithelium. Tissue-level significance was assessed using the permutation test with a log-transformed test statistic (Eq. 6) and Bonferroni correction at $\alpha = 0.05$; $P = 99$ permutations per scale.

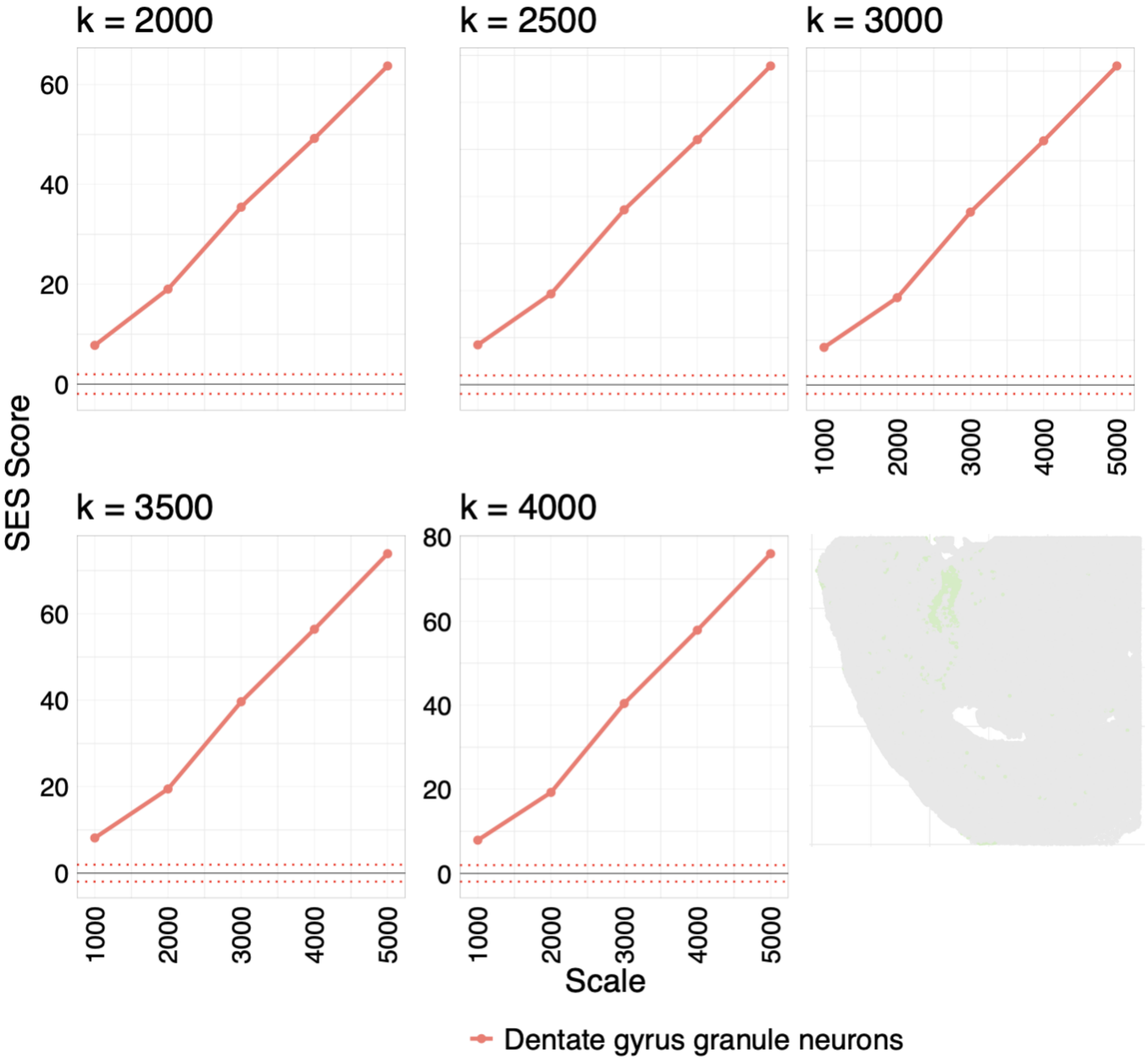



**Fig. S54. Dentate gyrus granule neuron self-aggregation in the Deep-STARmap mouse brain dataset.**
Layout as in Fig. S53. SES trends across permutation scales at five neighborhood sizes. Self-aggregation is consistently detected across all scales and k values. Spatial distribution of SES scores (k = 3,000) shows MANGO-positive cells concentrated in the granule cell layer of the dentate gyrus, consistent with known hippocampal neuroanatomy.

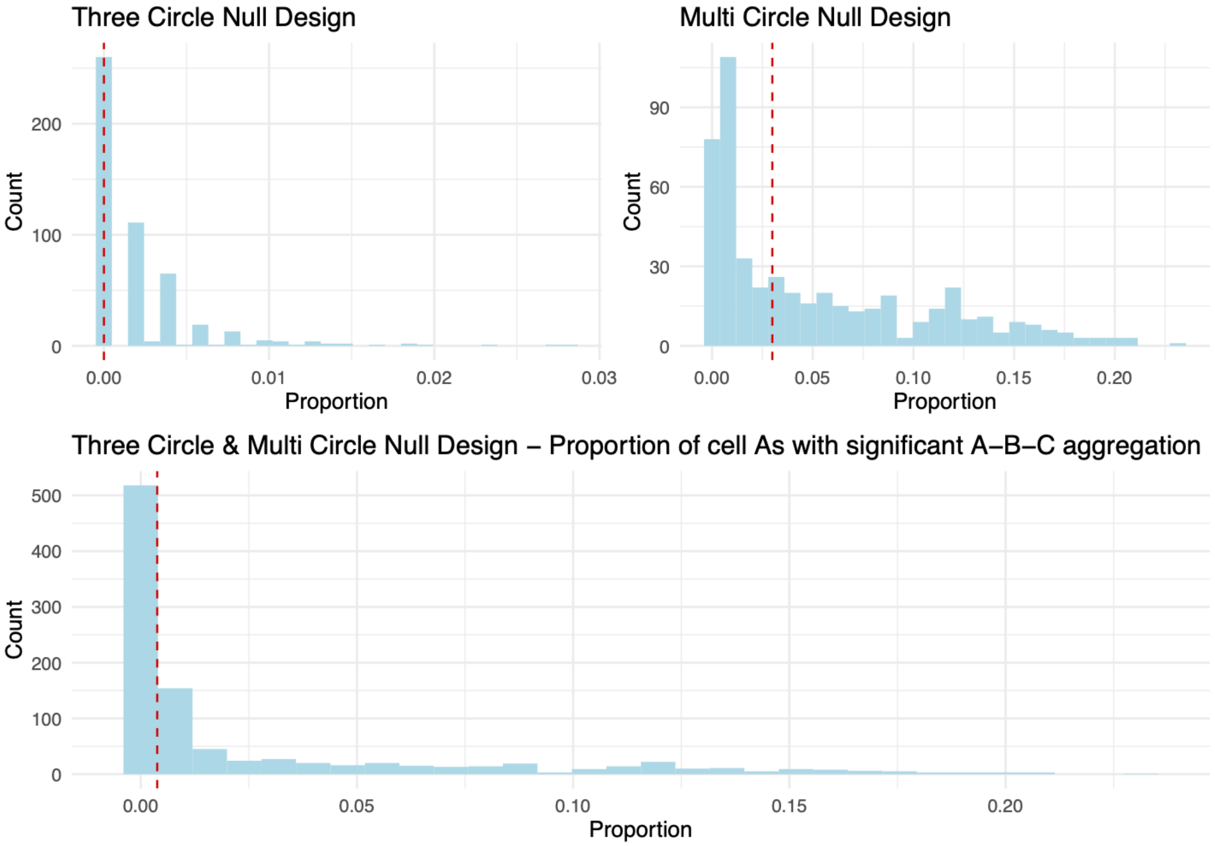


**Fig. S55. Empirical cell-level false positive rate under null conditions.** Proportion of reference A cells exceeding SES > 2.39 at permutation scale 2,000 μm across all null simulation replicates. Top left: three-circle null design. Top right: multi-circle null design. Bottom: combined across both null designs. Red dashed line: 5% nominal threshold. The majority of replicates have cell-level false positive proportions well below 5%, supporting the use of SES > 2.39 as a conservative descriptive cutoff for partitioning reference cells in real data analyses. BG = 95%; k = 35; 100 replicates per setting.

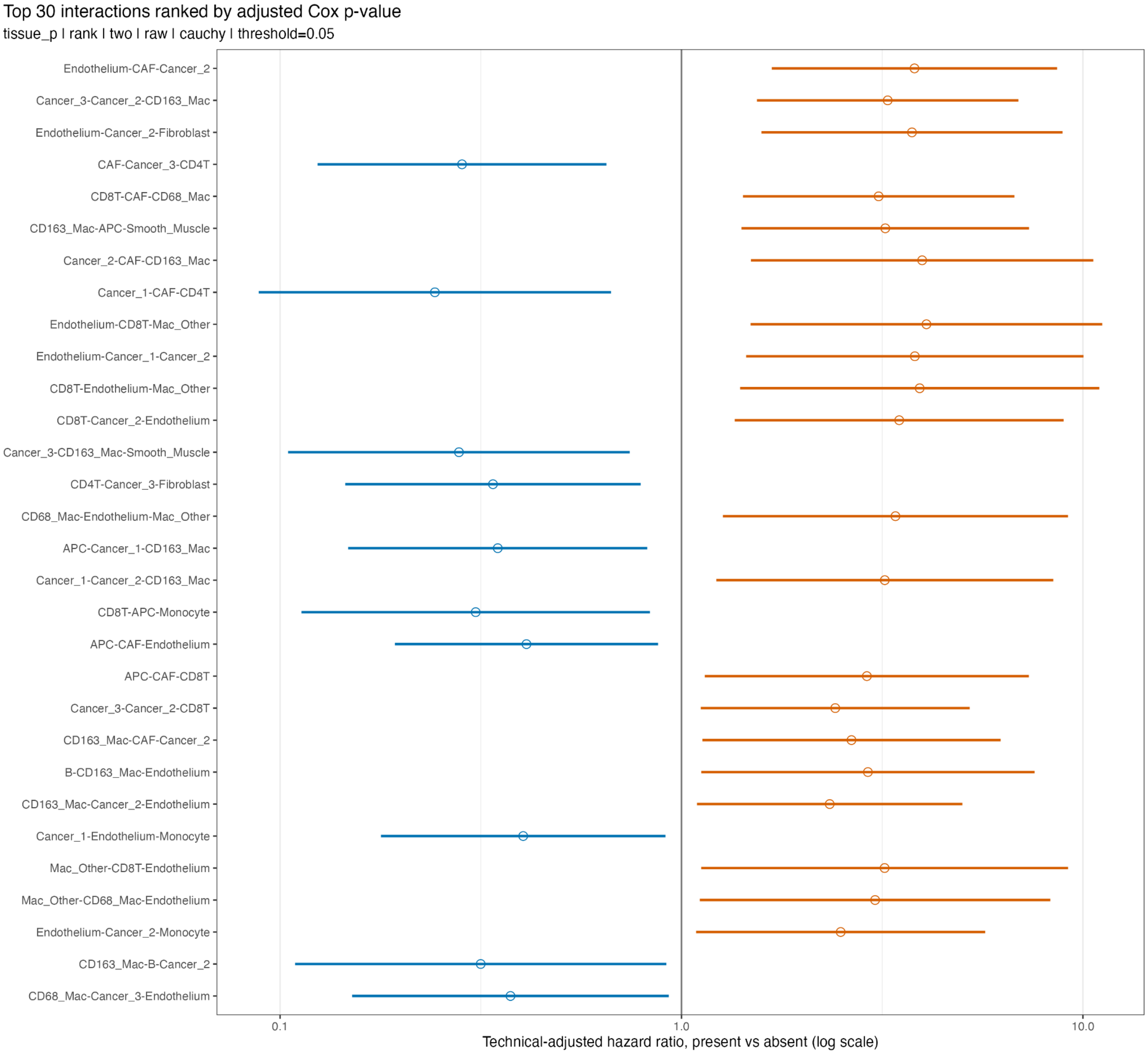


**Fig. S56. Survival analysis with Cauchy combination for p-value aggregation across tissue regions.** Forest plot of technical-adjusted hazard ratios (log scale, x-axis) for the top 30 triple-cell-type interactions ranked by adjusted Cox p-value. For patients with two tissue regions, p-values were aggregated using the Cauchy combination method. Interactions to the right of the unity line are associated with higher recurrence hazard; those to the left with lower hazard. Horizontal bars: 95% confidence intervals. Orange points: significant after Benjamini-Hochberg correction at $\alpha = 0.05$. Cox models adjusted for number of tissue regions and total reference cell count.

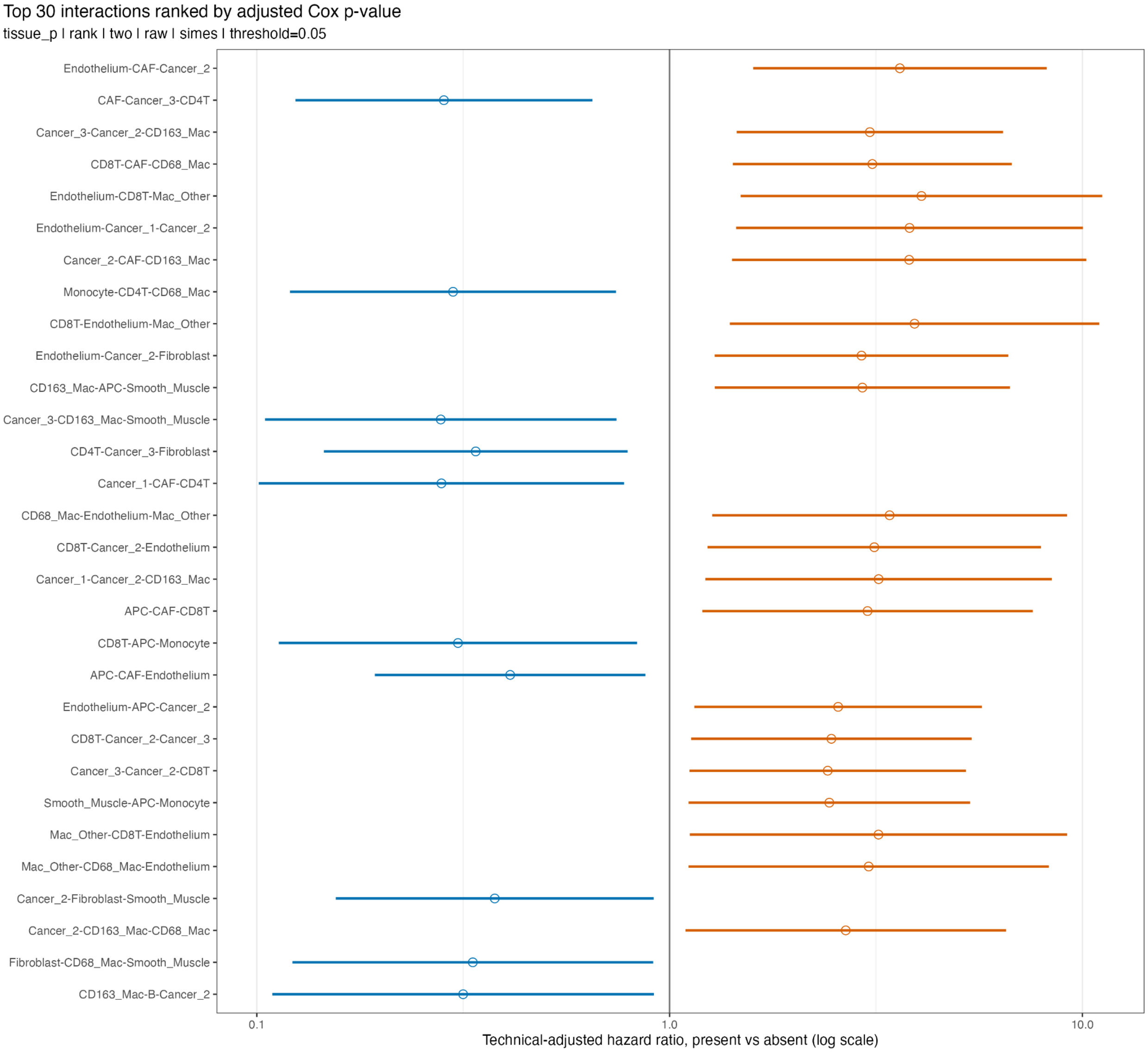


**Fig. S57. Survival analysis with Simes aggregation for p-value aggregation across tissue regions.** Layout as in Fig. S55 but with p-values aggregated using Simes' method instead of the Cauchy combination. The ranking of interactions and direction of hazard ratios are broadly concordant with Fig. S55, confirming that the survival associations are robust to the choice of multi-region p-value aggregation strategy.

**Table S1.** Summary of alternative simulation designs for evaluating higher-order co-localization detection.

Table S1.1. Main Figure 2.

| Design name | Architecture | Cell-type composition | Overlap parameter |
| --- | --- | --- | --- |
| Design 1 | Two circles (r = 350 μm) | Circle 1: A–B mixture; Circle 2: C only | Inter-centroid distance (50–750 μm) |
| Design 2 | Two circles (r = 350 μm) | Circle 1: A–B mixture; Circle 2: B–C mixture | Inter-centroid distance (50–750 μm) |
| Design 3 | Three circles (r = 350 μm) | Circle 1: A–B; Circle 2: B–C; Circle 3: A–C (each 50:50) | Inter-centroid distance (50–750 μm) |
| Design 4 | Concentric rings | B core (r = 150 μm), A ring (100 μm), C ring (150 μm) | Ring overlap distance (10–110 μm) |

Table S1.2. Full Panel (Supplementary Figures).

| Design name | Architecture | Cell-type composition | Overlap parameter |
| --- | --- | --- | --- |
| Design 1 | Two circles (r = 350 μm) | Circle 1: A–B mixture; Circle 2: C only | Inter-centroid distance (50–850 μm) |
| Design 2 | Two circles (r = 350 μm) | Circle 1: A–B mixture; Circle 2: B–C mixture | Inter-centroid distance (50–850 μm) |
| Design 3 | Three circles (r = 350 μm) | Circle 1: A–B; Circle 2: B–C; Circle 3: A–C (each 50:50) | Inter-centroid distance (50–850 μm) |
| Design 4 | Concentric rings | B core (r = 150 μm), A ring (100 μm), C ring (150 μm) | Ring overlap distance (0–110 μm) |

**Table S2.** Triple-Cell-Type Aggregations Associated with Relapse-Free Survival Rate.

| Reference | Qeury_1 | Query_2 |
| --- | --- | --- |
| CD163_Mac | APC | Smooth_Muscle |
| Cancer_3 | CD163_Mac | Smooth_Muscle |
| Endothelium | CAF | Cancer_2 |
| CAF | Cancer_3 | CD4T |
| CD68_Mac | Endothelium | Mac_Other |
| Cancer_3 | Cancer_2 | CD163_Mac |
| Monocyte | CD4T | CD68_Mac |
| CD8T | Endothelium | Mac_Other |
| Cancer_2 | CD163_Mac | CD68_Mac |
| Endothelium | Cancer_2 | Fibroblast |
| Cancer_1 | CAF | CD4T |
| Smooth_Muscle | Cancer_1 | CD68_Mac |
| CD163_Mac | Cancer_2 | Endothelium |
| Endothelium | Cancer_1 | Cancer_2 |
| CD8T | CAF | CD68_Mac |
| Endothelium | CD8T | Mac_Other |
| CD163_Mac | B | Cancer_2 |
| CD8T | APC | Monocyte |
| APC | CAF | Endothelium |
| Cancer_1 | Cancer_2 | CD163_Mac |
